# Predicting T Cell Function Beyond the Transcriptome

**DOI:** 10.64898/2026.12.02.770971

**Authors:** Yuncong Mao, Emma Dann, Jiaru Zou, Harrison Zhang, Sean Wu, Bum Seok Lee, Austin Hartman, Yejin Choi, Alexander Marson, Theo Roth, James Zou

**Author notes:** These authors contributed equally to this work (Yuncong Mao, Emma Dann).

## Abstract

Engineering cells for therapeutic applications requires predicting how genetic perturbations alter cellular function, such as cell proliferation, persistence and protein secretion. However, existing predictive cell models primarily focus on transcriptional responses, leaving functional outcomes largely unexplored. Here, we show how knowledge accumulated across perturbation screens can inform functional predictions in new experimental contexts. We developed AI agents to construct TFuncDB, a comprehensive atlas of 1,237,673 gene-level measurements spanning 181 assays curated from 38 publications. Building on this rich resource, we introduce FuncMap, a context-aware transformer that extends tabular foundation models to predict functional effects of genetic perturbations across experimental settings. FuncMap outperforms existing methods on unseen screens and independent studies, demonstrating its ability to generalize across biological contexts. Moreover, in held-out evaluations of genome-wide *in vivo* T cell screens, FuncMap ranked 57% of confirmed enriched hits in the top 10% of genome-wide predictions and 38% in the top 1%. Together, TFuncDB and FuncMap establish a framework for translating accumulated functional perturbation data into predictions of cellular phenotypes.

## 1 Introduction

The development of predictive models of cellular perturbations has attracted growing interest, with the goal of creating “virtual cells” that enable biological discovery and cellular engineering *in silico*. Recent models, including STATE, X-Cell, CellFlow and Squidiff, have primarily focused on predicting transcriptional responses to perturbations across diverse cellular contexts [1–4]. Although transcriptomic predictions provide insights into the molecular consequences of genetic interventions, many applications of cellular engineering ultimately depend on functional outcomes. Gene expression alone does not necessarily reflect cellular function, which is also shaped by post-transcriptional regulation and protein activity [5–8]. A complementary goal of predictive cell modeling is therefore to directly predict how genetic perturbations alter cellular function.

T cell engineering represents a particularly important application of functional phenotype prediction. The therapeutic potential of engineered T cells depends on multiple functional properties, including proliferation, persistence, cytokine production, tumor infiltration and cytotoxicity. Genetic perturbation screens have systematically identified regulators of these functions [9–13], revealing targets for improving adoptive immunotherapy [14–18], with CRISPR-engineered T cells entering clinical testing [19]. However, identifying genetic interventions that improve T cell function in new biological contexts remains experimentally challenging, particularly in primary cells and *in vivo* systems. The growing body of functional perturbation screens presents an opportunity to leverage knowledge accumulated across previous experiments to predict the consequences of genetic interventions in new experimental settings.

Realizing this opportunity requires integrating functional perturbation measurements across heterogeneous studies while preserving the experimental contexts in which they were generated. The same genetic perturbation can produce distinct functional outcomes depending on T cell identity, stimulation conditions, physiological environment and assay readout. Existing resources have begun to organize CRISPR screening results and single-cell perturbation data [20–23], but provide limited coverage of the functional and contextual information relevant to T cells. To address this gap, we developed a multi-agent AI system that reconstructs experimental designs from manuscripts and supplementary data and harmonizes perturbation measurements using a unified metadata schema. The resulting T cell Function Database (TFuncDB) comprises 1,237,673 gene-level effects from 181 assay instances across 38 publications, spanning five perturbation modalities and eight phenotype axes.

Using TFuncDB, we developed FuncMap, a context-aware tabular transformer that learns transferable relationships between genetic perturbations and cellular function across experimental settings. We evaluated its ability to predict perturbation effects and identify functional hits in unmeasured genes, previously unseen screens and independent studies testing a new phenotype. We further investigated whether knowledge accumulated across functional screens could expand the discovery potential of experimentally constrained *in vivo* studies. In a held-out genome-wide *in vivo* T cell study, FuncMap used measurements from 200 genes per assay to prioritize unmeasured perturbations genome-wide, recovering 57% of confirmed enriched hits within the top 10% of predictions and approximately 38% within the top 1%. Together, these results establish a framework for leveraging accumulated functional perturbation data to guide biological discovery and cellular engineering in new experimental contexts.

## 2 Results

### 2.1 TFuncDB, the most comprehensively annotated atlas of functional T cell perturbation screens

To systematically integrate functional T cell perturbation studies, we developed the TFuncDB, a standardized atlas of published genetic screens that includes both quantitative perturbation effects and the experimental context required to interpret them (Fig. 1a). Unlike existing screening repositories that primarily organize genes, hit lists, and broad phenotype annotations, our framework represents each perturbation measurement through seven interconnected metadata blocks: target, cellular system, intervention, assay, phenotype, effect, and screen (Supplementary Table 1).

**Fig. 1.**
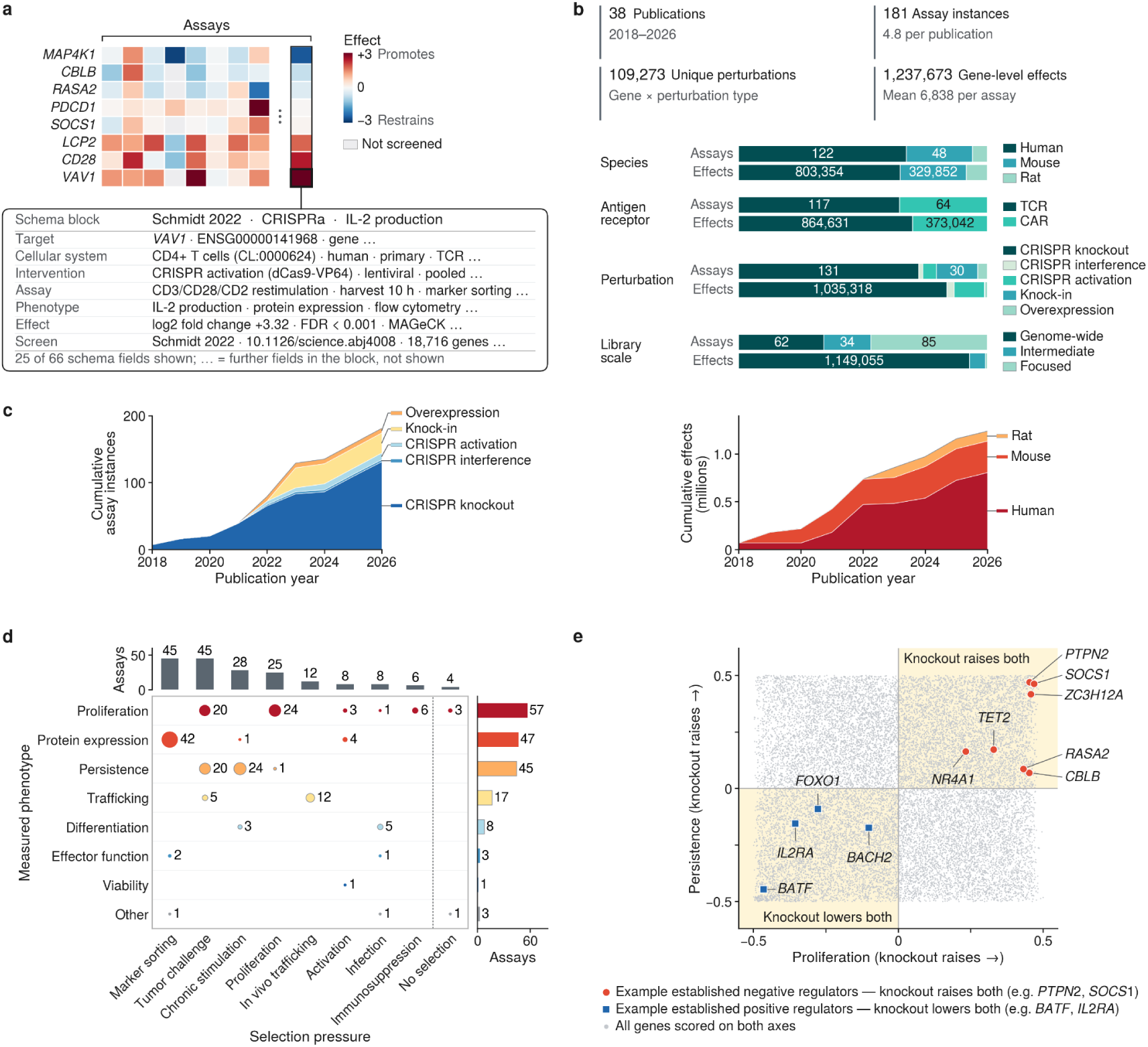
TFuncDB: a standardized atlas of functional T cell perturbation assays. **(a)** Structure of the TFuncDB. Red and blue indicate that a gene promotes or restrains the measured phenotype, respectively. (b) Corpus composition by species, antigen receptor, perturbation modality and library scale. TCR, T cell receptor; CAR, chimeric antigen receptor. (c) Cumulative growth of assay instances and gene-level effects from 2018 to 2026. (d) Distribution of measured phenotypes and experimental selection pressures. Bubble size and labels indicate the number of screens. (e) Standardized knockout effects on proliferation and persistence, shown in knockout orientation. Positive values indicate knockout increased the phenotype. *PTPN2* and *SOCS1* are established negative regulators; *BATF* and *IL2RA* are established positive regulators.

The *target* block identifies the perturbed gene by its symbol and stable Ensembl identifier, enabling consistent gene mapping across studies. The *cellular system* block describes the species, cell type, tissue of origin, donor characteristics and engineered antigen receptor, where applicable. The *intervention* block records the perturbation modality, delivery system, library design and expected molecular consequence. The *assay* block captures the experimental conditions, including stimulation, timing, culture environment and selection pressure, distinguishing contexts such as acute activation, repeated stimulation, tumor co-culture and *in vivo* tumor challenge. The *phenotype* block specifies the measured biological outcome, measurement technique and biological orientation of the reported contrast. The *effect* block preserves the reported effect size, statistical significance, reference-control definition and statistical analysis method. The *screen* block records publication identifiers, source data files, genome annotations and screening scale to ensure provenance and reproducibility. During harmonization, the reported contrast orientation is combined with the perturbation modality to derive a standardized signed effect, where positive values indicate that the gene promotes the measured phenotype and negative values indicate that it suppresses the phenotype.

We created AI curation agents (explained in the next section in detail) to apply this framework to studies published between 2018 and 2026. The agents systematically curated 38 publications comprising 181 assay instances, 109,273 unique gene-by-perturbation-type combinations and 1,237,673 gene-level effects (mean, 6,838 per assay; Fig. 1b,c). The corpus spans human (122 assays), mouse (48) and rat (11) studies, and includes both T cell receptor (117) and chimeric antigen receptor (64) T cell assays. CRISPR knockout is the largest perturbation modality (131 assays; 1,035,318 effects), alongside knock-in, CRISPR interference, CRISPR activation and overexpression. Focused libraries are most common by assay count, whereas genome-wide libraries contribute most effects.

The corpus captures diverse T cell phenotypes and experimental pressures (Fig. 1d). The most common phenotypes were proliferation, protein expression and persistence, while common selection pressures included marker sorting, tumor challenge, chronic stimulation and proliferation-based selection. Retaining these contexts distinguishes biologically different readouts, such as acute proliferation and persistence under repeated antigen exposure, and supports comparisons across functional settings relevant to T cell biology and immunotherapy.

We compared the TFuncDB with three existing perturbation screening resources: BioGRID ORCS [24], FITdb [23] and TCPGdb [22] (Supplementary Fig. 1). The TFuncDB provides the broadest primary T cell coverage and the richest experimental metadata, capturing 64 out of 66 metadata schema dimensions compared with at most 41 in other resources. Shared perturbation measurements showed near-perfect agreement (Spearman *ρ ≥* 0.9999), demonstrating that the TFuncDB expands functional and contextual coverage while maintaining fidelity to the original data.

Beyond cataloguing individual screens, the TFuncDB enables direct examination of a gene’s effects across phenotype axes. As an example, we compared knockout effects for genes measured in both proliferation and persistence assays (Fig. 1e). The canonical negative regulators *PTPN2* and *SOCS1* fell in the upper-right quadrant, where knockout increased both phenotypes, consistent with studies showing that their loss enhances T cell expansion, survival or persistence [25, 26]. Conversely, the positive regulators *BATF* and *IL2RA* fell in the lower-left quadrant, where knockout reduced both phenotypes, consistent with their established roles in supporting effector T cell proliferative expansion, survival and accumulation [27, 28]. This cross-phenotype analysis provides a systematic approach to identifying genetic regulators with coordinated or opposing effects on distinct cellular functions, revealing potential functional trade-offs, uncovering underexplored roles of genes across phenotypes, and nominating genetic interventions for experimental validation and multi-phenotype T cell engineering.

### 2.2 T cell Curator, an AI agent that enables accurate and scalable curation of functional T cell perturbation screens

To construct the TFuncDB, we developed a T cell Curator, a multi-agent system based on GPT-5.5 that identifies relevant studies, retrieves manuscripts and supplementary files, and extracts standardized screen metadata and gene-level effects (Fig. 2a). The agents use the corpus schema to distinguish screens and readouts and link each measurement to its biological context. For extraction, a GPT-5.5 orchestrator coordinates specialized agents for screen inventory, supplementary-data triage and extraction (Fig. 2b). Expert feedback from five development iterations was converted into a reusable cheatsheet that guided subsequent curation [29].

**Fig. 2.**
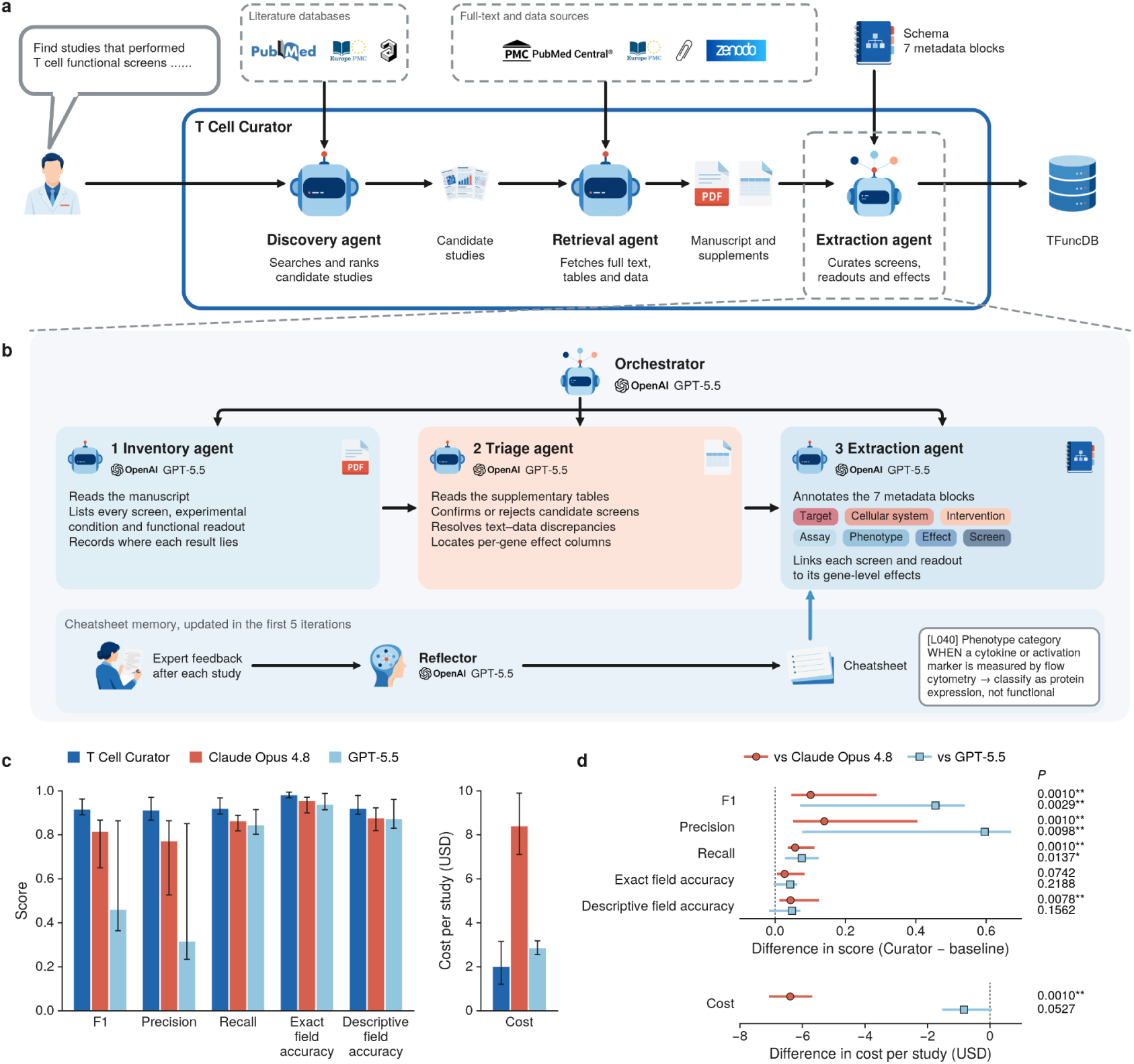
T cell Curator enables accurate and efficient AI-driven curation of functional T cell screens. (a) T cell Curator workflow for discovering publications, retrieving source materials and extracting screens, readouts and gene-level effects. (b) Multi-agent extraction system coordinated by a GPT-5.5 orchestrator. Expert feedback from five development iterations was converted into a reusable curation cheatsheet to improve future iterations. (c) Screen-identification accuracy, metadata-extraction accuracy and inference cost for T cell Curator, Claude Opus 4.8 and GPT-5.5 across 10 publications, 49 screens and 113 readouts. Exact-field accuracy measures the correctness of categorical or numerical values with predefined ground-truth answers, whereas descriptive-field accuracy evaluates the semantic correctness of free-text descriptions without requiring exact textual matches. Bars show means and 95% bootstrap confidence intervals. (d) Paired differences between T cell Curator and each baseline across publications. Lines show 95% confidence intervals; ∗*P* < 0.05 and ∗∗*P* < 0.01 by one-sided exact paired Wilcoxon signed-rank tests.

We evaluated T cell Curator in two stages against an expert-curated benchmark of 10 publications, 49 functional screens and 113 readout records. First, we assessed whether each agent could faithfully identify all functional screens reported in a study. Second, for the identified screens, we assessed the accuracy of the extracted metadata. We compared T cell Curator with Claude Opus 4.8 and GPT-5.5, with all agents instructed to examine the complete manuscripts and supplementary data using the same schema.

T cell Curator achieved the highest screen-identification accuracy, with an F1 score of 0.915, outperforming Claude Opus 4.8 and GPT-5.5 across the benchmark publications (Fig. 2c,d). T cell Curator also achieved 98.0% accuracy for structured metadata and 91.9% recovery of descriptive information, at a mean cost of $2.00 per publication. These results show that the multi-agent workflow provides more accurate and efficient curation than general-purpose agents (Fig. 2c,d).

### 2.3 FuncMap predicts functional perturbation effects across experimental contexts

Existing perturbation models primarily predict transcriptional responses, which do not necessarily reflect functional outcomes such as T cell proliferation, persistence, or cytotoxicity. To directly predict these phenotypes, we developed FuncMap, a tabular transformer that learns from functional perturbation measurements across diverse experimental contexts (Fig. 3a,b). FuncMap builds on top of a tabular foundation model by adding dedicated encoders for gene-level effects from previously published screens, gene evidence, and experimental context, and adapts its attention mechanisms through low-rank fine-tuning on the TFuncDB (Fig. 3a). Through in-context learning, FuncMap generalizes to new experimental settings using a limited set of measured perturbation effects (Fig. 3b).

**Fig. 3.**
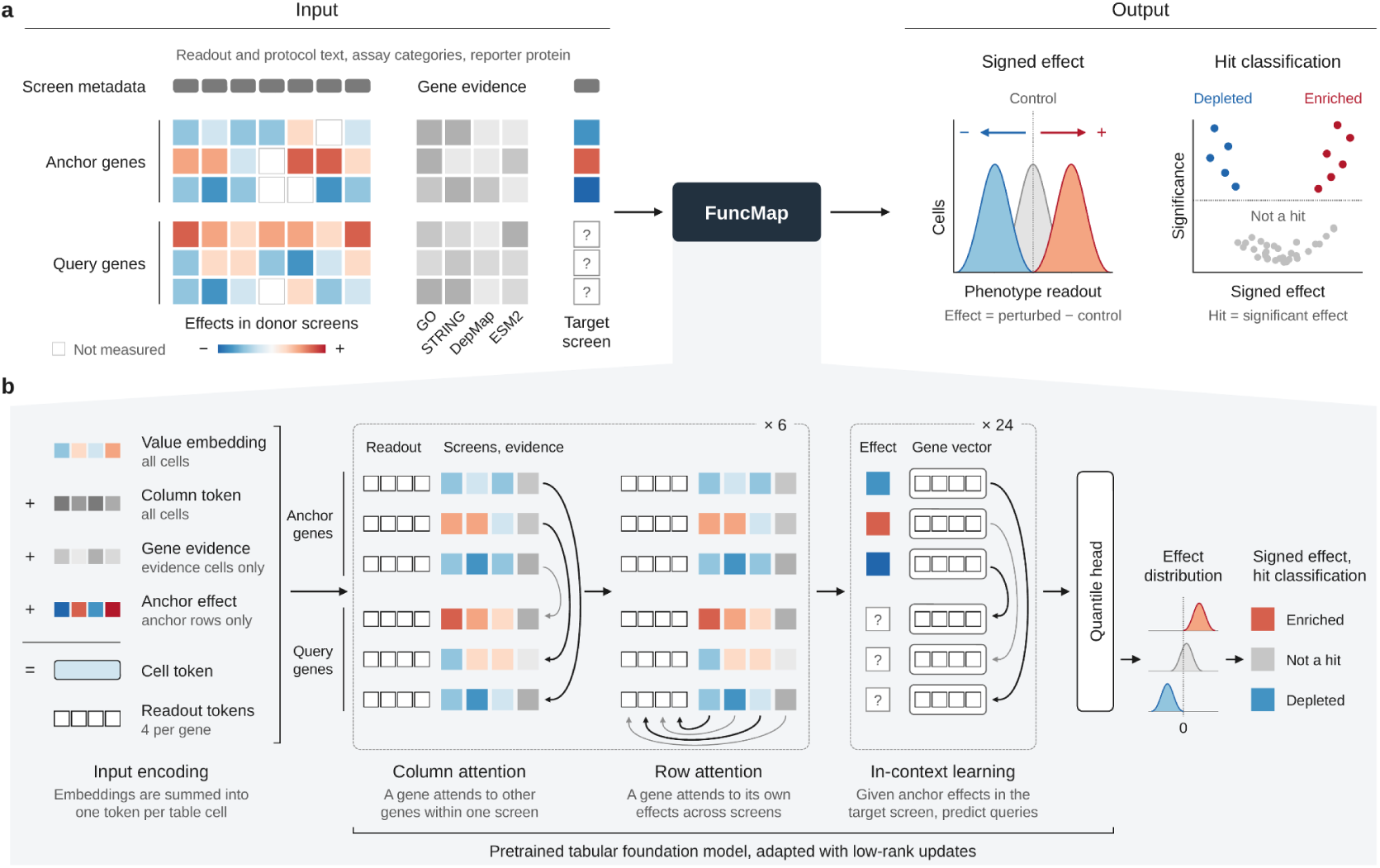
FuncMap architecture for predicting functional genetic perturbation effects across experimental contexts. (a) FuncMap inputs and outputs. The model combines effects measured in donor screens, target-screen anchor genes, screen metadata and gene evidence from Gene Ontology, STRING, DepMap and ESM2. It predicts signed effects for query genes and classifies significant effects as enriched or depleted. (b) Model architecture. Value, column, gene-evidence and anchor-effect embeddings form cell tokens. Six row–column attention blocks capture relationships across genes and screens, with four learnable readout tokens per gene aggregating cell-level information into a gene-level representation. Twenty-four in-context transformer layers use measured anchor effects in the target screen to predict query genes. A quantile head produces effect distributions from which signed-effect and hit-classification outputs are derived. The pretrained tabular foundation model is adapted with low-rank updates.

Specifically, FuncMap encodes experimental conditions, including organism, perturbation modality, antigen receptor, selection pressure and functional readout. It also integrates external gene evidence from Gene Ontology [31], ESM2 protein-sequence embeddings [32], STRING interaction networks [33] and DepMap dependency data [34]. These inputs, along with prior screen measurements and target-screen anchor genes, enter a tabular transformer that learns relationships across genes and experimental contexts. FuncMap predicts both the magnitude and direction of perturbation effects. Because perturbations with large predicted effects are not necessarily statistically significant functional hits, FuncMap scores hits from the tails of the predicted effect distribution rather than from its mean (Fig. 3b, Methods).

### 2.4 FuncMap outperforms state-of-the-art methods at functional perturbation effect prediction

We evaluated FuncMap’s ability to predict unmeasured perturbation effects in a target functional screen. Of the 181 assays in the TFuncDB, 146 assays from 33 publications met the criteria for model training, of which 108 assays from 31 publications were eligible for benchmark evaluation (Methods). For each query gene, methods predicted a signed effect and ranked functional hits, defined by author-reported calls when available, FDR *<* 0.10 or nominal *P <* 0.05. We assessed signed-effect ranking by Spearman correlation and pooled-hit prediction by AUROC.

We evaluated three settings with progressively less information from the target context (Fig. 4a). In Task 1 (within-screen imputation), approximately 20% of measured gene effects were held out from an otherwise observed screen. In Task 2 (unseen screen), the target screen and related screens with the same phenotype from that study were excluded, and *K* = 10 or 50 target-screen genes were provided as anchors. In Task 3 (unseen study), all screens from the target publication were excluded, leaving *K* = 10 or 50 target-screen genes as the only measurements available from that study. *K* = 200 was evaluated as a supplementary sensitivity setting.

**Fig. 4.**
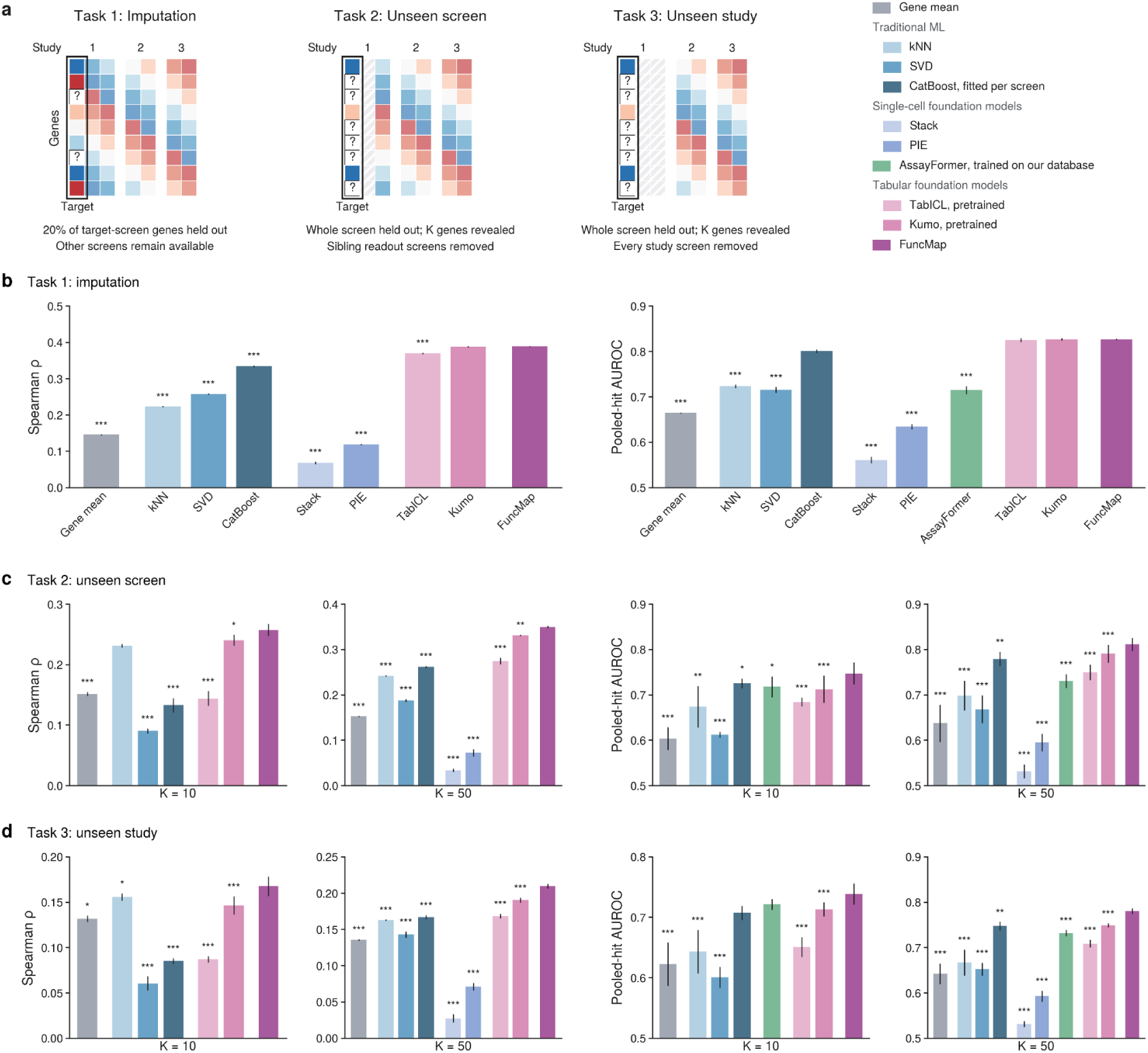
FuncMap predicts screen outcomes across three held-out settings in five repeated runs. (a) Evaluation tasks: prediction of held-out genes within a screen (Task 1), in a new screen with *K* measured anchor genes (Task 2) and in a new study with *K* anchors (Task 3). Each column represents an assay. (b–d) Spearman correlation for signed effects and pooled-hit AUROC for Tasks 1–3; *K* = 10 and 50 are shown for Tasks 2–3. Performance is averaged across screens for Tasks 1 and 2, and across studies for Task 3 after averaging screens within each study. Bars show means across five runs and black lines show the s.d. Stars indicate significant paired comparisons with FuncMap (∗*q* < 0.05, ∗∗*q* < 0.01, ∗∗∗*q* < 0.001). Tests used two-sided paired sign-flip tests across studies with 20,000 permutations and Benjamini–Hochberg correction across 111 comparisons, including K = 200 supplementary analyses. Stack and PIE were not evaluated at *K* = 10 because they require at least ten anchors with available Perturb-seq profiles; AssayFormer does not predict signed effects.

We then benchmarked FuncMap against nine baselines: gene mean, metadata-weighted *k*-nearest neighbors (kNN), singular value decomposition (SVD), the adapted single cell foundation models Stack [35] and PIE [36], per-screen CatBoost, AssayFormer [37] trained on the functional-screen database, and the pretrained tabular models TabICL [38] and Kumo [30] adapted to our functional-screen data. This selection enables us to assess the benefits of FuncMap beyond standard statistical baselines and conventional machine learning, while testing its advantages over recent advances in transcriptomic perturbation modeling and tabular foundation models.

In the imputation task, FuncMap achieved a mean Spearman correlation of 0.388 *±* 0.001 for signed-effect ranking and a pooled-hit AUROC of 0.826 *±* 0.002 across five runs (Fig. 4b, Supplementary Fig. 3). Kumo, the strongest baseline, achieved comparable performance in both signed-effect ranking (0.388 *±* 0.002; *q* = 0.834) and pooled-hit prediction (0.827 *±* 0.002; *q* = 0.932). FuncMap significantly outperformed all other baselines in signed-effect ranking and all baselines except Kumo, TabICL and CatBoost in pooled-hit prediction (Fig. 4b).

In the unseen-screen task, FuncMap led both metrics at *K* = 10 and *K* = 50 (Fig. 4c, Supplementary Fig. 3). With 10 anchors, FuncMap significantly outperformed all baselines except kNN in Spearman correlation and all baselines in pooled-hit prediction. Increasing the number of anchors from 10 to 50 improved both metrics, and at *K* = 50, FuncMap significantly outperformed all baselines in both Spearman correlation and pooled-hit prediction (Fig. 4c).

In the unseen-study task, FuncMap achieved the highest performance in both Spearman correlation and pooled-hit prediction at *K* = 10, significantly outperforming all baselines except AssayFormer and CatBoost in pooled-hit prediction (Fig. 4d, Supplementary Fig. 3). Increasing the number of anchors from 10 to 50 improved both metrics, and FuncMap significantly outperformed all baselines across both metrics at *K* = 50.

Across the 111 Figure 4 comparisons, including the *K* = 200 supplementary setting (Supplementary Fig. 2,3), FuncMap significantly outperformed competing baselines in 103 comparisons after multiple-testing correction. In the remaining eight comparisons, FuncMap performed comparably to the best baseline, with no statistically significant differences.

Given that FuncMap builds on the pretrained Kumo architecture, we examined whether its dedicated encoding mechanisms for screen metadata and external gene evidence contributed to its predictive performance (Supplementary Note 4, Supplementary Fig. 5 and Supplementary Table 3). Removing or shuffling screen metadata reduced performance across 22 of 24 evaluation settings, with statistically significant reductions in 19 and the largest losses when few anchor genes were available. Ablating external gene evidence also reduced predictive performance in unseen studies, although the effects were smaller. These results suggest that the incorporation of experimental context is a major contributor to FuncMap’s improved generalization over Kumo, with external gene evidence providing an additional benefit when predicting perturbation effects in new studies.

### 2.5 FuncMap distinguishes perturbations that enhance or suppress cellular phenotypes

Knowing whether a perturbation increases or decreases a measured phenotype is essential for interpreting its biological effects and prioritizing candidates for experimental validation. Enriched and depleted hits are phenotype-specific labels defined relative to the measured readout after accounting for perturbation modality: enriched hits increase the readout, whereas depleted hits decrease it. We evaluated predictive performance separately for each direction using AUROC, precision@200 and recall@200 (Fig. 5). The cutoff of 200 genes represents approximately 1% of the human protein-coding genome and reflects a realistic budget for follow-up testing.

**Fig. 5.**
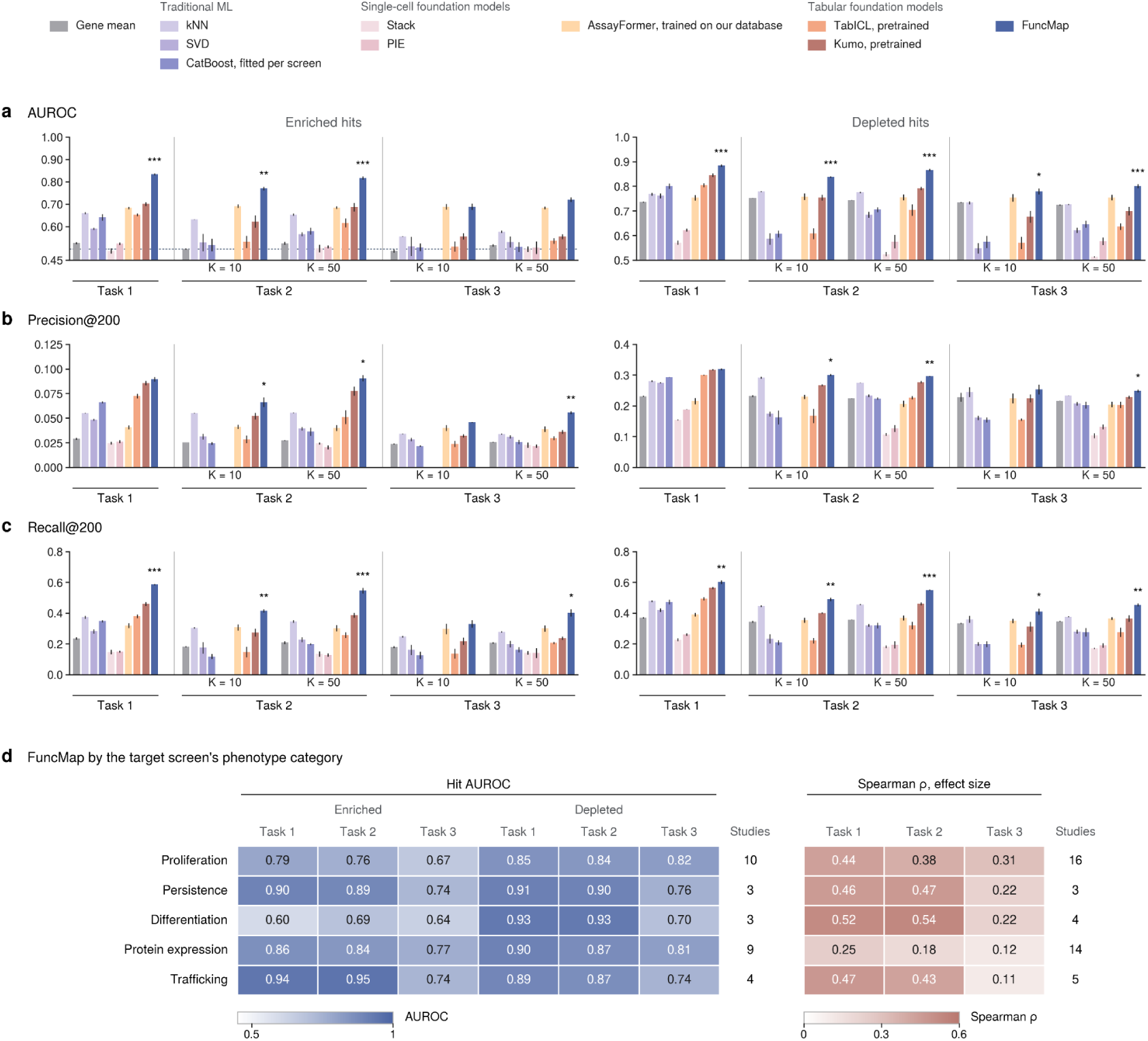
Direction-specific hit ranking across three evaluation tasks in five repeated runs. (a–c) Enriched- and depleted-hit prediction evaluated by AUROC (a), precision@200 (b) and recall@200 (c). Within each panel, enriched hits are shown on the left and depleted hits on the right, grouped by task: within-screen imputation (Task 1), unseen screens (Task 2) and unseen studies (Task 3), with *K* = 10 and *K* = 50 anchors shown for Tasks 2 and 3. Bars show means across five runs, and error bars indicate s.d. FuncMap ranks enriched hits by the upper tail of the predicted effect distribution and depleted hits by the negated lower quantile. Stars indicate that FuncMap significantly outperforms all baselines (∗*q* < 0.05, ∗∗*q* < 0.01, ∗∗∗*q* < 0.001), assessed using two-sided paired sign-flip tests across studies with 20,000 permutations and Benjamini–Hochberg correction across the 246 directional contrasts shown here. Stack and PIE were not evaluated at *K* = 10. (d) FuncMap performance across phenotype categories and evaluation tasks, measured by Spearman correlation for effect size prediction and AUROC for enriched- and depleted-hit identification. Numbers indicate the contributing studies.

In the imputation task, FuncMap achieved the highest performance across all three metrics for both enriched and depleted hits (Fig. 5a–c). It significantly outperformed all baselines in enriched- and depleted-hit AUROC and recall@200, while achieving comparable precision@200 to the strongest baseline.

FuncMap retained strong predictive performance when generalizing to unseen screens and studies (Fig. 5a–c). For unseen screens, FuncMap significantly outperformed all baselines across all three metrics for both enriched and depleted hits at *K* = 10 and *K* = 50. Increasing the number of measured anchor genes from 10 to 50 consistently improved enriched-hit prediction in both settings. For unseen studies, FuncMap significantly outperformed all baselines in depleted-hit AUROC and recall@200 at *K* = 10. At *K* = 50, FuncMap significantly outperformed all baselines across all three depleted-hit metrics and in enriched-hit precision@200 and recall@200, while achieving the highest enriched-hit AUROC without a statistically significant advantage over AssayFormer.

Across the 246 directional comparisons, FuncMap significantly outperformed competing baselines in 239 after multiple-testing correction. In the remaining seven comparisons, no statistically significant differences were observed.

Across phenotype categories, FuncMap demonstrated consistent performance in both effect-size prediction and the identification of enriched and depleted hits (Fig. 5d). Although performance varied across phenotypes and declined when entire studies were held out, FuncMap retained predictive ability across diverse T cell functions, including proliferation, persistence, differentiation, protein expression and trafficking.

### 2.6 FuncMap extends focused in vivo screens to genome-wide prediction

Genome-wide screening in animals is difficult and resource intensive, so *in vivo* studies often use focused gene libraries. Liu et al. [39] performed genome-wide CRISPR screens in primary human T cells transferred into tumor-bearing mice, providing ground truth to test whether FuncMap could extend a focused screen to genome-wide prediction. The study measured IFN-*γ* production and T cell abundance in tumors and spleens across approximately 19,000 genes; the abundance screen alone required 22 mice.

We simulated a focused *in vivo* screen by revealing measurements for 200 genes in each assay and using them as anchors for FuncMap to predict and rank the remaining 18,912 genes genome-wide (Fig. 6a). To reflect the composition of focused libraries, each set of anchors included 10 previously identified enriched hits from other loss-of-function screens in our database and 190 randomly selected genes. Confirmed enriched hits were the perturbations that increased IFN-*γ* production or T cell abundance in the original study, defined as a log2 fold change greater than 0.3 at an FDR below 0.1; this gave 27 hits across the three primary assays (10 for IFN-*γ*, 9 for tumor abundance and 8 for spleen abundance). We then asked whether FuncMap could rank these hits near the top of the genome-wide predictions, where they could be prioritized for the next experiment.

**Fig. 6.**
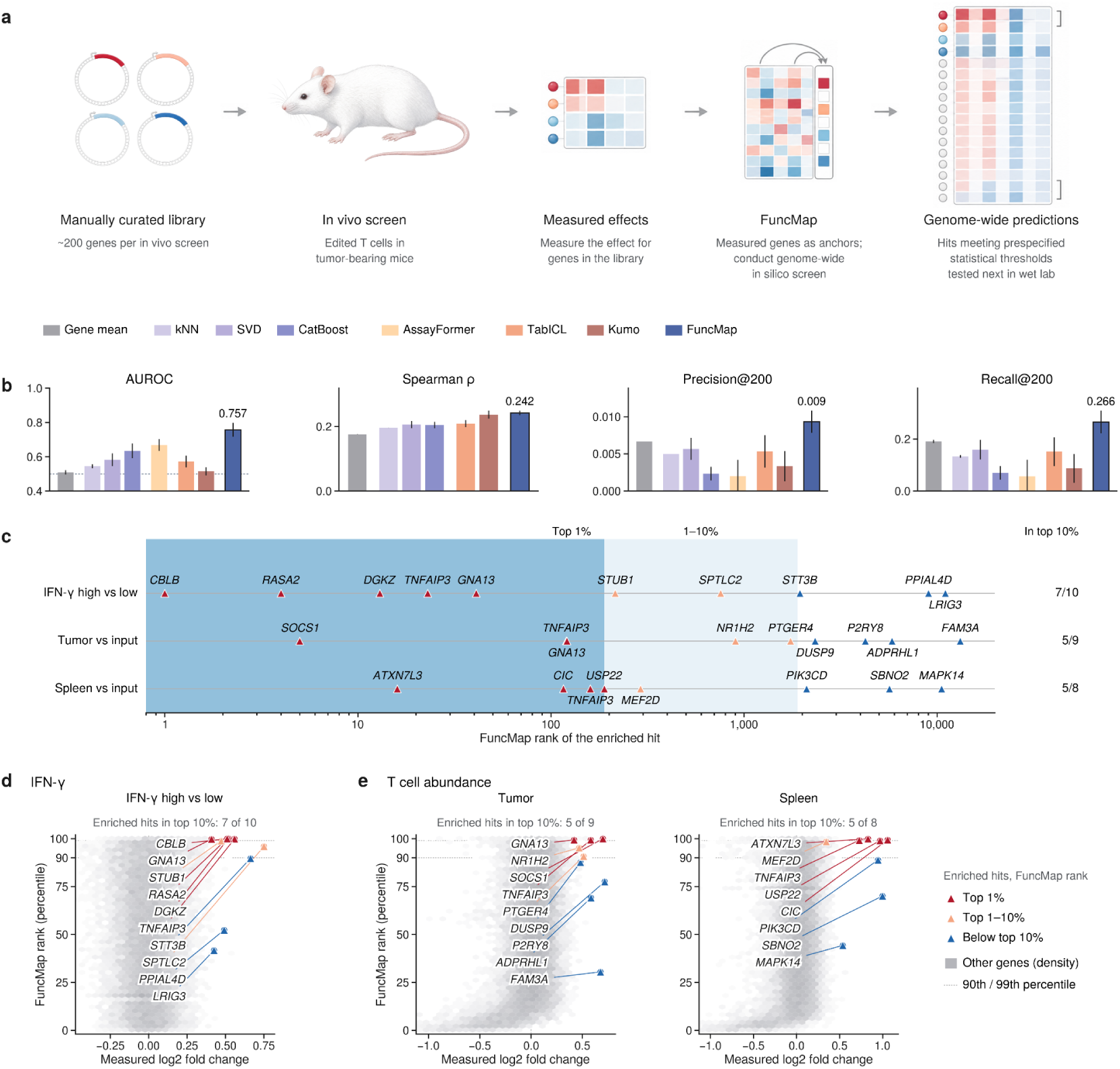
FuncMap extends focused in vivo screens to genome-wide prediction in a held-out study. (a) Proposed workflow: measurements from a focused in vivo screen of approximately 200 genes serve as anchors for FuncMap genome-wide prediction and candidate prioritization. (b) Predictive performance across the three primary Liu et al. assays using 200 anchors per assay (10 known enriched hits and 190 randomly selected genes). Bars compare FuncMap with baselines across four metrics; values are means across five runs and error bars indicate s.d. The highest-performing method is outlined. (c) FuncMap genome-wide ranks of 27 confirmed enriched hits (log2 fold change > 0.3, FDR < 0.1) among 19,112 genes in a representative run, with hits among the anchors individually withheld for prediction. Shading marks the top 1% and 1–10%. Across five runs, 15.4 ± 1.5 hits ranked in the top 10% and 10.2 ± 1.5 in the top 1%. (d,e) Measured effects and FuncMap percentile ranks for confirmed enriched hits in the IFN-γ (d), tumor-abundance and spleen-abundance (e) screens. Triangles indicate confirmed hits, colors indicate their rank tiers and the background shows the density of all other genes.

FuncMap, without further supervised finetuning, achieved the highest mean performance among all methods across all four metrics (AUROC, Spearman, precision@200, and recall@200), including a mean enriched-hit AUROC of 0.757 *±* 0.041, compared with 0.668 *±* 0.035 for the next best method, AssayFormer (Fig. 6b). Across five runs, FuncMap placed a mean of 15.4 *±* 1.5 of the 27 confirmed enriched hits in its top decile and 10.2 *±* 1.5 in its top percentile, against 2.7 and 0.27 expected by chance, and the median hit fell at the 96.1st percentile of the genome-wide ranking. In a representative run, shown in Fig. 6c, 17 of the 27 hits fell in the top decile, spread across the IFN-*γ* (7 of 10), tumor-abundance (5 of 9) and spleen-abundance (5 of 8) screens (Fig. 6d,e). These results show that a focused *in vivo* library can provide enough information for FuncMap to prioritize genome-wide candidates for follow-up experiments.

To test whether FuncMap’s predictive performance in the Liu et al. study could be attributed solely to prior *in vivo* screens or *ex vivo* IFN-*γ* screens [40] in the corpus, we retrained the model after removing these screens, either collectively or by phenotype category (Supplementary Fig. 4). None of these removals significantly reduced predictive performance relative to the full corpus, suggesting that genome-wide prediction in a new *in vivo* study draws on functional knowledge across the corpus rather than relying exclusively on closely related screens.

## 3 Discussion

A central goal of predictive cell modeling is to understand and ultimately engineer cellular behavior. Recent advances, including STATE, X-Cell, CellFlow, Squidiff, Stack and PIE, have improved our ability to predict transcriptional responses across genetic interventions and cellular contexts [1–4, 35, 36]. However, the transcriptome captures only one layer of a complex regulatory system in which protein activity, post-transcriptional regulation and epigenetic regulation collectively shape cellular function [5–8, 13]. This distinction is particularly important in cellular immunotherapy, where the therapeutic efficacy of engineered T cells depends on functional properties such as proliferation, persistence, tumor recognition and elimination of malignant cells. While transcriptomic predictions can provide mechanistic insights, directly predicting functional phenotypes allows researchers to prioritize genetic interventions based on their expected effects on the biological outcomes they seek to improve.

A largely untapped source of information for functional prediction is the collective knowledge generated by previous perturbation experiments. Although individual genetic screens are designed to address specific biological questions, their measurements may also inform subsequent experiments in different cellular and physiological contexts. Realizing this potential requires preserving not only the measured perturbation effects but also the experimental conditions under which they were observed. A key strength of AI agents is their ability to synthesize large, heterogeneous bodies of scientific data into standardized, reusable resources. Building on existing perturbation databases and AI-assisted curation efforts [20, 22, 23, 41], we developed a multi-agent system to construct the TFuncDB, comprising 1,237,673 gene-level effects from 181 assay instances across 38 publications. The corpus links functional measurements to their experimental contexts, providing a foundation for learning how genetic perturbations affect T cell function under different biological conditions. By training FuncMap on these standardized measurements, we show that functional knowledge accumulated across previous functional screens can be leveraged to predict the effects of unmeasured perturbations in new experimental settings.

The predictive results highlight the importance of learning directly from functional measurements rather than relying exclusively on transcriptomic representations. Stack and PIE performed below several simpler baselines in our functional benchmarks, suggesting that representations optimized for transcriptional responses do not necessarily capture the information most relevant to downstream cellular function [42–44]. This does not imply that transcriptomic data lack predictive value; molecular and functional measurements reflect different aspects of a perturbation response [7, 8]. FuncMap instead learns from experimentally measured functional effects and integrates related screens, experimental metadata and external gene knowledge. FuncMap consistently outperformed existing methods in identifying both enriched and depleted hits, with particularly robust performance in depleted-hit prediction across experimental contexts. Our results also demonstrate the importance of experimental context in predicting gene function. FuncMap demonstrated its greatest advantages over existing approaches when predicting perturbation effects in previously unseen screens and independent studies. Removing or shuffling experimental metadata substantially reduced predictive performance, particularly when few measurements from the target experiment were available.

An important application of functional prediction is to expand the discovery potential of experimentally constrained screens. Genome-wide perturbation screening remains particularly challenging in primary cells and *in vivo* systems, where delivery, sample availability and experimental throughput limit the number of interventions that can be tested [14–18, 37]. In our retrospective evaluation of a genome-wide *in vivo* T cell study [39], measurements of 200 genes per assay enabled FuncMap to recover 57% of confirmed enriched hits within the top 10% of genome-wide predictions and approximately 38% within the top 1%. These results illustrate how focused experimental screens could be coupled with computational prediction to prioritize subsequent experiments beyond the original perturbation library. Rather than replacing experimental screening, this approach offers a means of directing experimental resources toward candidates informed by both historical functional knowledge and measurements from the biological system of interest.

Several limitations remain. FuncMap’s predictive ability depends on the functional phenotypes and experimental contexts represented in its training corpus, and its generalization to substantially different cellular systems and previously unrepresented readouts remains to be established. Moreover, functional hit predictions reflect assay-specific outcomes rather than therapeutic efficacy, which depends on multiple interacting cellular properties. Our *in vivo* evaluation was retrospective, and prospective studies are needed to establish the experimental utility of model-guided candidate selection. The release of T cell Curator, TFuncDB and FuncMap provides an extensible framework through which newly generated functional measurements can inform future predictions. As functional perturbation data accumulate, this framework could enable a more cumulative approach to cellular engineering, in which each experiment contributes not only to understanding the system under investigation but also to guiding subsequent biological discovery.

## 4 Methods

### 4.1 Metadata schema and data representation

The TFuncDB uses a schema comprising seven metadata blocks and 66 fields: target, cellular system, intervention, assay, phenotype, effect and screen (Supplementary Table 1). Core fields include gene identifier; T cell type, organism and antigen receptor; perturbation modality and delivery method; stimulation, timing and selection pressure; phenotype name, category and measurement method; effect size, statistical significance and control definition; and screen identity and data provenance. This design separates biological identity from experimental context, allowing perturbation effects to be compared across heterogeneous studies. The studies in the database are listed in Supplementary Table 4.

A screen is defined as a perturbation library applied to a single cellular system using one intervention method, and a readout as a unique assay–phenotype combination. The fundamental unit of curation was one target–readout pair within a screen. Experimental arms differing in cellular system, intervention modality, or perturbation library were assigned separate screen identifiers, whereas distinct assay conditions or phenotypes measured within the same screen were retained as separate readouts. Each target was mapped to an Ensembl gene identifier, with combinatorial perturbations represented as ordered gene sets. Standardized annotations captured T cell identity and antigen receptor configuration, perturbation modality and delivery, stimulation and selection conditions, phenotype category, and measurement method. Quantitative effects were recorded as log2 fold changes with associated statistical measures, including *P* values, false-discovery rates, and standard errors where available, alongside their control definitions. Together, this structure preserves the context dependence of T cell function while supporting systematic comparisons across studies.

### 4.2 A multi-agent system enables accurate curation of a T cell functional-screen database from fragmented data sources

T cell Curator was designed to automate literature discovery, source retrieval and schema-guided curation of functional T cell screens (Fig. 2a). A discovery agent performs a deterministic literature search across OpenAlex [45], PubMed and Europe PMC in every run, and ranks candidate studies. A retrieval agent obtains the full text, supplementary tables and associated repository files. The retrieval agent uses tools to access PubMed and PubMed Central [46], Europe PMC [47], Zenodo [48] and Paperclip [49] to retrieve these artifacts associated with a study. The extraction system then converts these materials into standardized screen, readout and gene-level effect records (Supplementary Note 1).

A central design principle was to separate high-level reasoning and coordination from specialized execution (Supplementary Note 2). A centralized orchestrator handles scientific decision-making, planning and reconciliation across experiments, while specialized subagents perform individual curation tasks using tools and execution harnesses (Fig. 2b and Supplementary Table 2). The inventory agent reads the manuscript and enumerates every reported combination of screen, experimental condition and functional readout. The triage agent reconciles this inventory with the supplementary tables, confirms which experiments contain curatable gene-level measurements and identifies the relevant files, sheets and columns. The extraction agent annotates the seven schema blocks and links each readout to its quantitative effects. The schema served as an executable curation manual. Field definitions, requiredness rules and controlled vocabularies were parsed directly from the schema and supplied to the relevant agents (Supplementary Note 3).

For quantitative effect extraction, supplementary datasets often contain thousands of rows, multiple measurement columns and heterogeneous formatting, including complex or presentation-oriented table layouts. Direct agent-based extraction would require processing large tables within the model’s context window and interpreting inconsistent data structures. To address these challenges, we separated agent-guided interpretation from deterministic data extraction. For each readout, the extraction agent generated a machine-readable mapping specifying the source file, worksheet, experimental row filters, target identifiers and effect columns (log2 fold changes, *P* values and false-discovery rates). Deterministic code executed these mappings over the complete source tables, followed by row-level provenance checks to verify extracted values against their original source.

To improve curation consistency across studies, we implemented an evolving external memory inspired by Dynamic Cheatsheet [29] and Agentic Context Engineering [50]. Following each of the first five development iterations, an expert reviewed the extracted records, and a reflection agent generalized recurring errors into reusable, study-independent curation rules. For example, intracellular cytokine measurements were classified as protein expression rather than cellular function. These rules were incorporated into a shared cheatsheet supplied to subsequent extraction agents, enabling improvements without updating model parameters or retaining entire study transcripts. Unlike self-curated memory, our approach relied on expert feedback and retained only transferable curation principles.

To evaluate the performance of our agent, an expert manually curated every metadata field and effect size across 10 publications, 49 expert-defined screens and 113 readout records. T cell Curator was compared with general-purpose Claude Opus 4.8 and GPT-5.5 agents. All systems received the same manuscripts, supplementary data, schema and output specification. Baselines were instructed to examine complete manuscripts and supplementary tables and were given delegation tools for parallel document analysis. Screen identification was evaluated by precision, recall and F1. Structured fields, including controlled vocabularies, ontology identifiers, numerical metadata and publication identifiers, were scored by normalized exact matching. Free-text fields were assessed against the expert annotation and complete manuscript by an independent language-model judge (Claude Sonnet 4.6). Confidence intervals were calculated by resampling publications with replacement using 10,000 bootstrap replicates. Paired comparisons used exact one-sided Wilcoxon signed-rank tests across the 10 publications, with the direction specified in advance as favoring T cell Curator; reported *P* values are unadjusted. Each system was run once per publication, so confidence intervals quantify between-publication rather than run-to-run variation. Inference costs were calculated from recorded API token usage.

### 4.3 Preprocessing and harmonization of the TFuncDB for FuncMap

We converted the curated corpus into a gene-by-screen matrix in which each column represented a distinct functional assay and readout. Gene symbols were converted to uppercase, while the original target identifiers, species and experimental metadata were retained. Effect directions were harmonized using both the reported statistical contrast and the perturbation modality. Raw effects were first oriented according to whether a positive value represented enrichment or depletion of the measured phenotype. Loss-of-function modalities were then sign-inverted, whereas gain-of-function modalities retained their sign. The resulting signed score was defined such that a positive value indicated that the gene promoted the measured phenotype and a negative value indicated that it suppressed the phenotype.

Author-reported hit calls were retained when available. Otherwise, hits were defined using an FDR threshold of 0.10 or, when FDR was unavailable, a nominal *P* value threshold of 0.05. Missing significance values remained missing. Assays were included in the signed-effect matrix if they contained at least 100 genes, both positive and negative effects, non-zero variance and no extreme scale anomaly. Assays were eligible for hit prediction only when the hit prevalence was between 0.5% and 40%; constant hit columns were treated as unavailable.

To make effect magnitudes comparable across studies and statistical methods, signed effects were standardized separately within each assay. Values were winsorized at the 1st and 99th percentiles and then converted to *z*-scores. Missing gene–assay combinations remained missing and were not replaced by zero. Free-text statistical methods were mapped to a controlled vocabulary, and categorical metadata levels observed in only one study were grouped as “other” to prevent study-specific labels from acting as identifiers.

#### Cross-phenotype analysis of genetic perturbations

The TFuncDB enables systematic comparison of genetic perturbation effects across phenotypes and perturbation modalities. To illustrate this capability, we examined how gene knockout affects two T cell functions: proliferation and persistence (Fig. 1e). We restricted the analysis to CRISPR knockout assays and retained genes with measurements in both phenotype categories. For each gene, standardized knockout effects were averaged across available assays within each category, yielding one score for proliferation and one for persistence. These effects are reported in the knockout orientation given by the reported contrast — that is, before the loss-of-function sign inversion applied during harmonization — so that a positive value corresponds directly to the experimental observation that knockout raised the measured phenotype.

Positive values indicate that gene knockout increases the measured phenotype, whereas negative values indicate that knockout decreases it. Genes in the upper-right quadrant therefore suppress both phenotypes, whereas genes in the lower-left quadrant promote both phenotypes. Previously characterized negative regulators (*PTPN2*, *SOCS1*, *ZC3H12A*, *TET2*, *NR4A1*, *RASA2* and *CBLB*) and positive regulators (*FOXO1*, *IL2RA*, *BACH2* and *BATF*) were highlighted, with all other genes shown in grey.

### 4.4 FuncMap architecture

#### Prediction task and inputs

FuncMap predicts perturbation effects in a target functional screen from a small set of experimentally measured anchor genes. The model receives the anchor measurements and predicts effects for the remaining query genes.

For each prediction task, we constructed a gene-by-feature table. Rows represented genes, and columns contained measurements from the target screen and eligible reference screens. The target-screen column contained measured effects for the anchors and missing values for the queries. Reference screens were excluded according to the evaluation task. For held-study evaluation, all screens from the target study were excluded.

We supplemented the functional measurements with external gene evidence. Gene Ontology annotations [31] (biological process, molecular function and cellular component) were embedded by Qwen3.5-35B-A3B-Base [51]. STRING v12.0 [33] network embeddings (SPACE), DepMap Chronos gene-effect profiles [34] across 1,186 cell lines and ESM-2 protein embeddings [32] were each reduced to 128 dimensions using principal component analysis. Each evidence source was independently encoded into a 256-dimensional representation using a two-layer multilayer perceptron and added to the corresponding gene row. Missing measurements and evidence were masked.

Screen metadata comprised 12 categorical fields, six numerical fields, two text descriptions and, where applicable, the reporter gene, describing the phenotype, perturbation modality, cellular system and experimental context. Readout and protocol descriptions were embedded using PubMedBERT [52], and reporter genes were represented using ESM-2 protein embeddings. These inputs were jointly encoded into a 128-dimensional screen representation. Reference-screen columns were additionally encoded using their metadata similarity and functional concordance with the target screen.

#### Input encoding and transformer backbone

We initialized the base predictor from the pretrained Kumo tabular transformer [30]. Functional measurements and gene-level statistics were entered as numerical table values. Separate encoders converted screen metadata into context vectors and external gene evidence into 256-dimensional representations.

Column metadata was added to the corresponding cell embeddings at input and within each of the six table-attention blocks. Target-screen metadata was added to four readout tokens that summarize information for each gene. The backbone also retained its 24 in-context transformer layers, which use the measured anchors to predict query effects.

We adapted the model using low-rank adaptation (LoRA) on the query–key–value and output projections of its attention modules. The pretrained weights were fixed, while the LoRA parameters and the added metadata and evidence encoders were trained jointly.

#### Quantile regression

We standardized target-screen effects using the mean and standard deviation of the anchor measurements. For each query gene, the base predictor estimated a distribution of possible effects using 999 quantiles, spanning the 0.1st to 99.9th percentiles [30]. The model predicted these quantiles as corrections to a donor-derived effect prior, which was then added back to obtain the predicted effect distribution.

The model was trained with pinball loss,

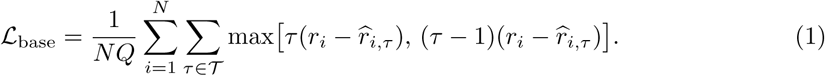

Here, *N* is the number of valid query genes, *Q* is the number of quantiles, *τ* is the quantile level, *r_i_* is the observed residual effect, and *r̂_i,τ_* is its predicted quantile. This loss trains the model to estimate different percentiles of the effect distribution.

#### Prediction scores

All prediction scores were derived from the predicted effect distribution, without training a separate readout for hit prediction. The mean of the predicted effect quantiles provided the signed-effect score, which we converted back to the original assay scale.

For direction-specific hit prediction, we oriented the predicted effect distribution according to the perturbation modality and assay convention, such that positive effects corresponded to increases in the measured readout. When the direction was reversed, the oriented quantile at level *τ* was obtained by negating the original quantile at level 1 *− τ*. We denote the 95th and 5th percentiles of the oriented distribution by *q*_0.95_ and *q*_0.05_, respectively, and define the width of the central 90% prediction interval as *w* = *q*_0.95_ *− q*_0.05_.

For enriched-hit prediction, we ranked genes using the upper tail of the predicted effect distribution with an additional term accounting for predictive uncertainty,

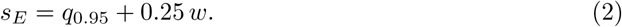

This score prioritizes genes with potentially large positive effects, including those whose effects are less precisely estimated. For depleted-hit prediction, we ranked genes using the negative lower quantile,

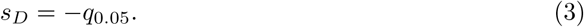

For pooled-hit prediction, we used the more extreme of the two tails with the same uncertainty term,

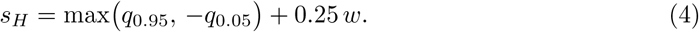

All three scores preserve within-screen rankings under the transformation from standardized effects to the original assay scale.

#### Selection of hit-prediction scores

We compared candidate enriched-hit scores (*q*_0.95_, *q*_0.99_, *q*_0.95_ + *αw* with *α ∈ {*0.25, 0.5, 1, 2*}*, and tail probabilities of large positive effects) on the 30 benchmark studies other than the Fig. 6 study. We selected *q*_0.95_ + 0.25*w*, which gave the highest mean enriched-hit AUROC across the Fig. 5 settings while holding average precision, precision@200 and recall@200 within 0.005 of *q*_0.95_ alone.

#### Optimization and inference

The model used AdamW, bfloat16 mixed precision and gradient-norm clipping at 1. Each base-predictor training step sampled one source screen, divided its genes into anchors and up to 512 queries, and excluded that study from the reference screens.

For each held-out study, we selected hyperparameters using separate inner-validation studies (Supplementary Table 5). The search varied encoder dimensions, dropout, weight decay, LoRA rank, learning rates and anchor sampling. We trained 16 configurations for 300 steps each, then restarted the leading six and trained them for up to 2,000 steps. Checkpoints were selected by validation Spearman correlation, subject to a maximum decrease of 0.005 in pooled-hit AUROC relative to initialization.

### 4.5 Evaluation of functional prediction

#### Task description

Of the 181 assays from 38 publications in the TFuncDB, we excluded three assays reporting only ranks without signed effects and 32 assays measuring fewer than 100 genes, leaving 146 assays from 33 publications for model training. For benchmark evaluation, we further restricted the cohort to assays measuring at least 220 genes to accommodate up to 200 anchor genes and at least 20 query genes. This resulted in a fixed evaluation cohort of 108 assays from 31 publications.

We evaluated FuncMap on the audited functional-screen corpus using a fixed cohort of 108 assays from 31 publications and three prediction tasks. Each episode contained a target screen with *K* genes revealed at inference time; methods predicted continuous signed effects and functional hits for the remaining genes. The benchmark was repeated five times: run 0 was the original benchmark and runs 1–4 used new seeds and new draws of random revealed genes for adaptation tasks or new folds for imputation. The main figures show *K* = 10 and 50 for adaptation tasks; *K* = 200 is reported as a supplementary sensitivity analysis.

1. Within-screen imputation: We withheld approximately 20% of measured entries per screen in each of five folds. The remaining entries provided anchors, capped at 1,000 per screen. Predictions from the five held-out folds were combined before scoring.
2. Unseen-screen adaptation: We excluded the target screen and screens from the same study with the same phenotype identifier from the reference database. The model received 10, 50 or 200 target-screen anchors and predicted the remaining genes.
3. Unseen-study adaptation: We excluded all screens from the target study from the reference database. Each target screen was evaluated separately using 10, 50 or 200 anchors, without access to measurements from other screens in that study.

#### Baseline methods

We compared FuncMap with nine baselines spanning simple aggregation, matrix completion, per-screen supervised learning, single cell foundation models and pretrained tabular models. The baselines were gene mean, metadata-weighted *k*-nearest neighbors (kNN), singular value decomposition (SVD), CatBoost, AssayFormer [37], TabICL [38], Kumo [30], Stack [35] and PIE [36].

Gene mean averaged standardized effects across eligible reference screens. Metadata kNN combined effects from reference screens using weights derived from the similarity of their metadata embeddings to the target screen. For SVD, missing entries in the standardized gene-by-screen matrix were initialized with the corresponding reference-screen mean, followed by 12 rounds of low-rank reconstruction in which observed values remained fixed. The resulting gene factors were used for anchor-fitted ridge and logistic regression. CatBoost was fitted from scratch within each target screen using revealed genes. AssayFormer was trained on the functional-screen database and produced separate hit rankings for phenotype descriptions specifying an increase or decrease; it did not produce signed-effect predictions. TabICL (27M) and Kumo used released pretrained checkpoints adapted to our TFuncDB data.

For Stack and PIE, we used pretrained Stack and PIE models, fine-tuned on the CD4^+^ T cell Perturb-seq data of Zhu et al. [53] 8 hours after stimulation to predict an RNA-response profile for each perturbation, then learned how these profiles related to the target functional outcome.

For Stack, measured perturbation profiles from donors D1–D3 served as prompts, and non-targeting control cells from donor D4 defined the prediction context. Generated profiles were averaged and converted to log-fold changes relative to generated controls. For PIE, control expression defined the reference context, while biological knowledge and evidence from its original training datasets supported prediction. We used PIE’s directly predicted log-fold-change profiles without adding the perturbed-cell responses of Zhu et al. to its evidence bank. For each target screen, we used the anchor genes to fit ridge regression from predicted RNA profiles to measured functional effects and logistic regression from the same profiles to hit labels. We then applied these models to the query genes. Only these screen-specific readouts were trained; preprocessing and regularization selection also used anchors only.

#### Performance metrics and statistics

Signed-effect prediction was assessed using Spearman correlation and direction-agnostic hit ranking using pooled-hit AUROC. Directional evaluation considered enriched and depleted hits separately, defined by reported significance and an increase or decrease in the named readout after accounting for loss- or gain-of-function perturbation. Author-reported calls were used when available; otherwise, FDR *<* 0.10 was used, or nominal *P <* 0.05 when FDR was unavailable. Missing or unreliable significance or direction information was treated as unknown. These labels reflect reported significance and curated direction, not independently verified one-sided significance or therapeutic benefit. FuncMap used the enriched-hit score *s_E_* for enriched ranking and the depleted-hit score *s_D_* for depleted ranking.

Directional rankings were assessed using AUROC, precision@200 and recall@200. Precision@200 was the number of confirmed directional hits among the top 200 queries divided by 200. Recall@200 was the fraction of all confirmed directional hits recovered among the top 200.

All methods used the same anchor and query assignments and reference-screen exclusions. Stack and PIE required at least ten revealed genes with available Perturb-seq profiles to fit the screen-specific ridge readout and therefore were not evaluated at *K* = 10. AssayFormer was evaluated for pooled and directional hit ranking but not signed effects. Missing predictions and undefined metrics remained missing. Bars report the mean across five runs and error lines the s.d. across runs; these error lines describe run-to-run variation rather than cross-study uncertainty. For paired comparisons, the FuncMap–baseline difference was averaged across runs within each study (Supplementary Fig. 3). Percentile 95% confidence intervals used 20,000 bootstrap resamples of studies, and significance was assessed with two-sided paired sign-flip tests using 20,000 sign assignments. Benjamini–Hochberg correction was applied across the 111 Figure 4 contrasts, including *K* = 200, and separately across the 246 directional contrasts in Figure 5.

#### Genome-wide prediction from focused in vivo screens

To test whether FuncMap could extend a focused *in vivo* screen to genome-wide prediction, we used a genome-wide *in vivo* T cell screening study in our corpus, conducted by Liu et al. [39] in primary human T cells transferred into tumor-bearing mice. The study reported four genome-wide contrasts. Three primary assays measured IFN-*γ* production (IFN-*γ*-high versus IFN-*γ*-low), tumor abundance (tumor versus input) and spleen abundance (spleen versus input); a fourth contrast compared tumor with spleen abundance, two post-transfer compartments, and was excluded from this analysis, so all reported metrics and hit counts refer to the three primary assays. Confirmed enriched hits were defined as genes with a log2 fold change greater than 0.3 and an FDR below 0.1 in the original study, giving 27 hits across the three primary assays: 10 for IFN-*γ* production, 9 for tumor abundance and 8 for spleen abundance. All screens from this study were excluded from model training and the reference database, and FuncMap was applied without further supervised fine-tuning.

For each assay, we simulated a focused *in vivo* screen by providing measurements for 200 anchor genes and predicting effects for the remaining 18,912 of the 19,112 genes in the genome-wide prediction space. To reflect the composition of focused libraries, each anchor set included 10 previously identified enriched hits from other loss-of-function screens in the corpus and 190 randomly selected genes. The evaluation was repeated across five runs.

Predictive performance was evaluated on non-anchor genes with measured outcomes using enriched-hit AUROC, precision@200, recall@200 and Spearman correlation. Metrics were averaged across the three primary assays and five runs. Counts of confirmed enriched hits recovered in the top decile and top percentile are reported as the mean *±* s.d. across the five runs, alongside the counts expected by chance, 2.7 and 0.27 for the 27 hits. All baselines were evaluated using the same anchor and query genes. To assess whether FuncMap could prioritize candidates for follow-up experiments, we examined the genome-wide rankings of the 27 confirmed enriched hits in the three primary assays.

## Data availability

The TFuncDB generated in this study is available at https://huggingface.co/datasets/ymao17/TFuncDB. An interactive browser for TFuncDB is available at https://yuncongmao.github.io/tfuncdb-site/explore.html. The release contains the harmonized gene-level perturbation effects together with the seven metadata blocks described in Supplementary Table 1, which record the cellular system, intervention, assay context, phenotype and statistical contrast for every measurement. The corpus was assembled from previously published studies; the primary data remain available from the original publications and their supplementary materials, which are identified in the corpus provenance fields. External resources used for gene evidence are publicly available from the Gene Ontology, STRING v12.0, DepMap and ESM-2, as cited in the Methods.

## Code availability

Code for T cell Curator and FuncMap is available at https://github.com/yuncongmao/TFuncDB, covering the multi-agent curation pipeline, the FuncMap model implementation and the training and evaluation harness. Trained FuncMap model weights are available at https://huggingface.co/ymao17/funcmap. Scripts that reproduce the analyses and figures reported here are available at https://github.com/yuncongmao/TFuncDB/tree/main/figures.

## Acknowledgements

We thank Dr. Stanley Qi for helpful discussions and for feedback on future directions of this work.

## Contributions

Y.M., E.D., T.R. and J.Z. conceived the study. Y.M., E.D., Ji.Z., H.Z., S.W., B.S.L., A.H., T.R. and J.Z. performed research, designed the agent framework and the machine learning algorithm framework, analyzed data and wrote the manuscript. Y.C. and A.M. provided feedback. J.Z. and T.R. supervised the research.

## Ethics declarations

