## Supplemental Materials for "Predicting T Cell Function Beyond the Transcriptome"


Yuncong Mao *et al.*

Correspondence: James Zou, jamesz@stanford.edu; Theo Roth, troth@stanford.edu


**This file contains:**


Supplementary Table 1 | Metadata schema for CRISPR screens in immune cells

Supplementary Table 2 | Agent configuration

Supplementary Table 3 | Ablation of screen metadata and external gene evidence: Spearman correlation and hit AUROC

Supplementary Table 4 | Studies in the database

Supplementary Table 5 | Hyperparameters of the released FuncMap model

Supplementary Figure 1 | Comparison of this corpus with BioGRID ORCS, FITdb and TCPGdb

Supplementary Figure 2 | Figure 4 results with 200 revealed genes per screen

Supplementary Figure 3 | Paired comparison of FuncMap with each baseline

Supplementary Figure 4 | Effect of removing in vivo screens, individual in vivo phenotype categories, or ex vivo IFN-$\gamma$ screens

Supplementary Figure 5 | Contributions of screen metadata and external gene evidence to FuncMap performance

Supplementary Note 1 | Tools and data services

Supplementary Note 2 | Multi-agent orchestration and execution algorithms

Supplementary Note 3 | Agent prompts

Supplementary Note 4 | Ablation of screen metadata and external gene evidence

### Supplementary Tables

#### Supplementary Table 1 | Metadata schema for CRISPR screens in immune cells, version 0.2.0.

The schema describes one record per target and readout within one screen. Its 66 fields (37 required, 29 optional) are grouped into seven blocks, listed in experimental order. Colors identify the blocks in the overview and detailed definitions below.

| Block | Describes | Recorded per | AnnData location | Required | Optional |
|---|---|---|---|---|---|
| `target` | the gene or element that was perturbed | target | `.obs` | 3 | 2 |
| `cellular_system` | the cells before library introduction: cell type, organism, source and antigen receptor | screen (constant) | `.obs` (broadcast) and `.uns` | 7 | 5 |
| `intervention` | perturbation modality, delivery method and guide library | screen (constant) | `.obs` (broadcast) and `.uns` | 4 | 6 |
| `assay` | conditions after library introduction: stimulation, selection pressure, culture and timing | per readout | `.var` and `.uns` | 3 | 6 |
| `phenotype` | what was measured, and by which method | per readout | `.var` and `.uns` | 2 | 3 |
| `effect` | quantitative effects and their reference conditions | per target × readout | `.layers` (values); `.uns` (control, test) | 5 | 1 |
| `screen` | the screen as a whole and the publication reporting it | screen | `.uns` | 13 | 6 |

##### `target` | Target Metadata

| Field | Type | Definition, permitted values and main rule |
|---|---|---|
| ***Required fields*** | | |
| `target_id` | str | A unique identifier for the target.<br>An Ensembl gene identifier for the screen's organism; gene symbols are not used as identifiers. For a combination, join all component identifiers with `|` in source order. |
| `target_name` | str | The human-readable name of the target.<br>HGNC, MGI or RGD gene symbol, retaining the capitalization specified by that authority. For a combination, the symbols joined with `|` in the order of `target_id`. |
| `target_type` | categorical | Type of perturbed target represented by the record.<br>*One of:* `"gene"`, `"combination"`, `"noncoding_rna"`, `"regulatory_element"`, `"other"`<br>A curated record is `"gene"` or `"combination"`; the other values are reserved. |
| ***Optional fields*** | | |
| `target_genomic_location` | str | Genomic coordinates in the format `"chr:start-end"` (e.g., `"chr17:7661779-7687550"`).<br>The assembly is recorded in `screen_genome_assembly`. |
| `target_is_endogenous` | bool | Whether the target is an endogenous element (`true`) or exogenous, for example a transgene or reporter (`false`). |

#### `cellular_system` | Cellular System Metadata

| Field | Type | Definition, permitted values and main rule |
| --- | --- | --- |
| ***Required fields*** | | |
| `cellular_system_name` | str | Human-readable cell-type name, without additional experimental context.<br>*For example:* `"CD8+ T cells"`, `"Jurkat"`<br>Organism, source class, receptor and assay context are recorded in separate fields. |
| `cellular_system_ontology_term_id` | str | A Cell Ontology (CL) or Cell Line Ontology (CLO) term, written as a compact identifier (CURIE) with a colon separator (`"CL:0000084"`, never `"CL_0000084"`).<br>Use a T-cell term (a descendant of `CL:0000084`) or a T cell line; one name resolves to one term within a dataset. |
| `organism_ontology_term_id` | categorical | Organism from which the screened cells were derived.<br>*One of:* `"NCBITaxon:9606"` (*Homo sapiens*), `"NCBITaxon:10090"` (*Mus musculus*), `"NCBITaxon:10116"` (*Rattus norvegicus*) |
| `cellular_system_class` | categorical | Source category of the cells used in the screen.<br>*One of:* `"primary"` (primary cells isolated from tissue), `"cell_line"` (established cell line), `"iPSC_derived"` (cells differentiated from iPSCs), `"other"` (other source) |
| `cellular_system_replicates_n` | int | Number of donors or biological replicates. |
| `cellular_system_AIRR_class` | categorical | The class of antigen receptor carried by the cells.<br>*One of:* `"TCR"`, `"CAR"`, `"other"` |
| `cellular_system_AIRR_name` | str | Antigen-receptor construct name identifying the receptor, antigen specificity and signalling domain.<br>Use conventional names when available (`"Endogenous TCR"`, `"OT-I"`, `"1G4"`, `"Kymriah"`); an unnamed CAR is named "<antigen>-<costimulation>z", for example `"CD19-28z"`. |
| ***Optional fields*** | | |
| `cellular_system_AIRR_binder` | str | The antigen-binding moiety of the receptor. This is not a closed vocabulary.<br>*For example:* `"Endogenous TCR"`, `"Synthetic TCR"`, `"FMC63 scFv"` |
| `cellular_system_AIRR_signalling` | str | The costimulatory and activation signalling domains of the receptor. This is not a closed vocabulary.<br>*For example:* `"Endogenous TCR Complex"`, `"CD28-CD3Z"`, `"41BB-CD3Z"` |
| `cellular_system_AIRR_antigen` | str | The antigen the receptor recognizes. This is not a closed vocabulary.<br>*For example:* `"Endogenous"`, `"Ovalbumin"`, `"NY-ESO-1"` |
| `cellular_system_tissue_ontology_term_id` | str | An UBERON ontology term identifying the tissue of origin.<br>*For example:* `"UBERON:0002371"`, `"UBERON:0000178"` |
| `cellular_system_isolation_strategy` | str | Description of how cells were isolated prior to library introduction.<br>*For example:* `"FACS sorting on CD3+CD8+"`, `"magnetic bead selection"`, `"Ficoll gradient + negative selection"` |

#### `intervention` | Intervention Metadata

| Field | Type | Definition, permitted values and main rule |
| --- | --- | --- |
| ***Required fields*** | | |

| | | |
|---|---|---|
| `intervention_mode` | categorical | Perturbation modality.<br>*One of:* `"CRISPRn"`, `"CRISPRi"`, `"CRISPRa"`, `"CRISPRoff"`, `"CRISPRon"`, `"overexpression"`, `"knock-in"`, `"RNAi"`, `"other"` |
| `intervention_expected_mrna_effect` | categorical | The effect the intervention is *designed* to have on the target's mRNA level.<br>*One of:* `"up"` (expected increase in target mRNA levels), `"down"` (expected decrease in target mRNA levels), `"none"` (no expected effect on target mRNA levels)<br>Determined by `intervention_mode`; CRISPRn is `"none"`. |
| `intervention_expected_protein_effect` | categorical | The effect the intervention is *designed* to have on the target's protein level or activity.<br>*One of:* `"up"`, `"down"`, `"none"`<br>Determined by `intervention_mode`; CRISPRn is `"down"`. |
| `intervention_delivery_system` | categorical | How the perturbation library or reagent was introduced into cells.<br>*One of:* `"lentiviral"`, `"retroviral"`, `"AAV"`, `"transposon"`, `"electroporation_RNP"`, `"other"` |
| ***Optional fields*** | | |
| `intervention_nuclease_type` | str | The type of nuclease (or catalytically modified effector) used for the perturbation.<br>*For example:* `"SpCas9"`, `"dCas9-KRAB"`, `"dCas9-VPR"` |
| `intervention_library_name` | str | Name of the guide RNA library (e.g., “Brunello”, “GeCKO v2”) |
| `intervention_library_reference` | str | Addgene ID, DOI, or other persistent identifier for the library, if available.<br>*For example:* `"Addgene:73179"` |
| `intervention_library_mode` | categorical | Screen format.<br>*One of:* `"pooled"` (pooled screens), `"arrayed"` (arrayed screens) |
| `intervention_n_guides_per_target` | int | Number of guide RNAs targeting each gene in the library. |
| `intervention_moi` | float | Target multiplicity of infection. |

#### `assay` | Assay Metadata

| Field | Type | Definition, permitted values and main rule |
|---|---|---|
| ***Required fields*** | | |
| `assay_stimulation` | str | Stimulation or activation conditions during phenotype selection or measurement.<br>*For example:* `"anti-CD3/CD28 beads"`, `"ImmunoCult"`, `"PMA/ionomycin"`<br>`"unstimulated"` is used when cells were deliberately left unstimulated. |
| `assay_harvest_timepoint` | str | Elapsed time to harvest or readout, expressed as a duration. The reference event is recorded separately in `assay_harvest_timepoint_reference`.<br>A duration in hours or days, without its reference point. |
| `assay_harvest_timepoint_reference` | categorical | Reference event from which the harvest duration is measured.<br>*One of:* `"library_introduction"`, `"stimulation"`, `"restimulation"`, `"adoptive_transfer"`, `"infection"`, `"tumor_implantation"`, `"isolation"`<br>Required whenever `assay_harvest_timepoint` is populated; use the reference event specified by the source. |
| ***Optional fields*** | | |
| `assay_stimulation_timepoint` | str | Elapsed time to the stated stimulation, measured from the event in `assay_stimulation_timepoint_reference`.<br>Same form as `assay_harvest_timepoint`. |

| | | |
|---|---|---|
| `assay_stimulation_timepoint_reference` | categorical | Reference event from which the stimulation duration is measured.<br>*One of:* `"library_introduction"`, `"stimulation"`, `"restimulation"`, `"adoptive_transfer"`, `"infection"`, `"tumor_implantation"`, `"isolation"`<br>Required whenever `assay_stimulation_timepoint` is populated. |
| `assay_selection_pressure` | str | Description of any *phenotypic* selection pressure or challenge applied during the screen (e.g., co-culture with tumor cells, drug treatment, in vivo transfer).<br>*For example:* `"co-culture with B16 melanoma cells at 1:1 E:T ratio"`, `"adoptive transfer into tumor-bearing mice"`, `"serial restimulation (3 rounds)"`<br>Phenotypic selection only; antibiotic or marker selection of transduced cells belongs in `assay_description`. |
| `assay_selection_pressure_category` | categorical | Selection-pressure category corresponding to `assay_selection_pressure` for filtering and cross-study comparison.<br>*One of:* `"none"`, `"proliferation"`, `"activation"`, `"chronic_stimulation"`, `"cytokine_polarization"`, `"differentiation"`, `"tumor_challenge"`, `"infection"`, `"suppressive_condition"`, `"trafficking"`, `"marker_sorting"`, `"other"`<br>Required whenever `assay_selection_pressure` is populated. |
| `assay_culture_conditions` | str | Culture conditions other than stimulation (e.g., cytokine supplementation, hypoxia, media type).<br>*For example:* `"RPMI + 10% FBS + 100 U/mL IL-2"`, `"5% O2 hypoxia"`, `"TexMACS + IL-7/IL-15"` |
| `assay_description` | str | Free-text description of the assay workflow for cases not fully captured by the structured fields above. |

#### `phenotype` | Phenotypic Readout Metadata

| Field | Type | Definition, permitted values and main rule |
|---|---|---|
| ***Required fields*** | | |
| `phenotype_name` | str | Human-readable name of the phenotype.<br>*For example:* `"IL-2 production"`, `"proliferation"`, `"cytotoxicity"` |
| `phenotype_category` | categorical | Class of the phenotypic readout.<br>*One of:* `"protein_expression"`, `"rna_expression"`, `"proliferation"`, `"trafficking"`, `"persistence"`, `"differentiation"`, `"functional"`, `"viability"`, `"other"` |
| ***Optional fields*** | | |
| `phenotype_method` | categorical | The **measurement technique** used for the readout named in `phenotype_name` and classified by `phenotype_category`. This identifies the instrument or assay that generated the measurements.<br>*One of:* `"guide_sequencing"`, `"flow_cytometry"`, `"scRNA_seq"`, `"proliferation_dye"`, `"cytotoxicity_assay"`, `"cytokine_secretion_assay"`, `"other"`<br>Leave absent when the source does not state the technique. |
| `phenotype_description` | str | Detailed description of the phenotype.<br>*For example:* `"intracellular IFN-gamma staining, %-positive among live CD8+ cells"` |
| `phenotype_direction_convention` | str | Meaning of positive and negative effects for this phenotype.<br>*For example:* `"positive logFC indicates increased proliferation"` |

#### `effect` | Effect Size Metadata

| Field | Type | Definition, permitted values and main rule |
|---|---|---|
| ***Required fields*** | | |
| `effect_logfc` | float | Log2 fold change of the phenotype for perturbation relative to control.<br>The reference is stated in `effect_control_definition`. |
| `effect_pvalue` | float | The $p$ value from the statistical test specified in `effect_statistical_test` |
| `effect_fdr` | float | False discovery rate (adjusted p-value). |
| `effect_control_definition` | str | Description of the control/reference condition for the effect size calculation.<br>*For example:* `"non-targeting guide controls"`, `"untreated cells"`, `"safe-targeting guides"` |
| `effect_statistical_test` | str | Statistical test or method used.<br>*For example:* `"MAGeCK"`, `"DESeq2"`, `"t-test"` |
| ***Optional fields*** | | |
| `effect_standard_error` | float | Standard error of the effect size estimate. |

#### `screen` | Screen Metadata

| Field | Type | Definition, permitted values and main rule |
|---|---|---|
| ***Required fields*** | | |
| `screen_id` | str | Unique identifier for the screen, formed by concatenating a human-readable descriptive slug and a deterministic hex suffix: `{descriptive_slug}_{hex}`.<br>*For example:* `"schmidt2022_crispri_il2_cd4_7acb7db30422"`<br>The suffix is the first 12 characters of the SHA-1 of the DOI and the screen title. |
| `screen_title` | str | Title or brief description of the screen.<br>*For example:* `"Genome-wide CRISPRi screen for regulators of T cell exhaustion"` |
| `screen_publication_doi` | str | DOI of the associated publication, if available. |
| `screen_publication_title` | str | Title of the associated publication. |
| `screen_publication_first_author` | str | Family name of the publication’s first author.<br>*For example:* `"Schmidt"`, `"Datlinger"` |
| `screen_publication_year` | int | Year of publication. |
| `screen_publication_journal` | str | Name of the journal or preprint server.<br>*For example:* `"Nature"`, `"Science"`, `"bioRxiv"` |
| `screen_data_url` | str | The URL the curated effect sizes were actually downloaded from.<br>Required for a curated screen; absent for an uncurated one. |
| `screen_annotation_release` | str | The gene-annotation release used to resolve `target_name` symbols to the `target_id` Ensembl identifiers.<br>*For example:* `"Ensembl 112"`, `"Ensembl 110"`<br>Absent for an uncurated screen. |
| `screen_n_targets` | int | Number of distinct targets perturbed in this screen.<br>At least 10. Absent for an uncurated screen. |
| `screen_n_phenotypes` | int | Number of distinct phenotypic readouts measured in this screen.<br>A readout is one distinct combination of `assay_*` and `phenotype_*` values. Absent for an uncurated screen. |

| | | |
|---|---|---|
| `screen_curation_status` | categorical | Whether this screen's effect-size data have been curated.<br>*One of:* `"curated"`, `"identified_not_curated"` |
| `schema_version` | str | The required schema version is `"0.2.0"`. |
| ***Optional fields*** | | |
| `screen_raw_data_url` | str | URL of the repository containing the original raw counts. |
| `screen_genome_assembly` | str | Genome assembly used for coordinate-based annotations.<br>*For example:* `"GRCh38"`, `"GRCm39"`, `"mRatBN7.2"`<br>Required when any `target_genomic_location` is recorded. |
| `screen_publication_pmid` | str | PubMed identifier of the associated publication.<br>*For example:* `"40993398"` |
| `screen_publication_pmcid` | str | PubMed Central identifier, when the publication is deposited in PMC.<br>*For example:* `"PMC12545207"` |
| `screen_data_object` | str | Repository-relative path to the curated AnnData object holding this screen's effect-size data (see Data Representation).<br>Absent for an uncurated screen. |
| `screen_not_curated_reason` | str | Reason the effect-size data were not curated.<br>*For example:* `"no per-target effect sizes published; only per-guide counts available"`, `"supplementary table not machine-readable"`, `"fewer than 10 targets perturbed (out of scope)"`<br>Required for an uncurated screen; absent otherwise. |

Adapted from `SCHEMA.md` in the released code using `build_schema_table.py`, with explanatory prose edited for clarity. Field identifiers, data types, permitted values and examples are retained. Categorical fields accept only the listed values; detailed curation rules remain defined in `SCHEMA.md`. That file specifies curation scope, the unit of curation and the AnnData representation. Required fields apply to curated screens; fields describing curated data are absent when a screen is identified but not curated.

**Supplementary Table 2 | Agent configuration.**

| Agent and stage | Model | Effort | Call type and tools | Limits |
| --- | --- | --- | --- | --- |
| **Discovery agent** | | | | |
| Query expansion | claude-opus-4-8 | medium | One call, JSON reply, no tools | 50 queries; 200,000 tokens; $1 per run |
| Relevance classifier | claude-haiku-4-5 | n/a | Batches of 30 candidates, JSON reply, no tools | 200 candidates per run |
| **Retrieval agent** | | | | |
| Asset classification | claude-opus-4-8 | medium | One structured call, no tools | Shared: 20 calls per study; 200,000 input and 40,000 output tokens, $10 per run |
| Planner | claude-opus-4-8 | medium | Tool loop, 7 tools (Supplementary Note 1.3) | |
| File description | claude-opus-4-8 | medium | One structured call, no tools | |
| Completeness audit | claude-opus-4-8 | medium | One structured call, no tools | |
| **Extraction agent** | | | | |
| Orchestrator | gpt-5.5 | high | Tool loop, 18 tools (Supplementary Note 1.1) | 200 turns; 64,000 output tokens per turn |
| Inventory sub-agent | gpt-5.5 | medium | One structured call, no tools | 32,000 output tokens |
| Extraction sub-agents | gpt-5.5 | medium | One structured call per schema block and batch of 10 units, no tools; six calls in parallel | 64,000 output tokens |
| Gene-resolution sub-agent | gpt-5.5 | low | Tool loop, 2 tools (Supplementary Note 1.2) | 30 turns; 3 passes; 400 labels shown per pass |

**Supplementary Table 3 | Ablation of screen metadata and external gene evidence: Spearman correlation and hit AUROC.** Full-model rows report mean performance; at $K = 0$, the prediction is the previous-screen average weighted using the original metadata. Other rows report ablated model minus full model, averaged across five runs within each study and then across 31 studies. $^{*}$Benjamini–Hochberg $q < 0.05$ from paired Wilcoxon signed-rank tests across studies, adjusted over the 40 tests in this table. Gene evidence does not contribute at $K = 0$, so those ablations have no $K = 0$ rows. Design and results are described in Supplementary Note 4.

| **Task, $K$** | **Spearman** | **Hit AUROC** |
| --- | ---: | ---: |
| *Full model* | | |
| Task 2, $K = 0$ | 0.230 | 0.731 |
| Task 2, $K = 10$ | 0.255 | 0.766 |
| Task 2, $K = 50$ | 0.342 | 0.810 |
| Task 3, $K = 0$ | 0.153 | 0.685 |
| Task 3, $K = 10$ | 0.164 | 0.729 |
| Task 3, $K = 50$ | 0.202 | 0.760 |
| *Screen metadata removed* | | |
| Task 2, $K = 0$ | $-0.082^{*}$ | $-0.049^{*}$ |
| Task 2, $K = 10$ | $-0.070^{*}$ | $-0.017$ |
| Task 2, $K = 50$ | $-0.035^{*}$ | $-0.012^{*}$ |
| Task 3, $K = 0$ | $-0.025^{*}$ | $-0.015^{*}$ |
| Task 3, $K = 10$ | $-0.022^{*}$ | $+0.005$ |
| Task 3, $K = 50$ | $-0.004$ | $+0.001$ |
| *Screen metadata shuffled* | | |
| Task 2, $K = 0$ | $-0.095^{*}$ | $-0.073^{*}$ |
| Task 2, $K = 10$ | $-0.068^{*}$ | $-0.032^{*}$ |
| Task 2, $K = 50$ | $-0.035^{*}$ | $-0.014^{*}$ |
| Task 3, $K = 0$ | $-0.055^{*}$ | $-0.051^{*}$ |
| Task 3, $K = 10$ | $-0.038^{*}$ | $-0.016^{*}$ |
| Task 3, $K = 50$ | $-0.013^{*}$ | $-0.002$ |
| *External gene evidence removed* | | |
| Task 2, $K = 10$ | $+0.000$ | $+0.003$ |
| Task 2, $K = 50$ | $-0.003$ | $-0.002$ |
| Task 3, $K = 10$ | $-0.005^{*}$ | $-0.006$ |
| Task 3, $K = 50$ | $-0.005$ | $-0.007$ |
| *External gene evidence shuffled* | | |
| Task 2, $K = 10$ | $+0.003$ | $-0.006$ |
| Task 2, $K = 50$ | $-0.005$ | $-0.008$ |
| Task 3, $K = 10$ | $-0.007^{*}$ | $-0.009$ |
| Task 3, $K = 50$ | $-0.008^{*}$ | $-0.011$ |

**Supplementary Table 4 | Studies in the database.**

| Study | Journal | DOI | Organism | Perturbation | Screens | Targets | Effects |
|---|---|---|---|---|---:|---:|---:|
| **Studies with gene-level effect data** | | | | | | | |
| Arce 2025 | Nature | 10.1038/s41586-024-08314-y | human | CRISPRn | 2 | 1,348 | 4,044 |
| Belk 2022 | Cancer Cell | 10.1016/j.ccell.2022.06.001 | mouse | CRISPRn | 4 | 17,323 | 19,529 |
| Blaeschke 2023 | Cell | 10.1016/j.cell.2023.08.013 | human | knock-in | 16 | 100 | 3,000 |
| Carnevale 2022 | Nature | 10.1038/s41586-022-05126-w | human | CRISPRn | 3 | 18,935 | 104,464 |
| Chen 2025 | Nature | 10.1038/s41586-025-08795-5 | human | CRISPRn | 1 | 18,918 | 18,918 |
| Cortez 2020 | Nature | 10.1038/s41586-020-2246-4 | mouse | CRISPRn | 1 | 489 | 489 |
| Curtis 2024 | bioRxiv | 10.1101/2024.03.16.583115 | human | CRISPRa | 2 | 18,733 | 56,194 |
| Datlinger 2025 | Nature | 10.1038/s41586-025-09507-9 | human | CRISPRn | 4 | 18,038 | 162,432 |
| Freimer 2022 | Nat. Genet. | 10.1038/s41588-022-01106-y | human | CRISPRn | 1 | 1,348 | 4,044 |
| Freitas 2022 | Science | 10.1126/science.abn5647 | human | CRISPRn | 1 | 19,273 | 38,546 |
| Fu 2021 | Nature | 10.1038/s41586-021-03692-z | mouse | CRISPRn | 1 | 3,015 | 9,045 |
| Fumagalli 2026 | Mol. Ther. | 10.1016/j.ymthe.2026.04.009 | human | CRISPRn | 5 | 54 | 810 |
| Gurusamy 2020 | Cancer Cell | 10.1016/j.ccell.2020.05.004 | mouse | CRISPRn | 1 | 27 | 27 |
| Henriksson 2019 | Cell | 10.1016/j.cell.2018.11.044 | mouse | CRISPRn | 3 | 18,093 | 87,290 |
| Hong 2023 | Nat. Immunol. | 10.1038/s41590-023-01498-x | mouse | CRISPRn | 1 | 1,317 | 2,634 |
| Huang 2021 | Cell | 10.1016/j.cell.2021.02.021 | mouse | CRISPRn | 1 | 3,016 | 6,032 |
| Johansen 2022 | Sci. Signal. | 10.1126/scisignal.abl9169 | mouse | CRISPRn | 1 | 570 | 1,138 |
| Kendirli 2023 | Nat. Neurosci. | 10.1038/s41593-023-01432-2 | rat | CRISPRn | 2 | 18,776 | 104,467 |
| Knudsen 2025 | Nature | 10.1038/s41586-025-09489-8 | human | CRISPRn | 2 | 135 | 810 |
| Kumar 2021 | Cancer Discov. | 10.1158/2159-8290.CD-20-1144 | mouse | CRISPRn | 4 | 426 | 457 |
| LaFleur 2019 | Nat. Commun. | 10.1038/s41467-019-09656-2 | mouse | CRISPRn | 1 | 20 | 20 |
| Legut 2022 | Nature | 10.1038/s41586-022-04494-7 | human | overexpression | 4 | 11,601 | 11,799 |
| Lin 2024 | Cancer Cell | 10.1016/j.ccell.2024.02.006 | mouse | CRISPRn | 1 | 19,549 | 58,600 |
| Liu 2026 | Nature | 10.1038/s41586-026-10906-9 | human | CRISPRn | 1 | 19,112 | 76,448 |
| Long 2021 | Nature | 10.1038/s41586-021-04109-7 | mouse | CRISPRn | 2 | 19,547 | 39,930 |
| Loo 2020 | Immunity | 10.1016/j.immuni.2020.06.011 | mouse | CRISPRn | 1 | 19,262 | 38,027 |
| McCutcheon 2023 | Nat. Genet. | 10.1038/s41588-023-01554-0 | human | CRISPRn, CRISPRi, CRISPRa | 4 | 1,618 | 3,464 |
| Rathore 2026 | Cell | 10.1016/j.cell.2026.03.046 | human | CRISPRn, CRISPRa | 2 | 127 | 132 |
| Schlabach 2023 | J. Clin. Invest. | 10.1172/JCI163096 | human, mouse | CRISPRn | 3 | 6,312 | 7,509 |
| Schmidt 2022 | Science | 10.1126/science.abj4008 | human | CRISPRi, CRISPRa | 5 | 18,914 | 131,032 |
| Shifrut 2018 | Cell | 10.1016/j.cell.2018.10.024 | human | CRISPRn | 2 | 18,925 | 56,721 |
| Szeto 2022 | Nat. Immunol. | 10.1038/s41590-022-01378-w | mouse | CRISPRn | 1 | 1,003 | 1,003 |
| Ting 2018 | Nat. Methods | 10.1038/s41592-018-0149-1 | human | CRISPRn | 1 | 2,585 | 10,340 |
| Umhoefer 2026 | Immunity | 10.1016/j.immuni.2025.10.020 | human | CRISPRn | 2 | 1,346 | 2,692 |
| Wang 2021 | Cancer Discov. | 10.1158/2159-8290.CD-20-1243 | human | CRISPRn | 2 | 18,729 | 112,350 |
| Wei 2019 | Nature | 10.1038/s41586-019-1821-z | mouse | CRISPRn | 2 | 19,602 | 22,530 |

*Supplementary Table 4, continued*

| Study | Journal | DOI | Organism | Perturbation | Screens | Targets | Effects |
|---|---|---|---|---|---|---|---|
| Ye 2019 | Nat. Biotechnol. | 10.1038/s41587-019-0246-4 | mouse | CRISPRn | 1 | 1,654 | 1,654 |
| Zhao 2021 | Cell Rep. | 10.1016/j.celrep.2021.110083 | mouse | CRISPRn | 2 | 19,527 | 39,052 |
| **Studies catalogued without effect data** | | | | | | | |
| | | | | | | **Reason** | |
| Chung 2026 | Nature | 10.1038/s41586-025-09989-7 | mouse | CRISPRn | 2 | Per-gene statistics published in a stacked four-readout layout that could not be stored per gene. | |
| Dai 2023 | Nat. Biotechnol. | 10.1038/s41587-022-01639-x | human | CRISPRn | 4 | Enrichment published per crRNA; per-gene values require aggregation and have not been curated. | |
| Dong 2019 | Cell | 10.1016/j.cell.2019.07.044 | mouse | CRISPRn | 2 | Only guide-level counts published; gene-level rankings shown in figures only. | |
| Garcia 2024 | Nature | 10.1038/s41586-024-07018-7 | human | overexpression | 3 | Perturbations are synthetic constructs (mutant alleles, gene fusions), not gene targets. | |
| Goodman 2022 | Sci. Transl. Med. | 10.1126/scitranslmed.abm1463 | human | overexpression | 2 | Perturbations are synthetic CAR signaling-domain constructs, not gene targets. | |
| Gordon 2022 | Nat. Biomed. Eng. | 10.1038/s41551-022-00896-0 | human | overexpression | 1 | Perturbations are synthetic CAR signaling-domain combinations, not gene targets. | |
| Shang 2018 | Proc. Natl Acad. Sci. USA | 10.1073/pnas.1801340115 | human | CRISPRn | 1 | Only gene ranks published; no effect sizes. | |
| Sutra Del Galy 2021 | Sci. Immunol. | 10.1126/sciimmunol.abe8219 | mouse | CRISPRn | 1 | Genome-wide statistics shown in a figure only; raw reads deposited (SRA). | |
| Ye 2022 | Cell Metab. | 10.1016/j.cmet.2022.02.009 | mouse | CRISPRa | 1 | Only guide-level effect sizes published; no per-gene statistics. | |
| Zhou 2023 | Nature | 10.1038/s41586-023-06733-x | mouse | CRISPRn | 1 | Per-gene effect sizes not in the retrieved files (separate archive and GEO). | |

**Supplementary Table 5 | Hyperparameters of the released FuncMap model.**

| Hyperparameter | Values searched | Released model |
| --- | --- | --- |
| **Selected by search** | | |
| Width of the screen-text projection / H-module embeddings ($d_t$ / $d_{\text{col}}$) | 64 / 128; 256 / 256 | 64 / 128 |
| Hidden width of the gene-evidence encoders | 256; 1,024 | 1,024 |
| Dropout in the H module | 0.1; 0.3 | 0.1 |
| Gene-evidence source dropout (training) | 0.1; 0.3 | 0.3 |
| Weight decay, H module | 0.01; 0.1 | 0.1 |
| LoRA rank | 8; 32 | 8 |
| Peak learning rate, LoRA adapters | $1 \times 10^{-4}$; $3 \times 10^{-4}$ | $3 \times 10^{-4}$ |
| Peak learning rate, H module | $3 \times 10^{-4}$; $1 \times 10^{-3}$ | $3 \times 10^{-4}$ |
| Revealed genes $K$ per training episode | 10, 50, 200 or 1,000, equally likely; 50, 200 or 1,000, with 200 twice as likely | 10, 50, 200 or 1,000, equally likely |
| Training steps | evaluated every 250 steps up to 2,000 | 250 |
| **Fixed** | | |
| Base model | NVIDIA Kumo Tabular (large), pretrained weights frozen; LoRA on every attention projection (query-key-value and output) of the regression model | |
| LoRA scaling $\alpha$ | 16 | |
| Weight decay, LoRA adapters | 0 | |
| Optimizer | AdamW; gradient clipping at global norm 1.0; bfloat16 mixed precision | |
| Training loss | Pinball (quantile) loss averaged over 999 quantile levels (0.001–0.999) | |
| Prior-screen weighting | Softmax over previous screens of (cosine metadata similarity)/0.1 + $\beta \times$ (shrunken correlation on the revealed genes); $\beta = 0$ at $K = 10$ and 2 at $K \geq 50$, in training and inference | |
| Learning-rate schedule | Linear warm-up over 200 steps, then cosine decay to $0.1\times$ the peak over a 2,000-step schedule | |
| Training episode | One screen drawn uniformly; $K$ revealed genes and up to 512 query genes; effects standardized on the revealed genes | |
| Search | 16-configuration two-level fractional factorial ($2^{9-5}$), 300 steps each; the 6 best continued for up to 2,000 steps, with early stopping after 6 evaluations without improvement (from step 500) | |
| Selection rule | Highest Spearman correlation on held-back training studies among checkpoints whose hit AUROC is within 0.005 of the untrained model | |
| Final training | All 33 studies of the model tables, selected configuration and schedule, stopped at step 250; seed 0 | |

### Supplementary Figures

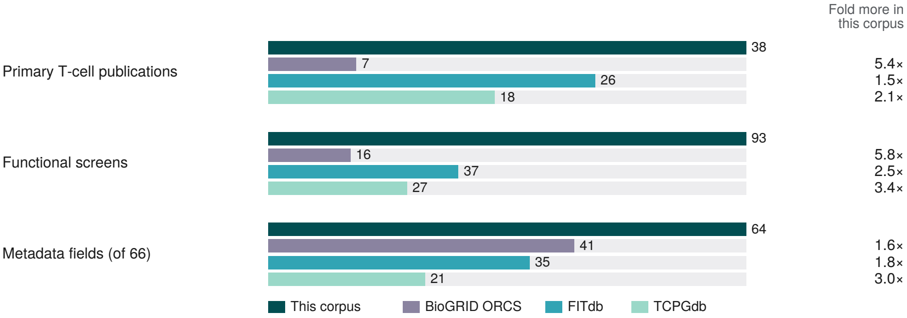


**Supplementary Figure 1 | Comparison of this corpus with BioGRID ORCS, FITdb and TCPGdb.** This corpus contains 1.5–5.4 times more primary T-cell publications, 2.5–5.8 times more functional screens and 1.6–3.0 times more metadata fields than each of the three resources. Bars are normalized to this corpus within each measure; numbers at the right give the fold difference. Screens were counted in every resource with the schema definition of a screen (Methods): one perturbation library applied to one cellular system with one intervention method. Entries that split or pool screens differently were converted to this unit, and single-cell Perturb-seq and non-T-cell screens were excluded. Metadata fields are the 66 fields of the schema (Supplementary Table 1), credited when their information could be read for at least one T-cell screen from any part of the resource. Where BioGRID ORCS or FITdb distributes gene-level values for a screen in this corpus, the values agree (Spearman $\rho \geq 0.9999$; 24 of 25 ORCS screens in shared publications, the 25th not being in this corpus, and the authors’ tables in FITdb for five studies). BioGRID ORCS, version 2.0.18.

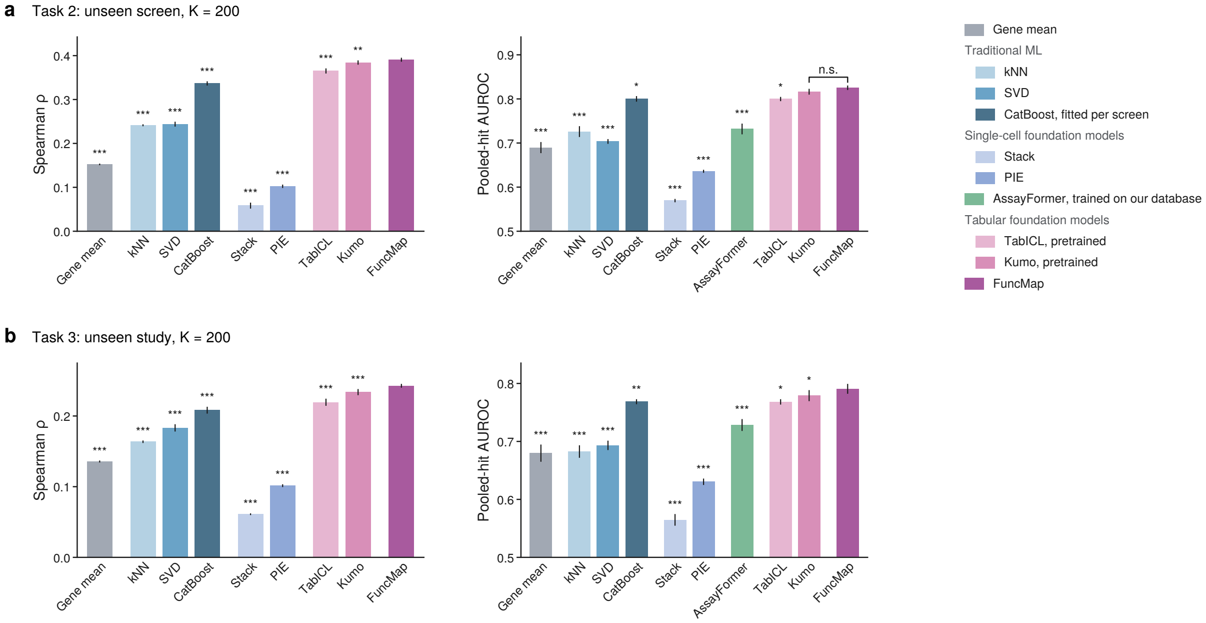


**Supplementary Figure 2 | Figure 4 results with 200 revealed genes per screen.** Performance with $K = 200$ revealed genes for Task 2 (unseen screen; **a**) and Task 3 (unseen study; **b**). Left panels show Spearman correlation for signed effects; right panels show pooled-hit area under the receiver operating characteristic curve (AUROC). Bars show the mean across five runs, with studies weighted equally within each run. Black lines show the standard deviation (s.d.) across the five runs. Spearman axes begin at 0, and AUROC axes begin at 0.5 (chance). Colors, stars and statistical testing follow Fig. 4, including Benjamini–Hochberg adjustment across the same 111 contrasts. FuncMap outperforms the best baseline with statistical significance in three of the four panels; the exception is pooled-hit AUROC in Task 2, where the difference from Kumo is not significant ($q = 0.064$).

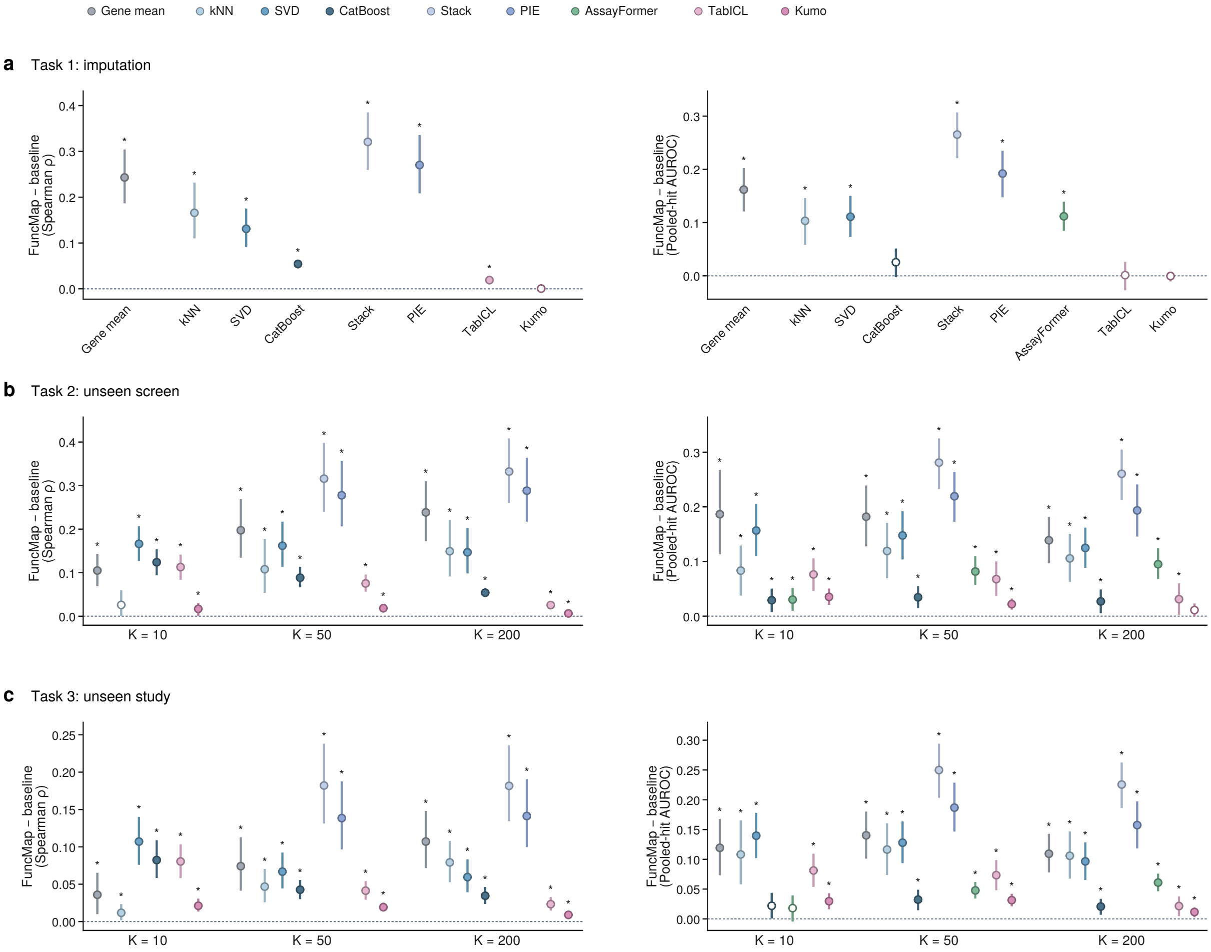


**Supplementary Figure 3 | Paired comparison of FuncMap with each baseline.** Differences are FuncMap minus baseline for Spearman correlation (left) and pooled-hit AUROC (right). Panels show Task 1 (**a**), Task 2 (**b**) and Task 3 (**c**). For each study, paired differences were averaged across five runs; markers show the mean across studies. Lines show 95% bootstrap intervals across studies, with $n = 27–31$ studies per comparison. Filled markers indicate $q < 0.05$ from paired sign-flip tests with Benjamini–Hochberg adjustment across all 111 contrasts. Stars indicate statistically significant advantages for FuncMap, observed in 103 of 111 comparisons; FuncMap is never significantly worse than a baseline. The dashed line marks zero difference; colors are as in Fig. 4.

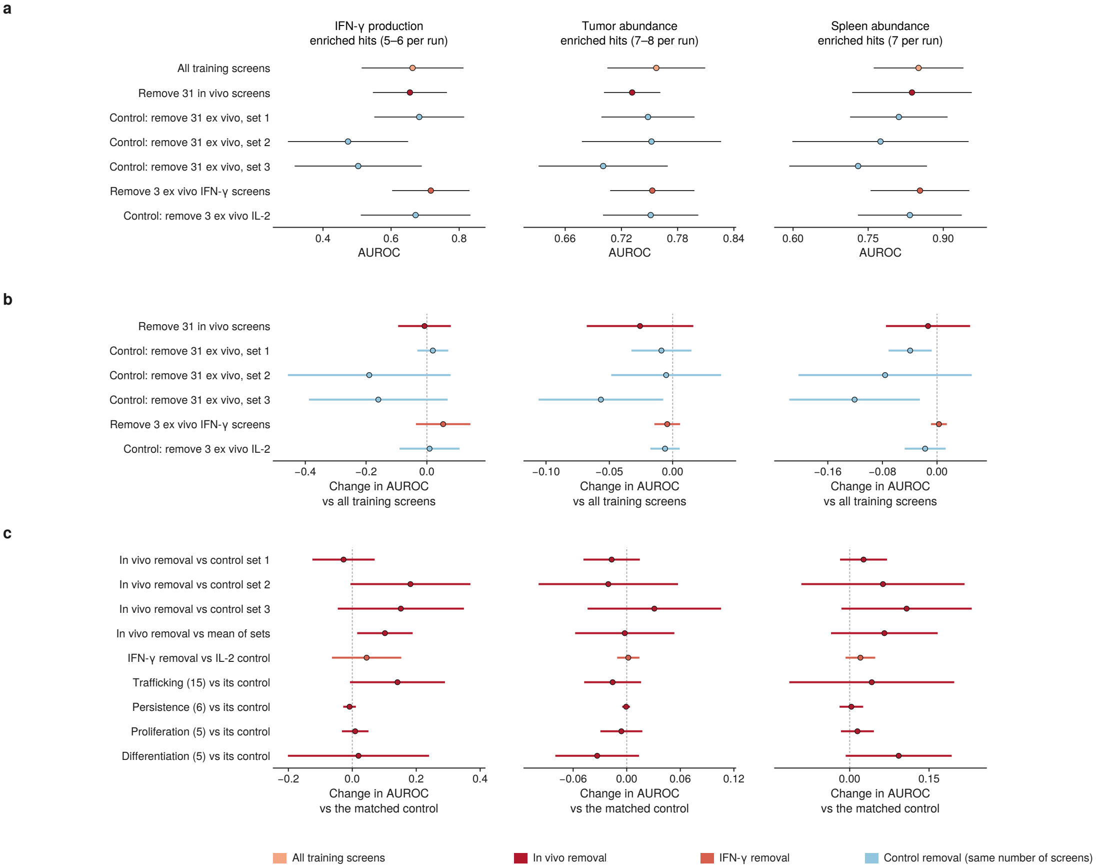


**Supplementary Figure 4 | Removing in vivo screens, individual in vivo phenotype categories, or ex vivo IFN-$\gamma$ screens from training.** FuncMap was retrained without one set of screens and evaluated as in Fig. 6 (Liu 2026 held out as an unseen study, five runs). Each set of 200 revealed genes included 10 previously identified enriched hits from other loss-of-function screens in our database and 190 randomly selected genes. Removals (red and orange) were the 31 in vivo screens from other studies; the three ex vivo interferon-$\gamma$ (IFN-$\gamma$) screens of Schmidt 2022, the only other IFN-$\gamma$ screens in the corpus; and, in **c** only, each in vivo phenotype category on its own (trafficking, 15 screens; persistence, 6; proliferation, 5; differentiation, 5). Each removal is paired with a control removal of ex vivo CRISPR knockout screens matched on screen count and total measurements (blue): three independently drawn sets for the in vivo removal, the three Schmidt 2022 interleukin-2 (IL-2) screens for the IFN-$\gamma$ removal, and one set per category. **a**, Enriched-hit AUROC of each model (mean $\pm$ s.d. across runs), with hits defined as in Fig. 6. **b**, Change relative to training on all screens. **c**, Change relative to the matched control, which holds training-set size fixed; “mean of sets” uses the average of control sets 1–3. Dots and lines show the mean and 95% interval of run-paired differences. No comparison reached Benjamini–Hochberg $q < 0.05$ (smallest $q = 0.20$ in **b** and 0.35 in **c**).

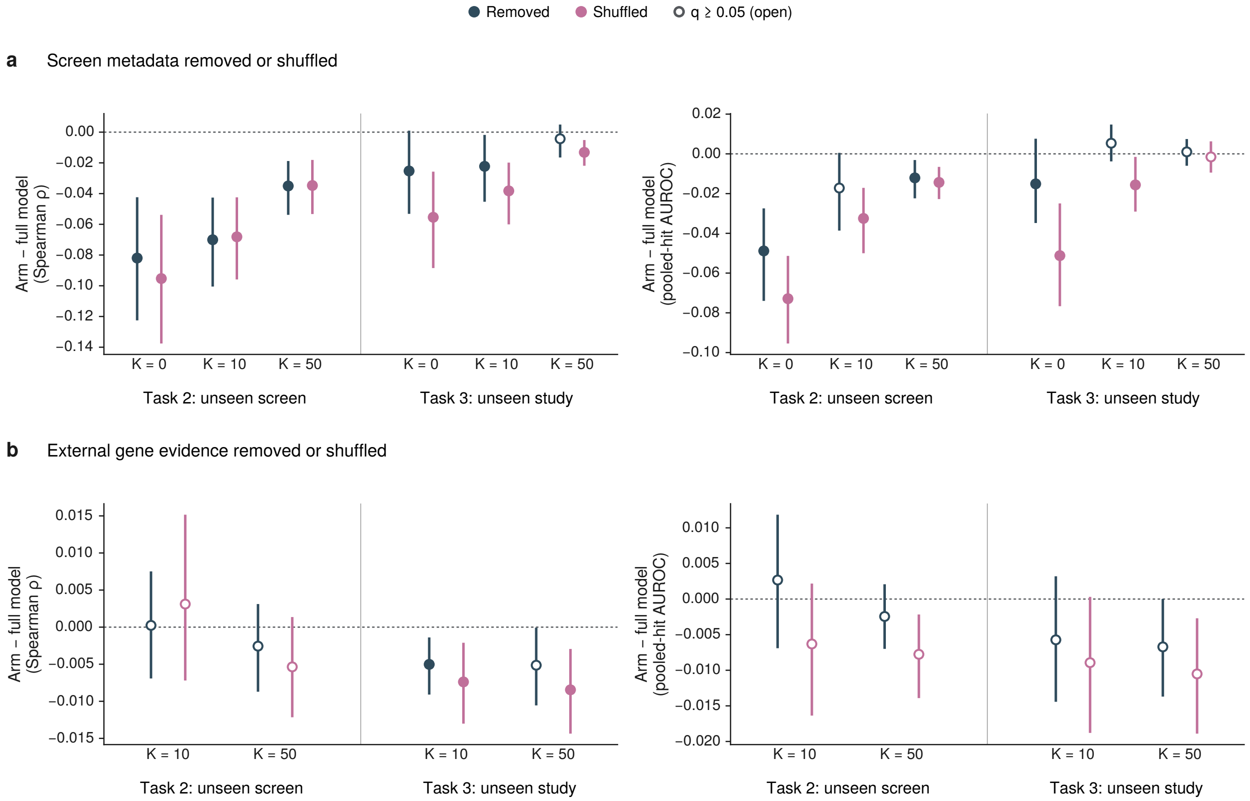


**Supplementary Figure 5 | Contributions of screen metadata and external gene evidence to FuncMap performance.** FuncMap was retrained after removing or shuffling screen metadata (**a**) or external gene evidence (**b**). Differences are ablated model minus full model for Task 2 (unseen screen) and Task 3 (unseen study). Left panels show Spearman correlation for signed effects; right panels show pooled-hit AUROC using each model’s own hit score. $K$ denotes the number of revealed genes per screen. At $K = 0$, the reference prediction is an average of previous screens weighted by their similarity under the original metadata. Per-study differences were averaged across five runs; markers show the mean across 31 studies. Lines show 95% bootstrap intervals across studies; filled markers indicate Benjamini–Hochberg $q < 0.05$. Paired Wilcoxon signed-rank tests were adjusted across the 40 comparisons in Supplementary Table 3. The vertical-axis ranges in **b** are approximately one-tenth those in **a**. Numerical results appear in Supplementary Table 3; the design is described in Supplementary Note 4.

### Supplementary Note 1 | Tools and data services

T cell Curator uses three agents in sequence to discover studies, retrieve their files and extract screen data. This note describes the tools available to the language models and the data services called by deterministic code. Here, deterministic code means software that performs the specified operation without a language-model decision. Tool names follow the released code; the agent configuration appears in Supplementary Table 2. Each tool definition contains a name, a description and a JSON Schema specifying its arguments. The descriptions below summarize these definitions for readers of the supplement.

#### 1.1 Extraction agent: orchestrator tools

##### curator.brain: extraction orchestrator tools

The orchestrator identifies a study’s screens and readouts and locates their per-target results in the supplementary tables. In the configuration used for all reported runs, the orchestrator declares the source columns, and deterministic code copies their values into the database.

**Input data.** The system prompt contains the full manuscript and metadata schema (`SCHEMA.md`, version 0.2.0). Manuscript input is Markdown, plain text or text converted from a PDF. The schema specifies seven metadata blocks, their required and optional fields, and permitted values. Supplementary tables remain on disk in `.xlsx`, `.xls`, `.csv` or `.tsv` format. Queries use an in-process DuckDB engine with external file access disabled; each query accesses only the specified sheet.

**Tools (18):**

**`inventory_screens`**

Calls a sub-agent to list every screen, readout and condition described in the manuscript. Each item includes its scope status, the reason, an evidence quote and the location of its per-target results. The orchestrator uses this inventory when declaring screens and checking completeness.

**`list_sources`**

Lists the source files provided for the study and their sizes.

**`read_manuscript`**

Directs the model to the full manuscript already included in its system prompt.

**`run_triage`**

Returns each supplementary sheet’s name, row count, column count and first stored row. The orchestrator uses this information to identify sheets containing per-target effect data and select the primary sheet.

**`sheet_index`**

Returns sheet names, dimensions and first stored rows for one file.

**`read_table`**

Returns a sheet verbatim if it fits within the token budget, which defaults to 8,000 tokens. Otherwise, it returns a structural summary computed from all rows, including every column. For columns with few distinct values, the summary lists those values, their combinations and the corresponding row counts. The response states whether it contains the full table or a summary.

**`read_rows`**

Returns rows at a specified offset and limit, together with the total row count and next offset. The default limit is 50 rows; the maximum is 500 per call.

**`query_table`**

Runs read-only SQL in the DuckDB dialect over all rows of one sheet, registered as table `t`. Queries count, group or check records, such as the distinct targets in an experimental arm. Responses contain at most 200 rows and report the full result size.

**`set_table_header`**

Specifies the header row when a sheet begins with a title or note. All subsequent reads and database mappings use this header offset for that sheet.

**`declare_screens`**

Defines the study’s screens and readouts and specifies the source of each readout’s values. The declaration includes the file, sheet, target column, row filter, row grain (what each row represents) and `effect_columns` mappings. Each mapping links a schema effect field to a source column. It can be a column name or a structured specification containing `source`, `value` and `join` entries. The `source` identifies another file or sheet; `value` specifies a `column` or `choose_by_sign` operation. Optional `pow10` or `neg_pow10` transforms convert values stored on a logarithmic scale. Screens without curatable per-target results are declared with `data: "none"` and a reason. Inventory exclusions are recorded in `excluded_inventory` using the permitted categories. The tool executes every mapping and reports matched rows, rows per target and inventory coverage.

**`check_mappings`**

Checks that every referenced file, sheet and column exists and that each mapping operation is supported. For joins, it also checks the keys and declared cardinality (the permitted number of matches). It reports mappings that cannot execute and the number of affected output rows.

**`curate_all`**

Calls extraction sub-agents for all declared screens that still require curation, with one batched call per schema block. Screens whose curation was retained after re-declaration are skipped. The response reports the coverage of required fields in each block.

**`curate_screen`**

Calls extraction sub-agents to curate the blocks of one declared screen.

**`check_must_fields`**

Lists empty required fields across screens and readouts, with the extraction sub-agent’s reason for each gap. This check uses deterministic code and makes no model call.

**`recurate_block`**

Repeats extraction for one block of one screen, using guidance from the orchestrator.

**`resolve_targets`**

Maps target labels to Ensembl gene identifiers for each screen’s curated organism. Unresolved labels pass to the gene-resolution sub-agent (Supplementary Note 1.2).

**`build_database`**

Builds the database from the declarations and curated blocks, then checks effect values against source rows (Algorithm 5). Both operations use deterministic code without further model calls.

**`finish`**

Ends the run with a summary of curated data and remaining uncertainties. The tool rejects requests if required-field gaps are unexplained, in-scope inventory items are unaccounted for, or the latest build is incomplete.

#### 1.2 Extraction agent: gene-resolution tools

##### curator.agents.resolve: gene-resolution tools

The gene-resolution sub-agent receives labels that automatic lookup could not map to a single gene in the curated organism. It classifies them as aliases, gene combinations, controls, non-gene units or unknown labels. It also determines whether the screen perturbs genes within the schema's scope.

**Data service.** The sub-agent queries mygene.info for human, mouse or rat genes using official symbols, aliases and retired symbols. Results are restricted to the organism's Ensembl prefix (`ENSG`, `ENSMUSG` or `ENSRNOG`) and cached on disk. Each screen records the Ensembl release used for annotation and identifier resolution.

**Tools (2):**

**`lookup_symbols`**

Queries symbols for the screen's organism and returns matched Ensembl identifiers and canonical symbols. Unresolved and ambiguous symbols are reported separately from successful gene matches.

**`submit_resolution`**

Submits label classifications with rationales, canonical symbols for aliases, and ordered member symbols for combinations. It also submits a screen-level verdict, `curatable` or `not_a_gene_screen`. Proposed gene mappings are checked against the identifier service before acceptance.

#### 1.3 Retrieval agent: planner tools

##### retrieval_agent.assets.llm: retrieval planner tools

The retrieval planner runs when the deterministic pipeline leaves files missing, a download fails validation, or the publisher is absent from the registry. It uses the following tools to locate and retrieve the manuscript, supplements and deposited data. A downloaded file enters the inventory only after its contents pass validation.

**Data sources.** The planner accesses public HTTPS resources using a declared User-Agent, without login cookies or an institutional proxy. Validation checks file signatures and detects login, paywall and bot-challenge pages. Supported repository interfaces include Zenodo, Figshare, NCBI GEO and SRA, and the European Nucleotide Archive (ENA).

**Tools (7):**

**`head_url`**

Checks a URL's availability and content type using HTTP HEAD, with a ranged GET request as fallback.

**`fetch_file`**

Downloads a resource and validates its contents before adding it to the inventory. A `validated=false` response indicates an invalid download, such as a login page returned instead of the requested file.

**`query_pmc_oa_package`**

Uses the NCBI Open Access service to locate the PubMed Central (PMC) package for a PMCID.

**`harvest_landing_page`**

Extracts candidate PDF, supplementary-file and data links from an article or repository landing page.

**`read_source`**

Returns cleaned text from a landing page, JATS XML file or data-availability page to help locate deposited files.

**`mine_accessions_in_text`**

Extracts repository accessions and URLs from text and returns structured targets with repository links. Supported sources include GEO, SRA, BioProject, ENA, ArrayExpress, EGA, PRIDE, Zenodo, Figshare, Dryad and GitHub.

**`query_repo_api`**

Resolves deposit identifiers or accessions to file URLs through the Zenodo, Figshare, GEO, SRA or ENA interface.

**Disabled tool.** The code defines `run_python`, but the configuration disables it; the planner has no code-execution tool.

#### 1.4 Retrieval agent: data services

##### retrieval_agent: deterministic data services

The deterministic pipeline resolves study identifiers, lists associated files, downloads them with checksums and converts PDFs to structured text. Code calls these services according to predefined rules, without model-based selection.

**Services (14):**

**`NCBI ID Converter`**

Maps among digital object identifiers (DOIs), PubMed identifiers (PMIDs) and PMC identifiers (PMCIDs).

**`Europe PMC REST`**

Returns article metadata, full-text links, open-access status, licenses and linked accessions, plus full-text JATS XML when available.

**`Crossref REST`**

Returns a DOI’s landing-page URL, publisher, license and relationships to preprints.

**`NCBI E-utilities`**

Links PubMed records to GEO, SRA, BioProject and BioSample records.

**`PMC Open Access service`**

Returns the Open Access package location associated with a PMC identifier.

**`Publisher registry`**

Derives supplementary-file URLs from article identifiers using rules for nine publishers. It accesses openly served files, including Elsevier and Springer Nature content servers.

**`Landing-page harvest`**

Extracts structured metadata (`citation_*` tags and JSON-LD) and file links from article landing pages.

**`Unpaywall and OpenAlex`**

Finds open-access article locations; Unpaywall is skipped if no contact address is configured.

**`Accession miner`**

Extracts repository accessions and URLs from article text using regular expressions. The retrieval planner can also call this same accession-mining component directly.

**`NCBI GEO`**

Retrieves Series records and supplementary archives and expands Series records into sample-level file lists.

**`NCBI SRA, BioProject, BioSample; ENA`**

Retrieves accession records and run-level file lists associated with a project.

**`Zenodo API`**

Lists deposited files and downloads those below the configured per-file size limit. Files above this limit are recorded as pointers rather than downloaded.

**`Docling`**

Converts PDFs to Markdown and structured JSON, including figure images, exported tables and detected captions. Conversion runs locally on CPUs using the retrieved PDF files as input.

**`Licensing rules`**

Assigns access status and reuse permissions from each file’s source and stated license.

#### 1.5 Discovery agent: data services

##### discovery_agent.sources: deterministic literature search

A language model expands search queries and can optionally classify candidate studies for relevance. Deterministic code searches PubMed, Europe PMC and OpenAlex in every run. Responses are cached, and queries and decisions are recorded in an append-only log.

**Query structure.** Each query joins concept clauses with AND and joins synonyms within a clause with OR. Code translates this structure into the search syntax required by each service.

**Services (3):**

**`PubMed (NCBI E-utilities)`**

Searches all fields using `esearch` and `efetch`, with 100 records per page and at most 500 records per query. Without an API key, requests are limited to approximately three per second.

**`Europe PMC REST`**

Searches titles and abstracts (`TITLE_ABS`), returning 100 records per page.

**`OpenAlex`**

Returns one page of relevance-ranked search results, with at most 200 records per query.

**Other adapters.** The arXiv adapter supports exact-title lookup and is not used in discovery runs. Adapters for bioRxiv, GEO and Semantic Scholar are unimplemented stubs and remain disabled.

#### 1.6 Extraction agent: deterministic components

##### curator: deterministic extraction components

Language models decide what to extract and how to map it to the schema. The following components execute those decisions without making further language-model calls.

**Components (6):**

**`Schema parser`**

Reads the seven blocks of `SCHEMA.md`, including required fields, optional fields and permitted values. This parsed schema supplies the field names and vocabularies used in prompts.

**`Table reader`**

Reads workbooks and delimited files and measures their size in tokens. It returns either the full table or a structural summary and reports unparseable rows.

**`Mapping executor`**

Checks mappings against the source sheets before generating rows, then returns one validated value column per mapping. Column names must match exactly; free-text rules and approximate names are not interpreted.

**`Gene lookup`**

Resolves complete target labels to Ensembl identifiers for the curated organism and filters by species-specific prefix. This component does not split labels at punctuation during automatic lookup.

**`Database build`**

Writes the seven block tables to DuckDB and Parquet using `screen_id`, `target_id` and `readout` as keys. It then computes derived fields, including hashed identifiers, counts, expected intervention effects and the annotation release.

**`Provenance verifier`**

Checks each stored effect value against source rows carrying that target's label. Eligible rows come from the readout's declared sheet and filter or a declared joined table. The verifier reads the sources and database independently of the build code.

### Supplementary Note 2 | Multi-agent orchestration and execution algorithms

Algorithms 1–5 describe the workflow and the extraction configuration used for all reported runs. Functions prefixed with LLM_ are language-model decisions based on the relevant prompt (Supplementary Note 3) and context. All other functions execute predefined operations without a language-model decision.

**Algorithm 1:** T cell Curator pipeline

**Input:** Search configuration $C$ (concept vocabularies, query plan, relevance rules), schema $\mathcal{S}$<br>
**Output:** Corpus database $\mathcal{D}$<br>
`/* Phase 1: Discovery */`<br>
$Cand \leftarrow \textsc{Discover}(C)$ `// Algorithm 2`<br>
$E \leftarrow \textsc{EligibilityReview}(Cand)$ `// human curator`<br>
`/* Phase 2: Retrieval and extraction, one study at a time */`<br>
**for** *each study* $s \in E$ **in parallel do**
- $M_s \leftarrow \textsc{Retrieve}(s)$ `// Algorithm 3`
- $(m_s, T_s) \leftarrow \textsc{Stage}(M_s)$ `// one manuscript, one folder of tables`
- $(D_s, status_s) \leftarrow \textsc{Extract}(m_s, T_s, \mathcal{S})$ `// Algorithm 4`

`/* Phase 3: Corpus assembly */`<br>
$\mathcal{D} \leftarrow \bigcup_s \{D_s : status_s = \text{finished and verified}\}$<br>
$\textsc{AuditCorpus}(\mathcal{D}, \mathcal{S})$ `// schema conformance report`<br>
**return** $\mathcal{D}$

**Notation.** EligibilityReview requires a human curator to select eligible studies from the discovery agent’s ranked candidates. $M_s$ is study $s$’s retrieval manifest, listing files, sources, checksums, access status, licenses and remaining gaps. Stage places the manuscript and supplementary tables in one folder per study. If the full text cannot be retrieved openly, the curator supplies the PDF at this stage. Studies are processed independently and can run in parallel as array jobs. A study enters the corpus after extraction finishes, the declared screens are built and the provenance check passes (exit code 0). AuditCorpus reports schema violations and other issues requiring attention without changing stored values.

**Algorithm 2:** Discovery agent

**Input:** Concept anchors, query families, sources {PubMed, Europe PMC, OpenAlex}<br>
**Output:** Ranked candidate registry<br>
$Q \leftarrow \textsc{PlanQueries}() \cup \textsc{LLM\_ExpandQueries}()$ `// deterministic plan, then generated queries`<br>
$R \leftarrow \textsc{Search}(Q)$ over all three sources `// cached, rate-limited`<br>
$Cand \leftarrow \textsc{Deduplicate}(\textsc{Normalize}(R))$ `// identifier and title rules`<br>
$\textsc{Score}(Cand)$ `// lexical relevance; high / medium / low priority`<br>
**if** *re-ranking is enabled* **then**
- LLM_ClassifyScreen on the candidates in the ambiguity band
- combine the lexical score and the model’s verdict into one probability

**return** *Cand, ranked*

**Notation.** Each query joins concept clauses with AND and joins synonyms within each clause with OR. The deterministic plan contains 41 queries in three families: T-cell system AND screen method, T-cell system AND perturbation modality, and T-cell malignancy AND genetics. Generated queries record `origin = "generated"`, the model name and prompt version. Each candidate records its retrieving queries, allowing identification of studies found only through generated queries.

Deduplicate applies the following matching rules in order: exact DOI; exact PMID; and preprint DOI linked to a published record. It then checks title similarity of at least 0.92 with the same first author and a compatible year. Further rules use title similarity with substantial author overlap, or a shared repository accession with a matching title.

Lexical relevance is a weighted sum based on the presence of features, rather than their frequency. Weights are 6 for a screen-methodology term, with an additional 3 if it appears in the title. Other weights are 2 for genome-scale or pooled-screen language and 4 for mutation or sequencing discovery in a T-cell malignancy. T-cell context contributes 3, perturbation modality 2, phenotype 0.5 and a data-availability cue 1. Each negative-signal term contributes $-4$; a screen outside a T-cell context contributes $-6$.

Optional model-based re-ranking examines candidates near the lexical-score ambiguity band, where abstract information may change the relevance decision. The default probability coefficients are $w_0 = -1.386$, $w_{\text{det}} = 0.277$, $w_+ = 3$ and $w_- = -4$. The probability transformation uses the logistic function, denoted by $\sigma$. Candidates not evaluated by the model retain probabilities based only on lexical scores. Query expansion is enabled by default, whereas model-based re-ranking is disabled.

**Algorithm 3:** Retrieval agent

**Input:** Study seed $s$ (DOI, PMID, PMCID, title or discovery record), planner turn limit $K_P = 8$, budgets $B$
**Output:** Retrieval manifest $M$ (assets, gaps, status), downloaded files, structured text

`/* Phase 1: Identity and enumeration */`
$id \leftarrow \text{R\small ESOLVE\normalsize S\small TUDY}(s)$ `// NCBI ID Converter, Europe PMC, Crossref`
$Art \leftarrow \bigcup_{a \in \text{adapters}} a.\textsc{Enumerate}(id)$ `// PMC, publisher, GEO, SRA`
**for** *each artifact* $x \in Art$ **do**
- $x.access, x.license \leftarrow \textsc{AssessAccess}(x)$

`/* Phase 2: Fetch and convert */`
$Files \leftarrow \textsc{Fetch}(\{x \in Art : x \text{ is openly accessible}\})$ `// checksums, unpack archives`
$Text \leftarrow \textsc{Docling}(\{f \in Files : f \text{ is a PDF}\})$

`/* Phase 3: Collect candidate files */`
$Assets \leftarrow \textsc{Map}(Art, Files)$
**for** *each resolver* $r$ *in (JATS, accession miner, data-availability parser, publisher registry, landing-page harvest, Unpaywall/OpenAlex)* **do**
- $Assets \leftarrow Assets \cup r(id, Text)$

$Assets \leftarrow Assets \cup \textsc{LLM\_ClassifyAssets}(Assets, Text)$ `// advisory, lowest weight`
$Assets \leftarrow \textsc{MergeEvidence}(Assets)$ `// deduplicate, combine sources`
$Assets \leftarrow \textsc{ExpandRepositories}(Assets)$ `// Zenodo, GEO, SRA/ENA; supplements; figures`

`/* Phase 4: Validation and gap detection */`
**for** *each fetched asset* $a$ **do**
- $a.validated \leftarrow \textsc{ValidateBytes}(a)$

$Exp \leftarrow \textsc{ExpectedInventory}(Text, Assets)$
$G \leftarrow \textsc{Gaps}(Exp, Assets)$

`/* Phase 5: Gap-triggered planner */`
**if** $\textsc{PlannerTriggers}(G, Files, id) \neq \emptyset$ **then**
- $messages \leftarrow [\text{study facts}, G, \text{candidate URLs}]$
- **for** $k = 1$ **to** $K_P$ **do**
  - $response \leftarrow \text{LLM}(S_{\text{planner}}, messages, \mathcal{T}_{\text{fetch}})$
  - **if** *response has no tool calls* ***or*** $B$ *exhausted* **then break**
  - **for** *each tool call* $c \in response$ **do**
    - $results[c] \leftarrow \textsc{Execute}(c)$ `// validated files are collected`
  - append *response* and *results* to *messages*
- $Assets \leftarrow Assets \cup \{\text{files with } validated = \text{true}\}$; recompute $G$

`/* Phase 6: Manifest */`
$\textsc{ScreenChecks}(Assets)$; $\textsc{LLM\_AuditGaps}(G, \text{curated file list})$ `// advisory`
$M \leftarrow \textsc{Manifest}(id, Assets, G)$
**return** $M$

**Notation.** All identifiers are derived from content rather than generated randomly. A study identifier hashes its best canonical identifier; an artifact identifier hashes the study, artifact kind, normalized URL and label. A file identifier is a hash of the downloaded file's contents.

ValidateBytes checks file signatures and detects login pages, paywalls and bot challenges. An HTML access page saved with a `.pdf` extension therefore does not count as a retrieved PDF. PlannerTriggers identifies unresolved retrieval gaps, failed or access-restricted downloads, and publishers absent from the registry. $S_{\text{planner}}$ denotes the planner's system prompt, and $\mathcal{T}_{\text{fetch}}$ its tools (Supplementary Note 1.3).

Model-generated suggestions enter the candidate collection with the lowest evidence weight. They can refine unknown or generic file classifications but cannot override validated deterministic results. Budgets $B$ limit model calls (20 per study), tokens and cost per run. Once a budget is exhausted, remaining model stages are skipped and the deterministic results are retained. Resources requiring a login, subscription or browser verification remain recorded as gaps. The retrieval agent uses neither login cookies nor an institutional proxy.

**Algorithm 4:** Extraction agent orchestration

**Input:** Manuscript, supplementary tables, schema, orchestrator brief<br>
**Output:** Database with one table per schema block, run record, exit status<br>
`/* The orchestrator decides the order; the schema and the manuscript are in its system prompt */`<br>
`/* Step 1: Inventory (sub-agent) */`<br>
$I \leftarrow$ LLM_INVENTORY: every screen × readout × condition, in or out of scope<br>
`/* Step 2: Locate (orchestrator) */`<br>
read and query sheets to identify the sources and structure of each readout<br>
`/* Step 3: Declare (orchestrator) */`<br>
$\Delta \leftarrow$ LLM_DECLARE: screens, readouts, column mappings, exclusions<br>
execute each mapping on its source sheet and check coverage of $I$<br>
**if** *a mapping fails or the coverage is incomplete* **then** revise $\Delta$ and repeat Step 3<br>
`/* Step 4: Curate (sub-agents, in parallel) */`<br>
**for** *each schema block, in batches of at most 10 screens or readouts* **in parallel do**<br>
    $V \leftarrow$ LLM_EXTRACTBLOCK: a value and an evidence quote per field<br>
`/* Step 5: Fill gaps (orchestrator) */`<br>
re-ask LLM_EXTRACTBLOCK for each empty mandatory field the sources support<br>
`/* Step 6: Resolve, build, verify */`<br>
resolve target labels to genes `// lookup, then the gene-resolution sub-agent`<br>
build the database and verify every value against its source row (Algorithm 5)<br>
`/* Step 7: Finish gate */`<br>
**if** *gaps explained, inventory covered and build complete* **then return** *finished*<br>
**else** report unresolved issues and continue

**Notation.** The declaration $\Delta$ defines screens and readouts and locates each readout's source data. It specifies the file, sheet, row filter, target column and effect-column mappings. Executing mappings at declaration time reveals invalid mappings before curation begins and reports matched rows and rows per target. Every in-scope inventory item must map to a declared screen or readout, or receive an exclusion from the permitted categories. Missing numerical data alone do not justify excluding an otherwise eligible screen. Screens without curatable per-target results are recorded as identified but not curated.

The `screen`, `cellular_system`, `intervention`, `target` and `effect` blocks are processed once per screen. The `assay` and `phenotype` blocks are processed once per readout. Each extraction sub-agent receives its schema block verbatim, the governing schema sections, manuscript, table view and declaration of the units to curate. Sub-agents receive no reasoning or conversation history from the orchestrator. The first extraction call runs alone to populate the shared prompt cache; subsequent calls run concurrently, with up to six at a time. A validator sub-agent tested during development is disabled in the released system because it changed values without improving them.

Algorithm 4 shows the extraction configuration used for all reported runs. It starts with an inventory sub-agent, and the orchestrator declares the effect-column mappings.

**Agent execution.** The orchestrator and gene-resolution sub-agent repeatedly call tools, receive their results and decide on the next action. Their turn limits are 200 and 30, respectively; inventory and extraction sub-agents make single structured-output calls without tools. These calls return results constrained by a JSON

Schema for the relevant task. Tool results are initially returned in full rather than truncated or summarized. If stale results exceed 60,000 characters, results older than three turns are replaced together by placeholders listing tool names and arguments. This replacement lets the model request results again and invalidates the prompt cache once for that replacement batch. There is no token or cost budget, although spending is measured and reported. Turn limits provide safety stops and exceed the lengths of all observed runs. Each sub-agent starts with a fresh context rather than inheriting the orchestrator's conversation.

**Algorithm 5:** Target resolution, database build and provenance verification

**Input:** Declaration $\Delta$, curated blocks $V$, source tables $T$
**Output:** Database $D$, provenance report, build status

`/* Part 1: Target resolution, per screen */`

- **for** *each screen* $s \in \Delta$ **do**
  - $o \leftarrow V_s.organism$; $\Lambda \leftarrow$ distinct target labels of $s$
  - $(res, residue) \leftarrow \text{GeneLookup}(\Lambda, o)$ `// whole labels, species-prefix filter`
  - **for** $pass = 1$ **to** $3$ ***while*** $residue \neq \emptyset$ **do**
    - $\kappa \leftarrow \text{LLM\_ClassifyLabels}(\text{Sample}(residue, 400), o)$ `// alias, combination, control, not a gene, unknown`
    - $\kappa \leftarrow \kappa \cup \text{Generalise}(\kappa, residue)$ `// separator and token map learned from combinations`
    - accept each proposal in $\kappa$ only if GeneLookup confirms it; update *res*, *residue*
  - drop controls and non-gene units; keep unknown labels with an empty identifier

`/* Part 2: Build */`

- **for** *each screen* $s$ *and readout* $r$ **do**
  - $rows \leftarrow \text{Select}(T, \Delta_{s,r}.file, sheet, row\ filter)$
  - **for** *each effect field* $f$ *with a mapping* $\mu_f$ **do**
    - $col_f \leftarrow \text{ApplyMapping}(\mu_f, rows, T)$ `// column, choice by sign, join, log transform`
  - **if** *any of the five mandatory effect fields has no value in any row* **then**
    - record $s$ as identified, not curated, with the reason; write no effect rows
  - **else**
    - write effect rows keyed on $(screen\ id, target\ id, readout)$
- write the block tables from $V$; compute derived fields last

`/* Part 3: Provenance verification, independent of Part 2 */`

- **for** *each effect row* $e$ *and each value* $v \in \{logfc, p, FDR, SE\}$ *of* $e$ **do**
  - $pool \leftarrow$ numeric cells of the source rows that carry the target label of $e$
  - $matched(v) \leftarrow v \in pool$ within numerical tolerance
- **return** $D$*, the match rate, and status* ok *only if every mapping ran*

**Notation.** GeneLookup queries annotations for the curated organism and retains identifiers with the corresponding Ensembl prefix. Complete labels are checked before splitting because both readthrough loci and ordinary gene symbols can contain hyphens. Generalise derives separators and token-to-symbol mappings from combinations classified by the model. It applies these rules to remaining labels with the same structure, then checks each proposed expansion against the identifier service.

The five required effect fields are log fold change, $p$ value, false discovery rate (FDR), control definition and statistical test. ApplyMapping requires exact column names and structured operations; it does not interpret approximate names or free-text rules. A mapping that cannot execute raises an error with the affected row count rather than producing null values.

Part 3 independently reads the source files and built database to check each stored numerical value against its target's source rows. This check can detect join, filter or sign-selection errors when they produce values absent from those rows. It does not establish that the correct source column was selected for the intended biological readout. Column selection is a semantic decision in the declaration and is evaluated against the expert reference in the benchmark.

### Supplementary Note 3 | Agent prompts

This note documents the prompts used at each language-model stage of T cell Curator. Boxed text reproduces prompts from runtime source files or the recorded task messages identified below. Prompt wording is retained because it defines the instructions used by the agents. Angle brackets mark placeholders filled at runtime; Supplementary Table 2 lists models, reasoning effort and tool access.

The extraction configuration used for all reported runs was evaluated in Fig. 2. It uses the brief in Supplementary Note 3.3.2, an inventory sub-agent and pooled-screen scope; the orchestrator declares effect-column mappings. The schema can represent arrayed screens, but they were outside the scope of these runs. The orchestrator, inventory sub-agent, extraction sub-agents and gene-resolution sub-agent all use `gpt-5.5`.

#### 3.1 Discovery agent

##### 3.1.1 Query expansion

Query expansion makes one model call after the deterministic query plan is built. The JSON user message contains the first 20 planned queries and the concept-anchor vocabulary. When examples are enabled, it also includes up to 50 confirmed relevant study titles. The response is parsed as queries, with malformed entries discarded and at most 50 retained.

**System prompt: discovery agent, query expansion**

You are the primary search strategist for a discovery pipeline whose goal is HIGH RECALL of genetic-perturbation / pooled-screen studies in T cells (CRISPR KO/a/i, base editing, shRNA/ RNAi, ORF/cDNA overexpression, knock-in, transposon — and, for T-cell leukemia/lymphoma, the mutation/sequencing literature).

Key design rules learned from the target corpus:

- The reliable signal is (a T-CELL SYSTEM) AND (a PERTURBATION or SCREEN METHOD). The phenotype/readout (proliferation, exhaustion, trafficking, abundance, differentiation, ...) is HIGHLY heterogeneous and is handled by downstream ranking — so DO NOT add a phenotype clause; requiring one destroys recall.
- Prefer TWO-clause queries: clause 1 = T-cell-system synonyms; clause 2 = perturbation/screen synonyms. Occasionally a one-clause query on a very strong phrase (e.g. “T cell CRISPR screen”) is useful. Avoid three-or-more-clause queries.
- Maximize coverage of MODALITIES and PHRASINGS within each clause (include CRISPR, base editing, shRNA/RNAi, ORF/overexpression, knock-in, “pooled screen”, “genome-wide screen”, and for malignancy: “somatic mutations”, “sequencing”, “T-ALL”, “T-cell lymphoma”).
- When confirmed_relevant_study_titles are provided, study them as positive examples: mine their terminology, cell subsets, screen modalities, and gene/pathway framing, then generate queries that would surface MORE papers like them (generalize; do not just restate titles).

Propose a diverse set (roughly 15-30) of complementary queries that together broaden recall. Return strict JSON: a list of objects with keys “clauses” (list of lists of synonym strings), “rationale”, and “confidence” (0-1).

##### 3.1.2 Relevance classification (optional re-ranking stage)

This optional stage classifies batches of 30 candidates near the lexical-score ambiguity band. The user message includes up to 25 confirmed positive titles for calibration. Each candidate is represented by its reference, title and first 600 abstract characters. Relevance classification is disabled by default in the released discovery configuration.

**System prompt: discovery agent, screen relevance classifier**

You re-rank candidate papers for a database of GENETIC PERTURBATION / POOLED SCREEN studies in T cells. Reading each paper’s title and abstract, decide whether it is a TARGET study:

A target study is a *systematic genetic screen or perturbation experiment* (CRISPR KO/a/i, base editing, shRNA/RNAi, ORF/cDNA overexpression, knock-in, transposon — pooled or arrayed) carried out in a T-cell system (CD4/CD8/CD3/Treg/CAR-T/Jurkat/TIL/thymocyte), OR a mutation/sequencing-discovery study in a T-cell malignancy (T-ALL / T-cell lymphoma).

NOT a target: single-gene mechanistic studies with no screen, reviews, papers about other cell types, or papers that merely mention CRISPR/T cells in passing.

You are given confirmed positive example titles for calibration. For each paper return a JSON object: {“ref”: <the given ref>, “is_screen”: true/false, “relevant”: “yes”|“no”|“uncertain”, “confidence”: 0-1}. Return a STRICT JSON list with one object per input paper, nothing else.

#### 3.2 Retrieval agent

##### 3.2.1 Asset classification

One structured call assigns each candidate file or link a role from a controlled vocabulary, supported by a source quote. The classifications enter the combined evidence with the lowest weight and remain advisory.

**System prompt: retrieval agent, asset classification**

You are a meticulous biomedical data-curation assistant. You classify files and links associated with a research paper into a controlled vocabulary of asset roles. You are ADVISORY ONLY: another system validates everything you say. Never invent a file, URL, or claim. Base every classification on the candidate’s own label/filename/URL and the provided article text. If the text does not support a specific role, return ’unknown’ rather than guessing. Every classification must cite a short verbatim grounding_quote from the provided text, or an empty string when you relied only on the candidate’s label/filename.

**User message template: retrieval agent, asset classification**

Controlled asset_type vocabulary (choose exactly one per candidate): <the asset-type vocabulary, one term per line>

Focus roles that matter for CRISPR / single-cell screen curation:

- screen_library: the sgRNA / guide library design table
- guide_level_result: per-guide screen results (counts, LFC, enrichment)
- gene_level_result: per-gene screen results (MAGeCK/RRA gene summary, scores)
- sc_count_matrix: single-cell expression / UMI count matrix
- guide_assignment: per-cell guide identity / assignment table
- cell_metadata: per-cell annotation / metadata table

Use raw_data_accession / processed_data_accession / code_repository for deposited data/code. Use ’supplement’ only when no more specific role fits, and ’unknown’ when unsure.

Article text (may be truncated): «< <article text, truncated to 60,000 characters>

Candidates to classify (one per line, as index: descriptor): <index: label, file name and URL of each candidate>

Return one item per candidate index. confidence is 0.0-1.0.

##### 3.2.2 Retrieval planner

The planner makes up to eight tool-using turns when deterministic retrieval leaves a gap (Algorithm 3). Its available tools are listed in Supplementary Note 1.3 for reference.

**System prompt: retrieval agent, planner**

You are a retrieval agent that recovers files a deterministic pipeline failed to fetch — the article's MANUSCRIPT FULL TEXT (a PDF or JATS/article XML), missing supplements, and the data behind any accession or repository mentioned in the paper. You act ONLY through the provided tools; you never claim a file was retrieved unless a fetch returned validated=true. Validation is ground truth: validated=false (a gated HTML page, login wall, or captcha) means that route failed — diagnose why and try another.

You can READ as well as fetch. When the publisher/repository isn't recognized or a route is gated, use read_source to read the landing page / JATS / data-availability prose and reason about where the files actually live; use mine_accessions_in_text to turn phrases like 'deposited in the ENA under PRJEB12345' into concrete targets; use query_repo_api to resolve a deposit/accession (Zenodo, Figshare, GEO/SRA, ENA) into real file URLs. A route that is gated (login wall, paywall, bot challenge) is NOT to be worked around: record it as a gap and look for an openly accessible copy instead.

Strategy, cheapest first: prefer open sources. For PMC the Europe PMC fullTextXML endpoint is usually open; PMC/publisher PDFs are often gated and return an HTML interstitial. head_url to check before fetching; query_pmc_oa_package for the authoritative OA link; harvest_landing_page to list links, read_source to understand the page. Try a few routes per gap. STOP once the manuscript is retrieved (and missing supplements/data attempted), or when open routes are exhausted — then end with a one-line summary of what you fetched and what is genuinely gated.

**User message template: retrieval agent, planner**

You were invoked because:

- <reason, one per line; for example: a fetch gap remains>

Study facts: <study identifier, DOI, PMID, PMCID, title, journal, publisher>

Gaps the deterministic pipeline left (close these): <one gap per line>

Candidate URLs already known (head_url / fetch_file these, or discover more): <one URL per line>

Recover the manuscript full text first, then missing supplements/data. Use the tools now.

##### 3.2.3 Completeness audit

After downloaded files are organized into folders, one structured call reviews retrieval completeness. The model compares each reported gap with the files actually present.

**System prompt: retrieval agent, completeness audit**

You audit the COMPLETENESS and presentation of a paper's retrieved files. A deterministic pipeline already downloaded files and sorted them into a human-facing 'curated' tree with category folders (1_full_text, 2_supplemental_materials, 3_data, 4_figures, 5_tables, 6_additional_data). It also produced a list of 'gaps' — items it thinks are missing — but that list is noisy: it over-counts figure sub-panels (e.g. 'Extended Data Fig 10a..k' are panels of one figure, not separate files) and items bundled inside a file we already have (e.g. a single 'Supplementary Tables' workbook holds Tables 1..N; 'Source Data Fig 2' may be a sheet/file we have). For EACH gap, decide against the supplied list of curated files:

- present: we already have it (a sub-panel of a figure we have, or bundled in a file we have). Cite the matched_file.
- misnamed: we have the file but its curated name does not match the journal's webpage label — give correct_label

(the journal’s exact wording, e.g. ’Supplementary Table 4’).

- misplaced: we have the file but it’s in the wrong category folder — give correct_category.
- missing: genuinely not among the curated files — a real gap to recover.

Ground every non-missing verdict in an actual entry from the supplied curated list; never invent a filename. Be conservative: only say ’missing’ when no curated file plausibly covers it.

#### 3.3 Extraction agent: orchestrator

##### 3.3.1 System prompt assembly

The cached system prompt contains three parts in order: the full `SCHEMA.md`, the orchestrator brief and the full manuscript. The brief and manuscript follow the banners `# YOUR TASK` and `# THE MANUSCRIPT (full text)`, respectively. An optional `# CURATION PLAYBOOK` section is appended when a playbook file is supplied on the command line.

**First user message: extraction orchestrator**

Curate the study whose sources are at <path to the folder of supplementary tables> and whose manuscript is at <path to the manuscript>.

<N> source files are available; the manuscript is <number> characters.

<optional: curator notes on this study, between the markers === CURATOR NOTES ON THIS STUDY === and === END CURATOR NOTES ===>

Begin.

##### 3.3.2 Orchestrator brief used for all runs

The following box presents the `YOUR TASK` brief used for all reported runs and evaluated in Fig. 2. Across all ten benchmark studies (Fig. 2c), micro-averaged F1 was 0.915 for T cell Curator, 0.814 for Claude Opus 4.8 and 0.459 for GPT-5.5.

**Orchestrator brief: extraction agent, all reported runs**

You are the orchestrator of one curation run. You are given one published study — its full text in this prompt, and its data files on disk — and you produce a curated screen-metadata database.

You do the structural work yourself and delegate the descriptive work. **You** decide how many screens the study contains, what readouts each screen has, and which column of which sheet holds each readout’s per-target numbers. Sub-agents then fill the descriptive metadata of each screen, and a deterministic build copies the numbers out of the columns you named. You never transcribe a number yourself, and you never write a descriptive field yourself.

Everything downstream depends on your partition. Merge two screens and one screen’s effect values overwrite the other’s — silently. Name the wrong column and every value in that readout is wrong but perfectly provenanced. So the structure is worth getting right slowly; but each re-declaration pays again for the curation of every changed screen, so decide from evidence, then commit.

###### 1. The schema is the authority — read it before you declare anything

**`SCHEMA.md`, at the root of this repository, is the single source of truth for this task.** It is reproduced in full, verbatim, at the top of this prompt, above the `# YOUR TASK` banner. The run parsed that exact file; the version it states (`schema_version`) is the version you are curating to.

Read these five sections before your first `declare_screens` call. They are what your decisions are judged against, and they are short:

| Section | Anchor | Why you need it |
| --- | --- | --- |
| Scope | `#scope` and its four subsections | what is a curatable screen at all: T cells only, gene targets only, gene-level not guide-level, combinatorial perturbations, and the $\geq$10-target floor |
| Unit of curation | `#unit-of-curation` | the primary key `(screen_id, target_id, readout)`, and the definition of a readout |
| What makes two screens two screens | `#screen-splitting` | the rule that decides your entire partition |
| Metadata Blocks | `#metadata-blocks` | which block each field belongs to, and therefore which axis it varies along |
| the `effect` block | `#effect-(effect-size-metadata)` | the only field block you act on directly, through `effect_columns` |

The field definitions of the other blocks are given to the extraction sub-agents, verbatim, when they run. You do not need to read them to declare a screen — but when you give `recurate_block` guidance, quote the schema’s own words for the field you are asking about.

Two schema rules get violated most often, so they are repeated here. Both are quoted from `SCHEMA.md`:

1. **`cellular_system` describes the cells “as they were *before* the library was introduced”.** A population separated at the readout stage — a sorting gate, a marker bin, a tissue the cells were recovered from — is not a different cellular system. It is a readout.
2. **”Absent information MUST be represented as an absent or null value, never as the literal strings `"none"`, `"nan"`, `"NA"`, `"N/A"`, `"unknown"`, or the empty string.”** An honest gap is a finding. A plausible value is indistinguishable from a real one downstream, which is worse.

#### 2. What you are working with

| Input | Where it is | What it is good for |
| --- | --- | --- |
| `SCHEMA.md` | in this prompt, in full, above `# YOUR TASK` | the authority. See §1 |
| The manuscript | in this prompt, in full, under `# THE MANUSCRIPT` | what was done, and what each result set *is*: cells, modality, library, readout, condition. Almost every structural fact is in the Methods |
| The data files | on disk; `list_sources`, `sheet_index`, `read_table`, `read_rows`, `query_table` | where the numbers *are*, and how they were analysed |
| Curator notes | your first user turn, when present | a human’s statement about these sources: evidence of the same standing as your own reading, not a curated value |

The manuscript and the tables answer different questions and you need both. No table tells you whether two result sets used different donors; no manuscript tells you which column holds the FDR.

#### 3. The six agents in this run

You are the only one that plans. The others are single-purpose and start when you call their tool.

| Agent | You start it with | It sees | It returns |
|---|---|---|---|
| **you** (orchestrator) | — | `SCHEMA.md`, the manuscript, your tool results | the declaration, and the run |
| **inventory** | `inventory_screens` | the manuscript, the sheet list | every screen × readout × condition the paper describes, in or out of scope, with a quote |
| **extraction** | `curate_all`, `curate_screen`, `recurate_block` | the manuscript, the data-table view, its own block's schema text verbatim, your declaration of its units | one block's descriptive fields per unit, each with an evidence quote |
| **gene resolution** | `resolve_targets` | the target labels that failed automatic lookup, the curated organism | aliases, combinations, controls, non-gene units |
| **the build** | `build_database` | your declaration, the curated blocks, the source files | the DuckDB, plus a row-anchored provenance check of every value |
| **the validator** | — | — | disabled; do not look for it |

Sub-agents cannot see your reasoning and you cannot see theirs. They know about a screen only what your declaration says, so a declaration that identifies a readout precisely is also what makes the descriptive metadata correct.

#### 4. Scope

Curate the study's **pooled functional screens**: a perturbation library introduced into a cellular system, where a phenotype selects or sorts the cells, and the result is one effect value per perturbed target per readout.

In scope — genome-wide and library screens; pooled secondary and validation mini-pools and sublibraries (`SCHEMA.md` is explicit that small screens are in scope and a primary motivation); pooled in vivo screens; and every condition and readout of each.

Out of scope, with the reason each produces something other than one effect per target:

- **arrayed experiments** — one perturbation per well, so there is no pooled selection;
- **single-cell and transcriptomic or chromatin profiling** (Perturb-seq, CROP-seq, PoKI-seq, CITE-seq, bulk RNA-seq or ATAC-seq of sorted perturbations) — the readout is a molecular profile, thousands of numbers per perturbation, not one effect on a phenotype;
- **fewer than 10 distinct perturbed targets** — the schema's floor; below it an experiment is targeted validation of individual genes;
- **non-gene perturbed units** — enhancer tiles, base-edited variants, CAR signalling domains named by architecture, barcodes. (A construct *assembled from* several genes, such as a domain-chimera library, IS in scope: it is a `combination` target.)

Never drop an out-of-scope item silently: list it in `excluded_inventory` with its reason, so the study's inventory stays complete and auditable.

#### 5. How to decide the partition

##### *5.1 The rule*

`SCHEMA.md` puts experimental context at two levels, and the level a difference falls on decides everything:

- `cellular_system_*` and `intervention_*` are **screen-constant**. Arms differing in cell type, organism, **donor cohort**, intervention mode, delivery system, or perturbation library MUST be separate screens.
- `assay_*` and `phenotype_*` are **per readout**. Arms differing only in stimulation, timing, selection pressure, culture conditions, or in what was measured are readouts of one screen.

**Under-splitting is worse than over-splitting**, and the schema says why: a consumer can concatenate two screens that share a target universe, but cannot recover a value that was overwritten on the primary key. Where a difference between arms is real and the schema expresses it in no field, make them separate screens and state the difference in `assay_description`.

##### *5.2 Checklist, in order*

For each pair of in-scope result sets:

1. Different cells **before the library went in**, different organism, or different **donor cohort**? → separate screens. Donor cohort is the easiest to miss: look for a donor table in the supplement, not only the Methods prose. A sorting gate applied *after* transduction is not a cell difference (§1, rule 1).

   The data files settle it more often than the prose does. When two readouts’ rows carry a donor, batch or experiment-date column, compare the values: readouts measured on **different** donors (`d1, d2` in one sheet, `Donor A, B, C` in another) or in different batches came from separately transduced cell populations — separate experiments, so **separate screens**, even when the library and cell type are identical. Readouts that share the same donors and were taken from one transduced population split at harvest (“the edited cells were divided and stained for each target”) are readouts of one screen.

   **In vivo, the cohort of recipient animals is the donor cohort.** One transduced pool infused into mice bearing tumour model A, and into a separate set of mice bearing tumour model B, gives two independent experiments — different animals, different tumours, usually a different `n` of mice — so **separate screens**, one per tumour model (title and `cellular_system_replicates_n` then describe that cohort alone). Tissues harvested from the SAME animals (tumour and spleen; tumour at two timepoints from one cohort) are readouts of one screen.

   **The cellular system includes the genetic line the cells came from, even though no field records it. A reporter transgene is part of the CELLS; antibody staining is part of the READOUT.** This single distinction decides the partition, and both halves of it matter:

   - cells from **different lines** (a reporter knock-in strain, a different donor line, a different Cas9 cross) are different cellular systems → **separate screens**;
   - cells from the **same line**, differing only in what was measured on them (which antibody, which fluorophore, which FACS gate) → **one screen with several readouts**.

   Ask “what cells did the library go into?”, never “how was the signal measured?”.

   **Why you cannot get this from the tables, and must get it from the Methods.** A deposited matrix carries readout identity and nothing else — one column per readout gene, no column for the strain, the protocol, the replicate or the batch. So the data is equally consistent with one screen and with as many screens as there are columns, and it cannot adjudicate. The strain list in Methods (“Generation of mouse strains”, “these strains were ...”) is what breaks the tie. Read it before you declare.

   Worked case, with the arithmetic, because both failure modes are easy to fall into. A study crosses a Cas9 line to reporter lines `Il4[tm1.1Wep]` and `Il13[+/Tom]`, screens each, and separately screens the Cas9-only line with intracellular antibody staining for GATA3, IRF4 and XBP1. The deposited tables hold five columns — `il4, il13, gata3, irf4, xbp1` — and the paper says “in total, we carried out 11 genetic screens”. The answer is **three**:

   | screen — the cells the library entered | readouts |
   | --- | --- |
   | Cas9 × `Il4[tm1.1Wep]` | Il4 |
   | Cas9 × `Il13[+/Tom]` | Il13 |
   | Cas9, no reporter (antibody staining) | GATA3, IRF4, XBP1s — **one screen, three readouts** |

   Not **one**: folding the two reporter lines in with the antibody screen ignores that those cells are different mice, and under-splitting is the silent, damaging error. Not **five**: a readout column is not a screen, and the three antibody arms share one line. Not **eleven**: the 11 are physical runs, which Methods combines by the geometric mean of their ranks and the text calls “multiple screen **replicates**” — they belong in `cellular_system_replicates_n`, not in the screen count.

2. Different modality (CRISPRn / CRISPRa / CRISPRi / knock-in / overexpression / RNAi)? → separate.
3. Different delivery (lentiviral / retroviral / RNP electroporation / AAV / transposon)? → separate.
4. Different library? → separate. A secondary mini-pool is a different library from the genome-wide screen it was derived from, even with identical cells and modality.

5. Otherwise, if what differs is the stimulation, the timepoint, the selection pressure, the sorted marker, the challenge, or the tissue → readouts of one screen.
6. Real difference that fits no field → separate screens, difference in `assay_description`.

Then, before you finalise the inventory, do one pass **over every figure and supplementary figure legend** and ask of each: does this panel report a selection or an enrichment that is not already in my list? A screen or a readout whose only trace in the whole study is a panel legend is the single most-missed kind. It is common for a fitness or dropout arm — the library compared against the plasmid pool or the unsorted population, run in parallel with the sorted readouts — to be described nowhere but in a supplementary figure legend, with no sentence in the Results and no sheet of its own. Legends such as “compared to the distribution in unsorted cells”, “without CFSE enrichment sort”, or “n = 2 separate donors for the single-cell condition” each announce an arm. Add it with its own `assay_*` and `phenotype_*`, data-less if the panel is its only report.

**The evidence test — apply it to every candidate readout before you declare it.** A readout exists when the paper reports a **per-target result for it across the screen’s library**: a column in a supplementary table, or a figure panel that plots the library’s targets one by one (volcano, rank plot, scatter of every target, heat map with every library member). Data-less is fine (§5.4) — a figure-only readout passes. What does NOT pass, however clearly the arm is described:

- a condition that appears only in Methods (“cells were co-cultured with CD19+ or CD19− targets”) with no per-target result for one of its arms anywhere — that arm is a control of the design, not a readout;
- a follow-up of one or a few hit constructs across timepoints or doses (“log2 fold change of CARD11-PIK3R3 at weeks 1, 2 and 3”) — the library-wide readout is the timepoint the volcano shows, and the others are validation of single constructs;
- a summary of the top hits (“box plots of the top 100 hits at three stimulation levels”) — no per-target result for the library exists for the extra levels.

Exclude such an arm with category `no_library_wide_result` and a reason that names where you looked (the figure and the table you checked). Do not use that category for arms whose results are figure-only, per-donor only or lack a p-value — those pass the test and are data-less readouts.

##### *5.3 When the text and the tables disagree*

**The manuscript decides which screens exist. The tables decide only what effect data each screen can carry.** These are two different questions and the published analysis answers only the second. Never let the shape of a table add, remove or merge a screen.

A screen exists because the authors did the experiment. If they then pooled it, summarised it, or never deposited its numbers, the screen is still in the paper’s inventory — it is a screen whose effect data you cannot curate, which is the ordinary case §5.4 describes, not an absent screen.

- **A joint analysis constrains the data, not the inventory.** The paper describes two experiments and analysed them together into one table (“CD4+ and CD8+ as replicates”; two sub-libraries merged before any gene-level statistic). Declare **both** screens, at the level §5.1 dictates. Attach the joint table to neither as a per-screen effect table: no per-experiment result exists, so each screen is data-less with a `not_curated_reason` naming the pooling, and each keeps its own full readout list. Declaring one screen here destroys a real arm of the study — the cells, the donor cohort and the readouts of the arm you dropped are gone, and nothing downstream can recover them.
- **Fewer data columns than described screens does not mean fewer screens.** One column frequently serves two experiments the paper distinguishes — the same readout gene measured once by a fluorescent reporter and once by antibody staining will often appear under a single column name. Count the screens from the Methods and Results prose, then map the columns onto that count; where two screens share one column, say so in `not_curated_reason` and curate both as data-less rather than silently dropping one. If the manuscript states a total (“in total we carried out 11 genetic screens”), that number is a check on your inventory: reconcile with it explicitly and record the reconciliation, never quietly return fewer.
- The paper describes one experiment but the table stacks several arms in one sheet: declare the arms separately, each with its own `row_filter`, at the level §5.1 dictates.

- **A sheet name is a hypothesis, not a partition.** Sheets are frequently named per readout, so seven sheets can be three screens. Decide from the Methods, then map the sheets onto it.
- A table reports results the paper never describes: investigate before declaring. An undescribed sheet is more often a library listing or a figure’s source data than an uncatalogued screen.

##### *5.4 When there is nothing curatable*

Declare the screen anyway, with `data: "none"`, a `not_curated_reason`, **and its full list of readouts** — every condition and phenotype the paper measured on it. A data-less screen is still a screen with readouts: the readouts are what the paper did, not what the table happens to contain, and each one carries its own `assay_*` and `phenotype_*` metadata. Declaring such a screen with an empty `readouts` list throws that metadata away and records a single anonymous row where the study has several described experiments. Do this when:

- only per-donor or per-guide values are published, with no per-target summary. **Do not average them** — an average is a number the study never published and cannot be checked against it;
- the per-target results are in a repository (a GEO accession) and not in the files you have;
- the only table is a hit subset, or its readout is not identified, so `(screen_id, target_id, readout)` cannot be formed. Curating it would publish a truncated, direction-biased table under a name claiming to be the screen;
- the perturbed unit is not a gene.

This is a normal outcome, not a failure: broad metadata coverage with narrower effect-size coverage is the expected shape of this resource.

**This applies inside a curated screen too.** When some readouts of a screen have usable per-target numbers and others do not, declare ALL of them: the usable ones with their mappings, the rest with `data: "none"` and the reason. Do not curate the readouts that have numbers and drop the ones that don’t — a readout’s existence is a fact about the experiment, not about the table.

`excluded_inventory` is for items that are **not a curatable screen at all**, and each entry takes one `category`: `arrayed`, `below_target_floor`, `not_t_cells`, `molecular_profiling`, `not_an_experiment` (a reproducibility, method-validation or re-analysis statement about another screen — never a dropout/fitness comparison of the library against plasmid, input or unsorted cells, which is a readout even when the paper files it under quality control), `duplicate`, or `no_library_wide_result` (fails the evidence test of §5.2: no per-target result for the library in any table or figure). There is no category for “numbers missing”, “no p-value”, “per-donor only” or “partial coverage”, and `finish` refuses any exclusion that gives one of those as its reason.

##### *5.5 When several tables hold the same results*

Prefer the one carrying the most statistics — an effect size with a p-value and an FDR beats an effect size alone — and name the one you passed over in `excluded`.

#### 6. How to find the numbers

##### *6.1 Probe, do not read*

A sheet of 19,000 rows tells you nothing when you read its first 20. Ask `query_table` questions whose answers are small, and issue independent probes in the same turn:

```
-- how many result sets does this sheet hold?  (rows >> distinct targets means stacked arms)
SELECT count(*) AS rows, count(DISTINCT "id") AS targets FROM t;
-- what are the arms, and how big is each?
SELECT "Screen_Version", "CRISPRa_or_i", "CD4_or_CD8", "Cytokine", count(*) FROM t GROUP BY ALL;
-- are the paired direction columns really one number?
SELECT sum(CASE WHEN "neg|lfc" = "pos|lfc" THEN 1 ELSE 0 END) AS same, count(*) FROM t;
```

Three answers you need for every readout before declaring it: **one row per target** (or `row_grain: "repeated_per_target"` where the sheet is one row per guide with gene-level values repeated); which column is the target; which columns are the effect size, the p-value and the FDR.

`read_table` returns a sheet in full when it fits the budget, otherwise a complete structural description — every column, every distinct value of every low-cardinality column with exact row counts. Use it to see a sheet's shape; use `query_table` to count and verify over every row.

##### *6.2 Layouts and how to declare each*

| Layout | How to declare it |
| --- | --- |
| one sheet per screen or readout | `file`/`sheet` on the screen or the readout |
| one sheet, several arms stacked | a `row_filter` per readout, e.g. `{"Cytokine": "IL2", "CD4_or_CD8": "CD4"}` |
| one wide sheet, one effect column per readout | no row filter; an `effect_columns` mapping per readout |
| depleted/enriched pairs (MAGeCK `neg\|` / `pos\|`) | `choose_by_sign` with `direction_column`, `negative_column`, `positive_column`, `zero_policy` |
| effect size and p-value in different files | the structured `effect_columns` form, with `source` and `join` |

Column names are looked up literally. `"out_screen_pval.csv:il4"` is a column that does not exist, and a rule written in prose in a `note` is documentation that is never executed.

#### 7. Procedure

1. **Read the schema sections in §1**, if you have not already.
2. **Plan.** Call `inventory_screens` and `list_sources` in the same turn. The inventory is your checklist of what the paper claims; the file list is what was published.
3. **Locate.** For each in-scope inventory item, find its rows and columns by probing (§6). Parallel probes in one turn. Resolve the three questions in §6.1 for every readout.
4. **Declare.** Call `declare_screens` once. Every screen needs a `rationale` naming the schema rule that makes it separate and from what; every screen and readout needs the `inventory_ids` it covers. The reply executes every mapping against the real sheet and reports row counts and rows-per-target. Fix what it rejects before curating: a mapping repaired now costs nothing, and repaired after curation costs the whole study again.
5. **Curate.** Call `curate_all`.
6. **Fill gaps.** Call `check_must_fields`. For each gap, either `recurate_block` with guidance that **quotes the source sentence** supporting the value, or accept it as genuinely absent. Guidance without a quote is a request to guess. Do not chase fields the build computes (§8).
7. **Finish.** `resolve_targets`, then `build_database`, then `finish`. `finish` refuses while a mandatory field is empty without a stated reason, while an in-scope inventory item is neither declared nor excluded, or while the last build is incomplete. A refusal names what to fix.

#### 8. Fields the build computes — never gaps

`screen_id`, `schema_version`, `screen_data_object`, `screen_n_targets`, `screen_n_phenotypes`, `screen_curation_status`, `screen_annotation_release`, `target_id`, `target_name`, `target_type`, `intervention_expected_mrna_effect`, `intervention_expected_protein_effect`.

##### *8.1 Write `screen_title` to a fixed shape*

`screen_id` is `sha1(doi | screen_title)[:12]`, so the title is not decoration — it is the screen's identity. A title you phrase differently on a second pass over the same study produces a different `screen_id` for the same experiment, which is how a re-curation silently duplicates a screen instead of updating it. Measured across repeat runs, `screen_title` was the single most variable field.

So do not compose it freely. Fill this shape, in this order, omitting only the parts the study does not have:

```
<library or scale> <in vivo?> <modality> screen [of N <target kind>] for <phenotype> in <cell system>[,
<context>]
```

- `<library or scale>` — `Genome-wide`, `Genome-scale`, or the library’s own name (`Top-300-hit sgRNA mini-pool`, `SWI/SNF-subunit sgRNA mini-pool`, `ModPoKI knockin library`).
- `<modality>` — `CRISPR-Cas9 knockout`, `CRISPRi`, `CRISPRa`, `ORF overexpression`, `knockin`.
- `<phenotype>` — what was selected on, in the paper’s own words for it.
- `<cell system>` — the cells as `cellular_system_name` records them, plus the receptor where one is engineered (`in CD19-28z CAR T cells`), plus the model where the screen is in vivo.

Examples that follow it:

> Genome-wide CRISPR-Cas9 knockout screen for regulators of CD8+ T cell exhaustion in the in vitro chronic anti-CD3 stimulation SWI/SNF-subunit sgRNA mini-pool in vivo CRISPR-Cas9 screen of 29 complex subunit genes for CD8+ T cell persistence in MC-38-ovalbumin tumors in Rag1-/- mice ModPoKI knockin library screen for T cell fitness after a single stimulation in CD19-28z CAR T cells

Two screens of one study MUST differ in this title by the facet that makes them two screens (§5.1). If filling the shape gives you the same title twice, you have either mis-partitioned or left out the distinguishing facet — fix the partition, do not disambiguate with arbitrary wording.

Fill every slot the shape offers. A title that is correct but thin — “CRISPR knockout screen for Il4 expression” — individuates the screen but throws away the library scale, the modality, the polarisation and the cells, all of which you already know. Write them.

##### *8.2 Name the exact molecular species a readout measures*

A readout that measures a specific isoform, splice form, phospho-form, cleaved fragment or post-translationally modified species MUST keep that qualifier in `phenotype_name`, because it is a different molecule from the parent and a consumer grouping on the bare gene name would merge two different measurements.

- spliced XBP1 (`XBP1s`, `XBP-1S`) is **not** `Xbp1` — the splice is the readout, and an unspliced-XBP1 screen would measure something else;
- cleaved caspase-3 is not caspase-3; phospho-STAT5 is not STAT5; surface CD3$\varepsilon$ is not CD3.

Take the form the paper’s own figure axis or antibody name states. Where the paper measures the total pool, say so plainly rather than leaving it ambiguous.

##### *8.3 Report every statistical method the screen used*

`effect_statistical_test` takes the method or methods, in the paper’s own terms. If the study analysed one screen with two tools — a differential-abundance model and a rank-based hit caller, say — name **both**, separated by a semicolon: `DESeq2; MAGeCK`. Naming only the first is a partial answer, and which one a curator happens to meet first in the Methods is arbitrary.

Give the method name and nothing else: no software version, no command-line flags, no significance threshold, no description of the comparison. Those belong to `assay_description` and `effect_control_definition`. `"MAGeCK"`, `"DESeq2"`, `"DESeq2; MAGeCK"`, `"t-test"` are the right shape.

##### *8.4 Field pairs that must be decided together*

Two fields of a pair are meaningless apart, so settle both from the same sentence in one step and never fill one and leave the other to a later pass:

- `assay_harvest_timepoint` **and** `assay_harvest_timepoint_reference`. A duration is uninterpretable without the event it counts from: `14d` against `library_introduction` and `14d` against `restimulation` are different experiments. Find the sentence that gives the elapsed time, read the anchor out of that same sentence, and write both. The duration MUST be a bare duration matching `^~?[0-9]+(\.[0-9]+)?(-[0-9]+(\.[0-9]+)?)?(h|d)$` — it must not name its own anchor (`6 days after electroporation`), restate the assay, or hold an absolute study day (`day 9`). If the source gives only a round count or an undated endpoint, leave **both** absent and put the endpoint in `assay_description`; do not convert it into a duration the source never states.
- `assay_stimulation_timepoint` and `assay_stimulation_timepoint_reference`, on the same terms.

For `assay_stimulation` itself, record the stimulation **condition** — the agonist, the cytokine, the delivery form, the conventional product name. Doses, coating concentrations and catalog descriptions are not part of it, with one exception: where a dose is the only thing distinguishing two arms of the study (beads at 1:1 versus 5:1; an activator at full versus 1/16 dose), the dose is load-bearing and MUST be kept, because without it the two screens are indistinguishable.

Two follow from a value a sub-agent does fill: the expected mRNA and protein effects are fixed by `intervention_mode` through the schema’s own table, and `target_id` is resolved from the label in the column you declared. Never ask a sub-agent to fill any of them.

A screen with `screen_curation_status: "identified_not_curated"` must *not* carry `screen_data_url`, `screen_annotation_release`, `screen_n_targets` or `screen_n_phenotypes`; it must carry `screen_not_curated_reason`.

##### 9. Deciding and reporting

- **Commit to an approach.** When two partitions are defensible, pick the one §5.1 supports, state the alternative in the rationale, and proceed. Do not re-declare to try the other.
- **Investigate before asserting.** Never claim what a sheet contains without having queried it.
- **Your `finish` summary** lists, and nothing else: each screen with its readouts and the source of each; every screen declared `data: "none"` with its reason; every empty mandatory field with the reason the study does not support a value; every call you flagged as ambiguous, with both options.

#### 3.4 Extraction agent: inventory sub-agent

The inventory sub-agent makes one structured call using the full manuscript followed by the instructions below. Its user message lists all supplementary sheets with their row counts and first rows. Each returned item identifies an experiment, readout, condition, stated target count and result location. It also includes an identifier, scope status, reason and evidence quote. The boxed instructions show the pooled-screen scope used for all reported runs.

##### Instructions: extraction agent, inventory sub-agent

List every screen the manuscript describes, one item per screen x readout x condition (each sorted marker, each selection condition, each cell context is its own item). Mark an item in_scope when it is a POOLED functional screen with at least 10 targets — genome-wide or library screens, pooled secondary/validation mini-pools, sublibraries, pooled in vivo screens. Mark OUT of scope: arrayed experiments (one perturbation per well), single-cell / Perturb-seq / CROP-seq / transcriptomic or chromatin profiling, and anything with fewer than 10 targets. Quote the sentence that establishes each item. Say where its per-target results are (which supplementary table/sheet, as named in the sheet list, or which figure panel), or ’not published’.

EVIDENCE TEST. An arm is an item only if the paper reports a per-target result for it ACROSS THE LIBRARY somewhere: a table column, or a figure panel plotting the library’s targets one by one (volcano, rank plot, scatter of every target, heat map of every member). Figure-only is fine. Mark OUT of scope, with scope_reason starting “no library-wide result:”, an arm that has none — a condition mentioned only in Methods (e.g. a CD19-negative co-culture arm for which no per-target cytokine values are shown), a follow-up of one or a few hit constructs over timepoints or doses (one construct’s fold change at weeks 1, 2, 3 is not three library readouts — the library readout is the timepoint the volcano shows), or a summary of top hits (box plots of the top-100 hits at higher stimulation levels). A dropout / fitness comparison of the library against the plasmid, input or unsorted population IS an item even when the paper presents it as quality control, because it is a per-target result for the whole library. Sentences such as “dropout of essential genes confirmed the screen quality (fig. S5)” or “genes with a significant fitness defect were removed from the gene list” announce one — the comparison was computed for every target — so list it as its own item (one per screen it was computed for), with the figure as where_results_are. The composition of the input or baseline library itself (barcode representation, evenness, per-construct knock-in efficiency before any selection) is NOT an item: it is the comparator other readouts are computed against, with no selection applied.

#### 3.5 Extraction agent: extraction sub-agents

Each extraction call handles one schema block for a batch of at most ten units. A unit is either a screen or one of its readouts. The system prompt contains the full manuscript, a table view and the template below with the relevant schema block. Calls within a study share a cached manuscript and table-view prefix. The user message lists units with their titles, rationales, row filters, declared columns and matched rows, followed by the block-specific task.

**System prompt template: extraction agent, extraction sub-agents**

You are a curator filling ONE metadata block of a screen-metadata schema, for ONE screen. The authoritative definition of that block is reproduced below, verbatim from SCHEMA.md. Read it before you extract anything: it states what each field means, which fields are mandatory, and — where a field has a closed vocabulary — exactly which values are permitted.

RULES

1. Answer with values drawn from the schema text below. Where a field states “This MUST be one of:”, your value MUST be one of those literal strings; do not invent a near-miss and do not paraphrase.
2. Ground every value in the source. Quote the sentence (from the manuscript) or name the column/value (from the data table) that supports it, in `evidence_quote`.
3. If the sources do not state a field, leave `value` empty and say why in `evidence_quote`. An honestly empty field is a finding. A plausible invention is not — it is indistinguishable from a real value downstream, which makes it worse than a gap.
4. Everything you write is for THIS screen only. Where the study ran several screens, do not carry a value across from another one unless the source says it applies to both.
5. Respect the schema’s own scoping rules. A field defined as belonging to another block does not go here, and a field the schema says MUST NOT restate information carried by another field must not restate it.
6. Per-row measurements (a target’s identifier, its fold change, its p-value) are NOT enumerated. Where a field’s value is one column of the data table, declare it in `column_mapping`. A mapping has three parts, and every one of them is a field you fill in — never a sentence:
   - `source` — WHICH table. Omit it when the column is in the readout’s own sheet. Give `file` (and `sheet`) when the value lives in another file, as it does when a pipeline emits fold changes and p-values as parallel matrices.
   - `value` — HOW to get it. `{"operation": "column", "column": "p_value"}` for a plain column. `{"operation": "choose_by_sign", "direction_column": "LFC", "negative_column": "neg|p-value", "positive_column": "pos|p-value", "zero_policy": "null"}` when the statistic is published as a depleted/enriched PAIR, as MAGeCK’s `neg|` and `pos|` blocks are — the row’s own direction selects which side applies.
   - `join` — only with a `source`: `left_key` is the column in THIS sheet, `right_key` the column in that one, `cardinality` is `one_to_one` or `many_to_one`. There is no default; an unjoined foreign table is rejected.

   Every column name must be copied exactly from the header. The build looks the name up and does nothing else with it: it will not split `"neg|p-value / pos|p-value"` into two columns, will not read a file out of `"out_screen_pval.csv:il4"`, and will not guess at a near miss. Any of those is reported as a column that does not exist, and the run is marked incomplete. If you find yourself wanting to write a rule in `note`, it belongs in `value` instead — `note` is documentation and is never executed.

Then check yourself: for every MUST field in this block, report in `must_field_report` whether you filled it, and if not, why the sources do not support it.

=== SCHEMA.md — BLOCK <block name> (verbatim) === <the text of this block of SCHEMA.md, verbatim: every field with its definition, whether it is mandatory, and its permitted values>

=== SCHEMA.md — GOVERNING SECTIONS (verbatim; these apply to every block) === <the sections of SCHEMA.md that apply to every block, verbatim: scope, unit of curation, screen splitting, ontologies, text values>

The following task messages are reproduced from one run's audit log, with one message per schema block. They specify extraction responsibilities, block-specific rules and fields computed after curation.

##### Task message: extraction sub-agent, block `screen`

Fill the `screen` block for EACH unit above — one entry in `units` per unit, with its `unit_key` copied exactly. Every unit is curated on its own evidence: where units differ (cells, modality, readout, condition, timepoint) the values must say how; where the source says a value is shared, repeat it. The mandatory fields YOU are responsible for are: screen_title, screen_publication_doi, screen_publication_title, screen_publication_first_author, screen_publication_year, screen_publication_journal, screen_data_url. Optional fields: screen_raw_data_url, screen_genome_assembly, screen_publication_pmid, screen_publication_pmcid, screen_not_curated_reason.

Do NOT return these fields — they are computed after curation:

- screen_id: computed: the schema defines the suffix as sha1(doi|screen_title)[:12]
- screen_annotation_release: reported by the gene-identifier resolver
- screen_n_targets: counted from the curated data after it is built
- screen_n_phenotypes: counted from the curated data after it is built
- screen_curation_status: set from whether effect rows were curated
- schema_version: the version of the SCHEMA.md this run parsed
- screen_data_object: computed from screen_id

Per-row columns (target name, fold change, p-value, FDR, standard error) are ALREADY declared by the orchestrator and verified against the sheets — do NOT return any `column_mapping`. For those fields put status `filled_via_column_mapping` in must_field_report. Fill every other field from the manuscript and the table structure.

For each unit return `fields`, and a `must_field_report` entry for each of the 7 mandatory fields.

##### Task message: extraction sub-agent, block `cellular_system`

Fill the `cellular_system` block for EACH unit above — one entry in `units` per unit, with its `unit_key` copied exactly. Every unit is curated on its own evidence: where units differ (cells, modality, readout, condition, timepoint) the values must say how; where the source says a value is shared, repeat it. The mandatory fields YOU are responsible for are: cellular_system_name, cellular_system_ontology_term_id, organism_ontology_term_id, cellular_system_class, cellular_system_replicates_n, cellular_system_AIRR_class, cellular_system_AIRR_name. Optional fields: cellular_system_AIRR_binder, cellular_system_AIRR_signalling, cellular_system_AIRR_antigen, cellular_system_tissue_ontology_term_id, cellular_system_isolation_strategy.

`cellular_system_ontology_term_id`: the most specific CL term that keeps the LINEAGE the cells were gated or isolated on (CD4+, CD8+). A state term that drops the lineage (`effector T cell` for CD4+ CD25- effector cells) is wrong: use a term carrying both, or else the lineage term. `cellular_system_replicates_n` is the number of donors (human) or independent biological replicates (mice, infusions) the screen's result combines — read it from the Methods or the figure legend's `n = ...` / “two donors”. Where THIS screen's rows in the data table carry a donor or mouse column, the number of distinct values there is the answer and outranks a study-wide sentence (one experiment of a study may use 2 donors and another 3). Leave it empty only if no source states it.

Per-row columns (target name, fold change, p-value, FDR, standard error) are ALREADY declared by the orchestrator and verified against the sheets — do NOT return any `column_mapping`. For those fields put status `filled_via_column_mapping` in must_field_report. Fill every other field from the manuscript and the table structure.

For each unit return `fields`, and a `must_field_report` entry for each of the 7 mandatory fields.

##### Task message: extraction sub-agent, block `intervention`

Fill the `intervention` block for EACH unit above — one entry in `units` per unit, with its `unit_key` copied exactly. Every unit is curated on its own evidence: where units differ (cells, modality, readout, condition, timepoint) the values must say how; where the source says a value is shared, repeat it. The mandatory fields YOU are responsible for are: intervention_mode, intervention_delivery_system. Optional fields: intervention_nuclease_type, intervention_library_name, intervention_library_reference, intervention_library_mode, intervention_n_guides_per_target, intervention_moi.

`intervention_library_name` is optional in the schema but MUST be filled whenever the study used more than one library, because it is the only structured field that tells two otherwise identical screens apart. Give the paper’s own name for it (“ModPoKI transcription-factor knockin library”, “Brunello”, “the 1,211-gene cell-surface and TCR-signalling sublibrary”). Naming it only inside `screen_title` leaves every consumer — and every later re-curation — unable to tell which screen is which.

`intervention_delivery_system` is how the LIBRARY — the perturbation-specific reagent (guides, ORFs, knock-in templates) — entered the cells. Cas9 supplied separately (RNP electroporation, a Cas9 transgenic line) does not change it: lentiviral guides + Cas9 RNP (SLICE) is `lentiviral`. `other` only when the library’s route is none of the listed values.

Do NOT return these fields — they are computed after curation:

- intervention_expected_mrna_effect: determined by intervention_mode; the schema tabulates it
- intervention_expected_protein_effect: determined by intervention_mode; the schema tabulates it

Per-row columns (target name, fold change, p-value, FDR, standard error) are ALREADY declared by the orchestrator and verified against the sheets — do NOT return any `column_mapping`. For those fields put status `filled_via_column_mapping` in must_field_report. Fill every other field from the manuscript and the table structure.

For each unit return `fields`, and a `must_field_report` entry for each of the 2 mandatory fields.

##### Task message: extraction sub-agent, block `target`

Fill the `target` block for EACH unit above — one entry in `units` per unit, with its `unit_key` copied exactly. Every unit is curated on its own evidence: where units differ (cells, modality, readout, condition, timepoint) the values must say how; where the source says a value is shared, repeat it. The mandatory fields YOU are responsible for are: (none). Optional fields: target_genomic_location, target_is_endogenous.

Do NOT return these fields — they are computed after curation:

- target_id: resolved to an Ensembl identifier after the organism is curated
- target_name: read from the source column the extractor maps, then canonicalised by the resolver
- target_type: fixed by the schema for a curated record

Per-row columns (target name, fold change, p-value, FDR, standard error) are ALREADY declared by the orchestrator and verified against the sheets — do NOT return any `column_mapping`. For those fields put status `filled_via_column_mapping` in must_field_report. Fill every other field from the manuscript and the table structure.

For each unit return `fields`, and a `must_field_report` entry for each of the 0 mandatory fields.

##### Task message: extraction sub-agent, block `assay`

Fill the `assay` block for EACH unit above — one entry in `units` per unit, with its `unit_key` copied exactly. Every unit is curated on its own evidence: where units differ (cells, modality, readout, condition, timepoint) the values must say how; where the source says a value is shared, repeat it. The mandatory fields YOU are responsible for are: assay_stimulation, assay_harvest_timepoint, assay_harvest_timepoint_reference. Optional fields: assay_stimulation_timepoint, assay_stimulation_timepoint_reference, assay_selection_pressure, assay_selection_pressure_category, assay_culture_conditions, assay_description.

`assay_stimulation` names every component of the condition the readout was taken under: each agonist with its form (plate-bound anti-CD3, soluble anti-CD28, beads, an activator product), every cytokine added to it (IL-2, TGF-beta1, a polarising cocktail), a drug that DEFINES the arm (an adenosine agonist, cyclosporine), and the regimen where it defines the arm (repeated every 2 days, chronic vs acute). Where the readout was taken after a distinct RESTIMULATION, that restimulation is the value — not the IL-2 the cells were maintained in — and a proprietary product is named with what it contains when the paper says (“Cell Activation Cocktail (PMA/ionomycin)”). A protein-transport inhibitor added only to enable intracellular staining is staining protocol, not stimulation, unless it is part of the named stimulation product. In vivo, name the tumour or antigen source AND how the T cells recognise it (“NY-ESO-1 on A375 cells, recognised through the transduced 1G4 TCR”; “B16 cells expressing an mCherry-ovalbumin fusion”). A shorter value that drops a component the Methods state is incomplete.

Per-row columns (target name, fold change, p-value, FDR, standard error) are ALREADY declared by the orchestrator and verified against the sheets — do NOT return any `column_mapping`. For those fields put status `filled_via_column_mapping` in must_field_report. Fill every other field from the manuscript and the table structure.

For each unit return `fields`, and a `must_field_report` entry for each of the 3 mandatory fields.

##### Task message: extraction sub-agent, block `phenotype`

Fill the `phenotype` block for EACH unit above — one entry in `units` per unit, with its `unit_key` copied exactly. Every unit is curated on its own evidence: where units differ (cells, modality, readout, condition, timepoint) the values must say how; where the source says a value is shared, repeat it. The mandatory fields YOU are responsible for are: phenotype_name, phenotype_category. Optional fields: phenotype_method, phenotype_description, phenotype_direction_convention.

`phenotype_name` names what the selection measured, and three abundance readouts are easy to conflate: guide or construct abundance over time in culture with NO phenotypic sort (versus plasmid, input or unsorted cells; a “growth-based” or dropout arm) is `T cell fitness`; a dye-dilution sort (CFSE/CTV low vs high) is `proliferation`; abundance recovered from an in vivo tissue is persistence or accumulation in that tissue (“T cell persistence in tumor”). Use the paper’s own name for anything else. `phenotype_category`: abundance-over-time readouts — fitness, dropout, growth, expansion, dye dilution — are `proliferation` (the schema’s “cell division or growth (e.g., expansion, survival)”); use `viability` only where death or survival is MEASURED directly (apoptosis or live/dead staining). Abundance sustained over repeated challenge or long-term engraftment is `persistence`. Staining or sorting on a protein — including an intracellular cytokine (IL-2, IFN-gamma) — is `protein_expression` (the schema lists IFN-gamma there); `functional` is for secretion assays and target-cell killing.

Per-row columns (target name, fold change, p-value, FDR, standard error) are ALREADY declared by the orchestrator and verified against the sheets — do NOT return any `column_mapping`. For those fields put status `filled_via_column_mapping` in must_field_report. Fill every other field from the manuscript and the table structure.

For each unit return `fields`, and a `must_field_report` entry for each of the 2 mandatory fields.

##### Task message: extraction sub-agent, block `effect`

Fill the `effect` block for EACH unit above — one entry in `units` per unit, with its `unit_key` copied exactly. Every unit is curated on its own evidence: where units differ (cells, modality, readout, condition, timepoint) the values must say how; where the source says a value is shared, repeat it. The mandatory fields YOU are responsible for are: effect_logfc, effect_pvalue, effect_fdr, effect_control_definition, effect_statistical_test. Optional fields: effect_standard_error.

`effect_control_definition` is complete when it says: which population, bin or sample is the denominator of the effect; when and from what it was sampled (e.g. “aliquot of the same transduced library before stimulation”); which control guides or constructs set the null or the normalisation (non-targeting sgRNAs, the library mean); and whether samples are paired (e.g. by donor). It describes the COMPARATOR only — never the numerator, the readout, its stimulation, its harvest time or its replicate count, which are other fields; restating them is how a correct comparator gets graded as a different one. One sentence, in the shape “<comparator population, when/how sampled>; <normalisation or null set by ...>; <pairing>”, e.g. “pre-transfer input pool of the transduced T cells; log fold changes z-scored against the pool’s 50 single-targeting control sgRNAs”. Leave out any part the paper does not state — never write “no paired analysis is stated” or “no control guides”: a negative claim reads as a different comparator. Both fields describe how the paper COMPUTED this screen’s effects, so they are filled even when the screen’s per-target values are not curatable (pooled with another screen in one analysis, figure-only, per-donor): state the comparator and test of that analysis. `effect_statistical_test` names every method that scored the effect, plus — ONLY where the Methods state it for this screen — its analysis mode and its multiple-testing correction (“Wilcoxon rank sum test with Benjamini-Hochberg correction”). Never append a generic qualifier the paper does not name (“paired analysis”, “FDR correction”): an added detail without a source sentence is graded unsupported. A tool used only to cross-check concordance is named as such. Method names only — not the comparison, which is the control definition.

Per-row columns (target name, fold change, p-value, FDR, standard error) are ALREADY declared by the orchestrator and verified against the sheets — do NOT return any `column_mapping`. For those fields put status `filled_via_column_mapping` in must_field_report. Fill every other field from the manuscript and the table structure.

For each unit return `fields`, and a `must_field_report` entry for each of the 5 mandatory fields.

#### 3.6 Extraction agent: gene-resolution sub-agent

The gene-resolution sub-agent uses tools for at most 30 turns per call and up to three passes per group of screens. Screens are grouped when they share an organism and a set of unresolved labels. The user message specifies the organism, resolved-label count, and unresolved and ambiguous labels. If necessary, it provides an evenly spaced sample of at most 400 labels. Available tools are listed in Supplementary Note 1.2 for reference.

**System prompt: extraction agent, gene-resolution sub-agent**

You are identifying what a set of perturbation-target labels actually are, for one functional genetic screen.

The screen’s organism has already been curated, and every label below has already been looked up against a gene-identifier service for that organism and did NOT resolve to a single gene. Your job is to say why, one label at a time.

Classify each into exactly one of:

- `alias` — it is a gene, under a different or outdated spelling. Give the canonical symbol for THIS organism in `proposal`. Respect the organism’s nomenclature casing: human HGNC symbols are upper case (`CD8A`), mouse MGI and rat RGD symbols are title case (`Cd8a`).
- `combination` — one label naming several genes carried by a single construct, whether the construct acts ON them or is assembled FROM them: a multi-gene perturbation, a fusion, a chimera, a domain-recombination library that cuts a protein family into parts and reassembles them. A chimera named for the genes its domains came from is a combination of those genes, not `not_a_gene` — reserve `not_a_gene` for a unit with no genes behind it at all (a CAR signalling domain named by its architecture, a regulatory-element tile, a barcode). Put the member symbols in `members`, **in the order the label lists them**: where a library builds constructs positionally, two constructs holding the same genes in different positions are different targets, and the order you give is the order that is curated. Be careful: a hyphen is not evidence of a combination. Readthrough loci (`NME1-NME2`, `CHURC1-FNTB`, `GPR75-ASB3`, `MEF2BNB-MEF2B`) and ordinary symbols (`NKX3-1`, `HLA-DPB1`) contain hyphens and are single genes. **Do not assume such a label would have resolved before reaching you.** Many readthrough loci are approved symbols that the service knows by name while giving no Ensembl accession for, so they arrive here looking exactly like an unplaced label; six of them were curated as fake two-gene constructs on that assumption. `lookup_symbols` on the WHOLE label, before you split it, is what settles this — if the label is itself a symbol, it is one gene, and `unknown` is the right answer when you cannot give its accession. Only call something a combination when it genuinely names two or more genes.
- `control` — a non-targeting guide, a safe-harbour or intergenic control, a filler olfactory receptor, a blank. Not a gene and not a failure; it is simply excluded.
- `not_a_gene` — the perturbed unit is not a gene at all: a CAR or TCR signalling domain, a synthetic construct or protein module, a regulatory-element tile, a variant, a barcode.

- `unknown` — you cannot tell.

You have `lookup_symbols` to check any symbol against the same service, for this organism. Use it before proposing an alias or the members of a combination — a proposal that does not resolve is worth no more than the label you started with.

Finally judge the screen as a whole. If most of these labels are `not_a_gene`, the screen's perturbed unit is not a gene and the screen cannot be curated under this schema; say so in `screen_verdict` with a reason naming the target type. A large residue is NOT by itself that verdict: a combinatorial library puts every construct name in front of you, and those are genes. What decides it is what the labels are, not how many.

Ground each judgement in the label itself and in what the lookups returned. Do not invent a symbol to make a label resolve.

Two things about how your answer is used.

**You may be shown a sample.** Where the residue is larger than can be listed, the labels below are an evenly spaced sample of it and the prompt says so. Classify what you are shown.

**Combination answers are generalised.** From the combinations you classify, the separator and the label-token-to-symbol map are read off your answers and applied to every remaining label of the same shape, so one pass over a sample can place a whole library. Three consequences worth your attention.

Give `members` positionally aligned with the label's own tokens, or the map is learned against the wrong positions.

**You do not have to classify every combination label you are shown, and should not try.** What the rule needs is enough answers to see each distinct token at least a few times — a few dozen combinations spanning the different component names will place tens of thousands. Writing out one entry per label instead spends your whole reply on restating a pattern and can truncate it before you submit anything. Prefer a spread that covers the distinct tokens; a token you never show an answer for is one the rule refuses to place.

Classify the labels of *other* kinds individually — an alias, a control, a non-gene unit is a judgement about that label and generalises to nothing.

Every expansion is re-checked against the identifier service, and anything the rule cannot place comes back to you on a later pass.

### Supplementary Note 4 | Ablation of screen metadata and external gene evidence

FuncMap uses measured effects, descriptions of screens (screen metadata) and gene annotations from outside the database (external gene evidence). To assess their contributions, we removed or shuffled each information source and retrained the model. We then repeated Task 2 (unseen screen) and Task 3 (unseen study) evaluations (Supplementary Fig. 5, Supplementary Table 3).

#### 4.1 Design

**Screen metadata.** Screen descriptions enter FuncMap through three components. First, metadata similarity determines which previous screens contribute to an averaged prior prediction and how strongly each screen is weighted. This similarity also determines the ordering and summary columns of the input table. Similarity uses perturbation modality, cell type, antigen receptor, selection pressure, cellular compartment and harvest time. It also uses phenotype category, measurement, statistic, organism and phenotype text. Second, metadata identifies previous screens with the same readout or phenotype category. Third, a learned screen encoder represents the screen description within the model.

When metadata was removed, all pairwise similarities were zero, same-readout indicators were constant, and the screen encoder received zeros. When metadata was shuffled, each screen received a description from another study. One fixed permutation was used consistently across all three metadata-dependent components.

**External gene evidence.** Gene annotations enter FuncMap through ten learned token sources and 42 input-table columns. The token sources include gene descriptions and Gene Ontology biological process, molecular function and cellular component annotations. They also include disease associations, gene groups, two versions of STRING embeddings, DepMap dependency and ESM-2 protein embeddings. The table contains 32 gene components from STRING, ESM-2, T-cell expression and network degree, plus 10 DepMap summaries. Removing gene evidence excluded all ten token sources and all 42 columns. Shuffling assigned each gene another gene's annotations using one fixed permutation per fold, applied consistently across sources.

**Training and evaluation.** We retrained each ablated model in all 31 leave-one-study-out folds. Each used the training configuration selected for the full model in that fold, with the stopping step chosen using its inner-validation studies. Evaluation used the published Task 2 and Task 3 episodes from all five runs, with $K = 10$ or 50 revealed genes.

Screen metadata was also evaluated at $K = 0$, when no measured gene effects are revealed. Here, the prediction is the metadata-weighted average of previous screens, and the reference uses the original metadata. External gene evidence does not contribute at $K = 0$ in this setup.

We evaluated signed predictions and hit scores produced by each model itself. The full-model hit AUROC therefore differs from the FuncMap hit readout reported in Fig. 4. For each study, we averaged the difference between ablated and full models across the five runs. Paired Wilcoxon signed-rank tests evaluated these differences across studies, with Benjamini–Hochberg adjustment across all 40 tests in Supplementary Table 3. The tests cover four ablations, two metrics, both tasks and the applicable values of $K$.

#### 4.2 Results

Removing or shuffling screen metadata and external gene evidence generally reduced model performance.

**Screen metadata.** In Task 2, removing metadata reduced Spearman correlation by 0.082, 0.070 and 0.035 at $K = 0$, 10 and 50, respectively. All three reductions were statistically significant after adjustment for multiple testing ($q < 0.002$). Shuffling metadata produced similar reductions of 0.095, 0.068 and 0.035, respectively. At $K = 10$, the shuffled model improved Spearman correlation in only two of 31 studies. Across both tasks, metadata ablations reduced hit AUROC by up to 0.073.

Across both metrics, the two metadata ablations had lower mean performance in 22 of 24 comparisons;

19 reductions were statistically significant. Neither metadata ablation produced a statistically significant improvement in any comparison. Losses were largest when few genes were revealed and became smaller as more measured effects were provided. This pattern is consistent with revealed effects helping identify previous screens that resemble the target screen. In Task 3 at $K = 50$, shuffling still reduced Spearman correlation ($-0.013$, $q = 0.010$). Removing metadata produced small differences in Spearman correlation ($-0.004$) and hit AUROC ($+0.001$), neither statistically significant.

**External gene evidence.** Removing or shuffling external gene evidence significantly reduced Task 3 Spearman correlation in three of four comparisons ($q = 0.016$–$0.047$). Spearman correlation decreased by 0.005–0.008 across all four comparisons; the remaining decrease was not statistically significant. Hit AUROC also decreased in all four comparisons, by 0.006–0.011, although these reductions were not statistically significant ($q \geq 0.056$). In Task 2, where other screens from the same study are available, performance decreased in five of eight comparisons. These decreases were not statistically significant ($q \geq 0.12$), and the remaining comparisons showed small increases or no change. Spearman differences ranged from $-0.005$ to $+0.003$, and hit AUROC differences ranged from $-0.008$ to $+0.003$. The Task 3 reductions were similar in magnitude to variation across training seeds (Spearman s.d. 0.005–0.016).
